# Can we detect a trade-off between social network quantity and quality across species?

**DOI:** 10.64898/2026.12.22.775897

**Authors:** Charlie Gould, Matthew J Silk, Erin R. Siracusa, Nitara Wijayatilake

## Abstract

When time and energy are constrained, maintaining more social relationships is often assumed to require reduced investment in each, creating a trade-off between relationship quantity and quality. The Adaptive Relationships Framework (ARF) distinguishes between high-cost behaviours, such as grooming, which should favour quality, and low-cost behaviours, such as spatial proximity, which should favour quantity. However, little is known about the extent to which quantity and quality trade off, and whether the strength of this depends on behaviour type. Using 661 social networks across 63 species from the Animal Social Network Repository (ASNR), we conducted a cross-species test of whether the number of social connections (i.e.,degree; quantity) is associated with three measures of quality. We predicted that, under a strict trade-off, individuals with more partners would invest less in each, such that strength (summed edge weights) would remain constant as degree increased, reflecting a fixed social budget. We predicted the coefficient of variation in edge weights (CV) and the proportion of investment directed toward an individual’s top three partners (TPP3) would decrease as degree increased. In all cases, we predicted that the trade-off would be strongest in high-cost behaviours. Among individuals, we found no simple quality-quantity trade-off, indicating a more complex pattern between partner number and investment. Strength increased with degree, although less than proportionally, suggesting a weak trade-off. Consistent with this, TPP3 decreased with increasing degree, although CV showed the opposite pattern, contrary to our expectations. The effect of degree on CV and TPP3 was stronger for high- than low-cost behaviours, offering clear evidence that, across taxa, the strength of the trade-off between quantity and quality can be shaped by the relative behavioural cost. However, we highlight that cross-sectional data cannot distinguish active reallocation of investment from among-individual differences in behaviour and constraints.

**Highlights:**

- We tested for a social quantity–quality trade-off across 661 networks and 63 species
- Strength increased less than proportionally with partner number,suggesting a weak trade-off
- More partners meant less investment in top partners, but investment was more uneven
- When exhibited, the quantity-quality trade-off was strongest for high-cost behaviours
- Clear trade-offs were hard to detect, pointing to the need for within-individual data.

---

Across the animal kingdom, individuals do not interact with others at random but instead form structured social relationships that shape survival and reproduction (De Moor & Brent, 2025; Hinde, 1976). For example, stronger or more numerous social ties increase longevity in female baboons and killer whales (Ellis et al., 2017; Silk et al., 2010), enhance reproductive success in bighorn sheep and chimpanzees (Feldblum et al., 2021; Vander Wal et al., 2015), and predict social status in male long-tailed manakins (McDonald, 2007). Social relationships therefore represent adaptive strategies that help animals acquire resources, avoid predators, attract mates, and navigate social challenges (Clutton-Brock, 2021; De Moor & Brent, 2025; Silk, 2007).

Yet, the diversity of relationships that animals form, from strong, lifelong bonds to fleeting, transient associations, raises a fundamental question: what determines the type of social strategy an individual should adopt? Evolution has shaped two primary strategies for navigating social networks: relationship quantity and relationship quality (De Moor & Brent, 2025). These differ in how an individual distributes its social investment among potential partners, and the level of investment it makes in each (De Moor & Brent, 2025; Schülke et al., 2022). The Adaptive Relationships Framework (ARF; De Moor & Brent, 2025) proposes that different socioecological pressures favour distinct social strategies. Global pressures, such as predation risk or climate variability, act on entire groups simultaneously and favour social tolerance and high-quantity strategies (Kappeler, 2019; Taborsky et al., 2016). In contrast, local pressures such as competition over monopolisable resources, coalitionary conflict and pathogen transmission risk favour investment in a smaller number of reliable partners who can provide active support when needed (De Moor & Brent, 2025).

Relationship quantity refers to the number of social partners an individual maintains, and how well they are integrated into the broader network (De Moor & Brent, 2025). Granovetter (1973) argued that numerous loose connections can serve as bridges to the wider social structure, providing access to information and resources beyond one’s immediate social circle. Thus, having more social partners may increase exposure to diverse information on habitat selection, resource acquisition and create mating opportunities (Silk, 2007). Such broad social integration may arise through social tolerance, the ability to remain in close proximity to others without experiencing aggression, and can provide additional benefits including predator dilution (Hamilton, 1971; Josephs et al., 2016), reduced competition over spatially distributed resources (Rubenstein, 1993), and, in some species, greater opportunities for cooperative foraging and offspring care (Courchamp & Macdonald, 2001). However, maintaining many social partners also carries costs, including increased exposure to infectious disease, greater conspicuousness to predators, and potential for increased competition for food and other resources (De Moor & Brent, 2025; Kappeler, 2019; Makuya & Schradin, 2024; Van der Waal et al., 2016).

Relationship quality, by contrast, reflects the strength, stability, and differentiation of bonds with specific partners. A high-quality social network is characterised by a small number of strong, differentiated bonds, where reliable partnerships are built through repeated, selective investment over time (De Moor & Brent, 2025). The benefits of relationship quality arise through social support, characterised by active assistance - such as alliance or coalition formation, resource sharing, and caregiving behaviours from specific partners (De Moor & Brent, 2025). In contest competition, alliances enable individuals to secure territories or mates and achieve and maintain higher dominance ranks (Loretto et al., 2012; Vullioud et al., 2019). For example, male bottlenose dolphins (*Tursiops aduncus*) form few stable, longer-term alliances to herd females from rivals, ultimately enhancing their reproductive success (Connor & Krützen, 2015; Gerber et al., 2022).

Strong social bonds can reduce the costs of conflict and environmental stress, facilitate food sharing, and promote care towards vulnerable group members (Pavez-Fox et al., 2022; Young et al., 2014; Dale et al., 2017), despite the personal costs of maintaining them such as sustained attention, reciprocal investment and increased injury risk or pathogen exposure (Fairbanks et al., 2015; Schülke et al. 2022).

Maintaining social relationships demands time, energy, and cognitive investment, all of which are constrained by competing demands such as foraging, vigilance, and reproduction (Dunbar, 1991; Lehmann et al., 2007). In primates, for instance, grooming can consume up to 20% of the daily time budget in the most social species (Dunbar, 1991), imposing limits on the number of partners an individual can maintain. These constraints create an allocation dilemma, whereby individuals must decide how to distribute their limited social investment. They can spread effort broadly across many partners, maintaining numerous weak ties (quantity-focused), or concentrate investment selectively in a few preferred partners (quality-focused). Studies across animal species have produced mixed evidence for a quantity–quality trade-off: some single-species studies report negative associations between the number and strength of relationships (Ellis et al,. 2019; Siracusa et al., 2025), whereas others find weak or no association, suggesting that quantity and quality may instead vary independently (McFarland et al., 2017; Schülke et al., 2022).

Because time, attention and energy are finite, investing more in each relationship should reduce the number of relationships an individual can maintain, but the strength of this trade-off is likely to depend on the costs of the behaviours involved. High-cost interactions, such as allogrooming, food sharing, or agonistic support, require sustained attention, physical contact, and often involve risk, so each additional partner consumes a substantial share of the budget and should reduce investment in others (Christensen et al., 2024; Collier et al., 2022; Freeberg et al., 2012). In contrast, low-cost behaviours, such as spatial proximity or shared foraging, can occur passively or incidentally, allowing individuals to maintain many social partners with minimal additional investment per partner (Mendonça et al., 2023; Rocha et al., 2021). However, empirical tests of quantity-quality trade-offs across different types of social behaviour and across species remain rare. Most studies focus on single behaviours within single populations, limiting our ability to assess the generality of proposed constraints (Albery, Bansal & Silk, 2024; Schülke et al., 2022) found that the relationship between social quantity and quality varied between grooming and proximity networks across five primate species, suggesting that this relationship may depend on behavioural context. Whether this distinction remains consistent across a wider set of taxa remains an open question.

The Animal Social Network Repository (ASNR) provides a unique opportunity to conduct the first large-scale comparative test of our ability to detect an among-individual quality-quantity trade-off across the animal kingdom (Sah et al., 2019). We investigated whether having more social partners comes at the cost of relationship quality, and whether this trade-off depended on the functional cost of the interaction. We tested for a quantity-quality trade-off using three individual-level network measures that have revealed such trade-offs in other species. Our analyses were conducted at the among-individual level, although we recognise the possibility that such trade-offs may be obscured if individuals vary in their overall social investment or in the constraints they face (Laskowski *et al.,* 2021). Our first prediction was that there would be a detectable trade-off between relationship quantity and quality. Specifically, we predicted that (1a) total social investment (strength, summed edge weights) would remain constant as degree (number of partners) increased, such that individuals with more partners would invest less in each partner on average. We also predicted that (1b) individuals with more social partners would exhibit lower relationship quality measured by lower coefficient of variation in edge weight strength and (1c) lower investment in their top partners. Our second prediction was that the quantity-quality trade-off would be stronger for high-cost (e.g., grooming) than low-cost (e.g., spatial proximity) social behaviours.

## Methods

### Dataset

We used social networks from the ASNR, an open-source mixed-species data repository of animal social behaviour networks spanning several taxonomic groups (Collier et al., 2022; Sah et al., 2019). We excluded networks smaller than 6 nodes (n=27), unweighted networks (n=99), networks lacking variation in edge weights (n=82) or degree (the number of unique social relationships) (n=104). We excluded networks labelled as social projection bipartite as this behaviour is unlikely to involve direct social interaction, as well as those that aggregated different interaction types as these include behaviours of different costs (n=354). Full details for all exclusion criteria are provided in the Supplementary Information (S1). The final dataset consisted of 661 networks from 63 species spanning 6 taxonomic classes, representing a total of 33,675 individuals across both captive and free-ranging populations (Supplementary Information S2-S3).

### Behavioural cost categorisation

10 different social interaction types were classified into two behavioural cost categories (high-cost and low-cost). We categorised high-cost behaviours as active social investment into intimate or resource-expensive behaviours such as grooming, that require sustained attention, active reciprocity, significant time allocation, and often carry elevated levels of risk through aggression, injury or pathogen transmission (Collier et al., 2022; Freeberg et al., 2012; Rocha et al., 2021). In contrast, low-cost behaviours such as non-physical shared space reflect passive or opportunistic associations requiring minimal active social effort, carrying lower pathogen transmission risk, and often arising from shared interest in a resource or location rather than selective partner choice (Collier et al., 2022; Freeberg et al., 2012; Rocha et al., 2021). This distinction aligns with the ARF, in which high-cost behaviours correspond to social support, and low-cost behaviours to social tolerance (De Moor & Brent, 2025). Full descriptions, justification and species-specific classifications are provided in the Supplementary Information (S4-S5).

### Network measures

We used ‘igraph’ in R (Csárdi et al., 2026) for network measure calculations. For each network, we calculated network size (the number of nodes) and the number of edges. For each individual, we calculated degree, association strength, the coefficient of variation (CV) of edge weights, and the proportion of social investment directed to their top 3 partners (TPP3).

### Degree

For each individual *i* in each network, we calculated degree (*k*ᵢ), the number of unique social partners individual *i* has. To separate individual-level (within-network) effects from network-level (between-network) effects, we calculated within-network mean centred degree which represents an individual’s deviation from what is typical in their social environment, capturing whether they are more or less gregarious than other individuals in the same network, regardless of other properties of the network (e.g., network size, network density) (van de Pol & Wright, 2009). This makes degree biologically comparable: positive centred degree indicates above-average connectivity, despite different raw values. We then scaled *Degree_centred_* within each network to allow the comparison of effect sizes across networks with different variance structures. This standardisation ensures that each network contributes equally to the estimation of within-network effects, regardless of differences in degree heterogeneity that may arise from network size, species-specific social dynamics, or data collection method. We also calculated the average degree of each network *Degree_network mean_* where all individuals in the same network receive the same value, capturing only between-network variation (van de Pol & Wright, 2009).

### Association strength

For each individual *i*, we calculated association strength (*s*ᵢ), the sum of edge weights across individual *i*’s connections, reflecting both the number and intensity of its social interactions. We within-network mean centred association strength so *Strength_centred_* represents an individual’s relationship strength relative to the network mean, allowing us to assess whether individuals with more or fewer partners than average also have stronger or weaker relationships than average within their network (van de Pol & Wright, 2009). We also scaled *Strength_centred_* within each network.

### Coefficient of Variation (CV)

For each individual in a network, we calculated the coefficient of variation (CV) of an individual’s non-zero dyadic edge weights as a measure of social differentiation (Whitehead, 2008):

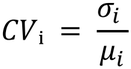

Where σ*_i_* is the standard deviation and μ*_i_* is the mean of the edge weights for individual *i*. Higher CV values indicate stronger social differentiation (more uneven investment across social relationships) whereas lower CV values indicate lower social differentiation (Leu et al., 2016) (Fig. 1).

**Figure 1.**
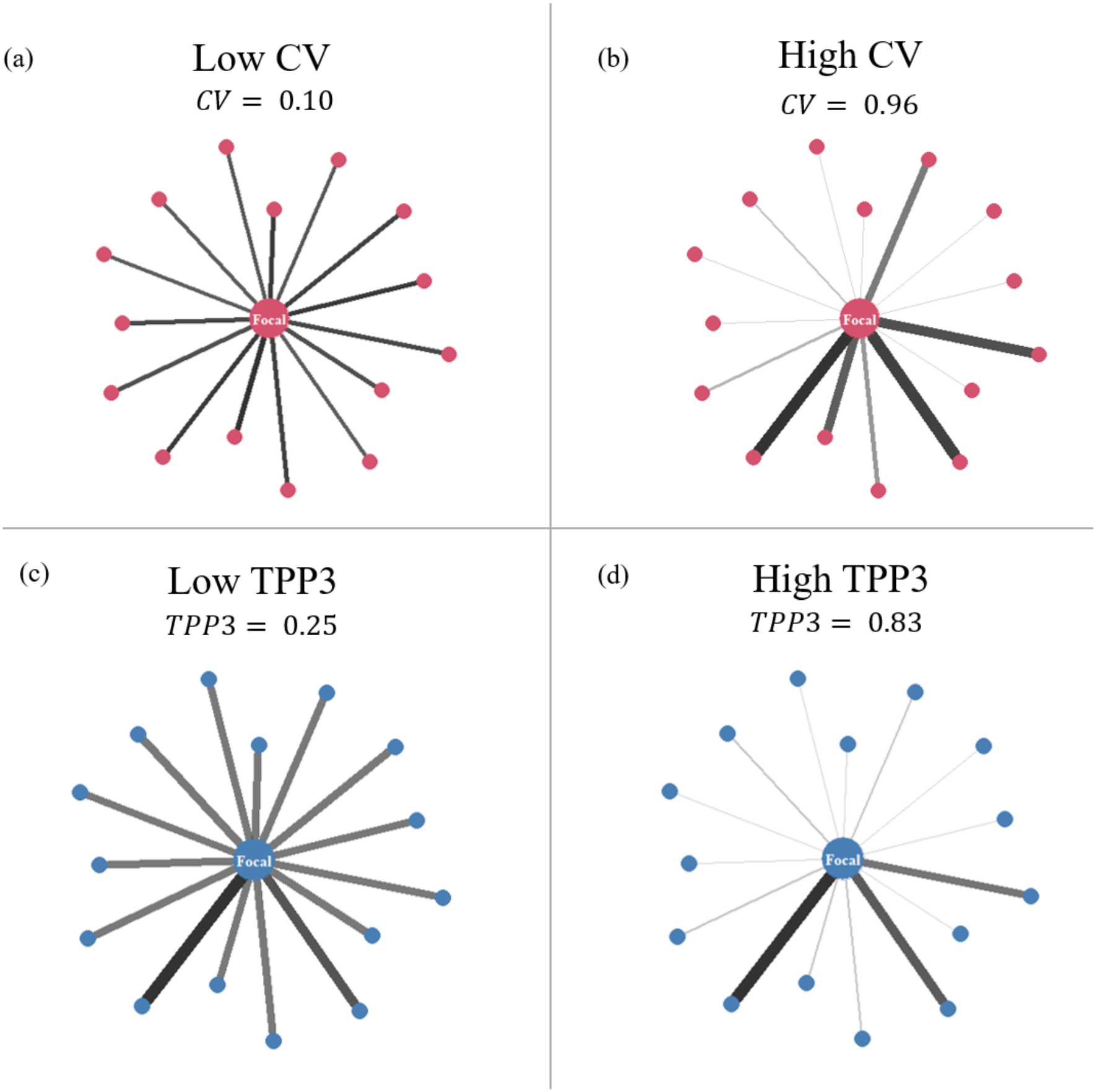
Conceptual illustration of the coefficient of variation (CV; pink) and top 3 partner proportion (TPP3; blue). Networks show individuals with identical numbers of partners (degree = 15) but differing distributions of interaction strength (edge weight). Edge width reflects the strength of interaction with each partner, with thicker edges reflecting stronger interactions. (a) Low CV: investment is distributed approximately uniformly across all partners, producing low heterogeneity in edge weights (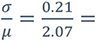 = 0.10). (b) High CV: a small number of partners receive disproportionately high investment while most receive very little, producing high heterogeneity (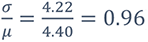). (c) Low TPP3: investment is spread broadly such that the three strongest partnerships account for a small proportion of total social effort (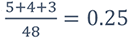). (d) High TPP3: the three strongest partnerships dominate total investment, with all remaining partners receiving minimal effort (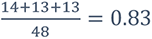). The central node in each panel represents the focal individual.

### TPP3 (proportion of social investment directed towards top three partners)

For each individual in a network, we also calculated the proportion of their total social investment (measured by summed edge weights) that was directed toward their three strongest social partners, or all edges where individuals had one or two partners. For individual *i*, TPP3 was calculated as:

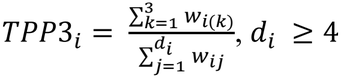

Where *w_i_*_(*k*)_ is the interaction weight of the *k*-th strongest partner of individual *i*, *w_ij_* is the interaction weight between individual *i* and partner *j*, and *d_i_* is the total number of social partners (degree) for individual *i*. TPP3 ranges from 0 to 1, with higher values indicating greater concentration of social effort toward top three preferred partners (Fig. 1). TPP3 was selected because it captures an individual’s strongest, biologically meaningful relationships while reducing sensitivity to sampling error compared with using only the strongest partner (Zhou et al., 2005; Silk et al., 2010; Ellis *et al*., 2019).

### Selecting social quality measures

We used association strength as an absolute measure of relationship strength. We tested several candidate social quality metrics (CV, Gini coefficient, Shannon Entropy, Top 1 Partner Proportion, Top 2 Partner Proportion, and Top 3 Partner Proportion), which revealed substantial redundancy, while principal components analysis identified two largely independent axes of variation.

Consequently, we retained the coefficient of variation (CV) and the proportion of interactions with the top three partners (TPP3) as complementary measures of social quality and excluded the remaining measures as redundant (Supplementary Information S6).

### Statistical analysis

We fitted five mixed-effects models to test the relationship between social relationship quantity and quality:

Model 1 used a Gaussian LMM to test whether individuals with more social partners than average for their network had higher or lower total social investment (strength) than average for their network (Prediction 1a). The slope quantified the within-network association between relationship quantity and quality: a slope of 1 indicated a proportional increase in total relationship strength with degree, consistent with no trade-off in total investment, whereas a slope of 0 indicated no increase in total relationship strength as degree increased, consistent with a fixed-investment trade-off.

Slopes between 0 and 1 indicated a less-than-proportional increase in total relationship strength, meaning that average investment per partner declined as degree increased (Fig 2).

**Figure 2.**
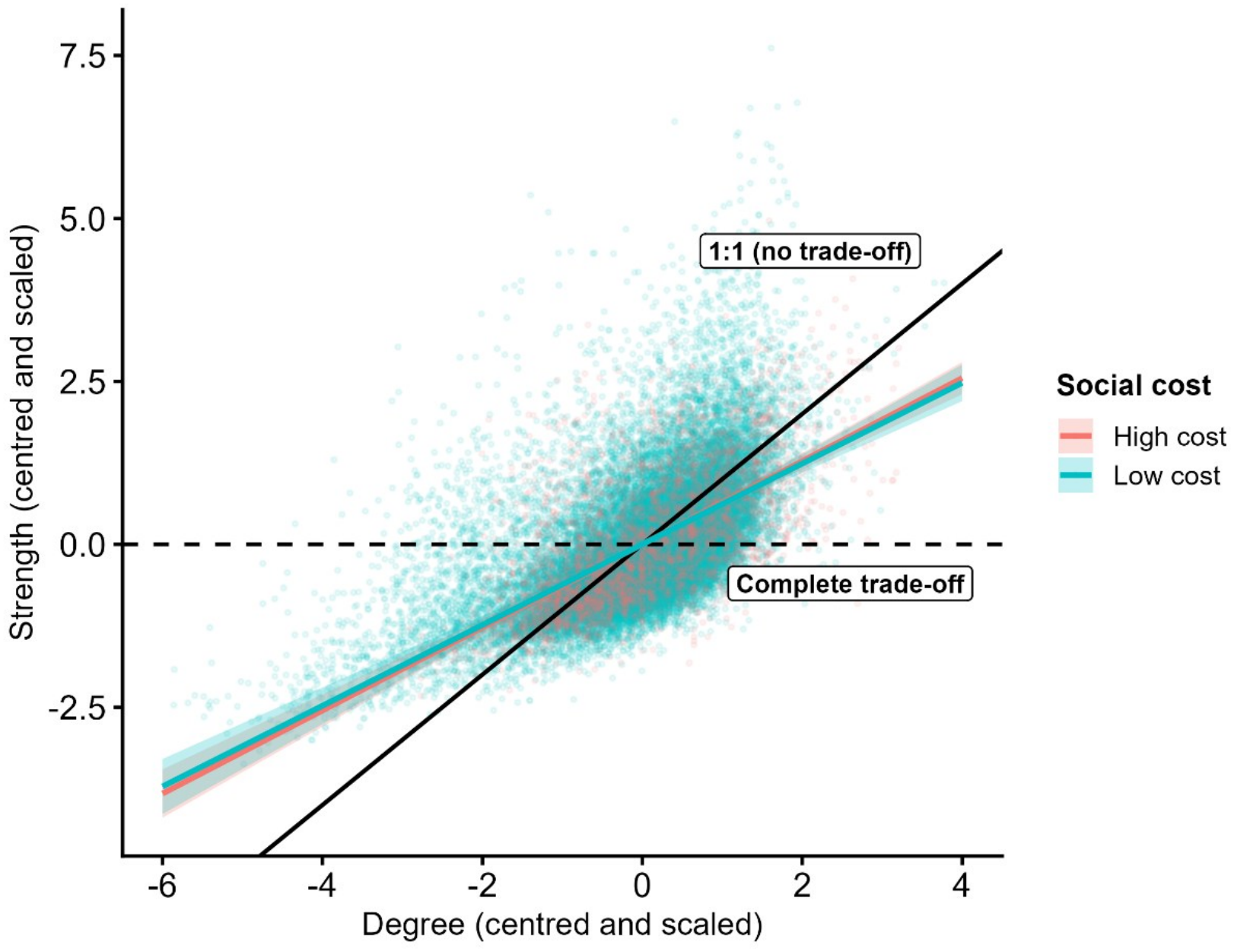
Relationship between degree (within-network centred) and association strength (within-network centred) for individuals in networks with high- and low-cost social relationships. Coloured lines show model-predicted relationships for each social cost category with shaded regions indicating 95% CIs. The black diagonal line represents a 1:1 relationship between strength and degree, as expected if there is no quantity-quality trade off. The horizontal dotted line shows no change in strength with degree, as expected under a strict-trade off in which total social investment is fixed.

Model 2 used a binomial GLMM to test whether the presence of social differentiation was associated with individual degree, that is, whether individuals exhibiting social differentiation (CV > 0) had fewer social partners than individuals with no variation in relationship strength (CV = 0) (Prediction 1b).

Model 3 used a Gaussian LMM to examine whether the magnitude of social differentiation (CV > 0) was associated with individual degree, testing whether individuals with fewer social partners exhibited greater variation in relationship strength (Prediction 1b).

Models 4 and 5 used beta GLMMs to test whether individuals with fewer social partners allocated a greater proportion of their interactions towards their top three partners (TPP3), testing whether individuals with lower degree concentrated their interaction effort among fewer relationships (Prediction 1c). Because TPP3 is at least partially mathematically constrained by degree, leading us to expect a non-linear relationship between them we categorised within-network centred and scaled degree into five categories (very high, high, medium, low, very low) instead of considering it as a continuous variable. For Model 4 (main text results) we categorised within-network centred and scaled degree using quintiles, while in Model 5 (Supplementary Information S13) we used an alternative standard-deviation categorisation as a robustness check.

Across all models, the primary fixed effect was within-network mean centred and scaled degree. We also included network mean degree to test whether individuals embedded in networks with higher average degree would exhibit lower relationship quality, because greater overall network connectedness limits the opportunity to concentrate investment in a small number of partners.

Additional fixed effects in all models included behavioural cost category (high/low), population type (captive/non-captive), and data collection technique (e.g. focal sampling, video, and capture-mark-recapture; Supplementary Information S7) to account for effects of sampling differences. The statistical interaction between degree (within-network mean centred and scaled) and behavioural cost was included to test whether the quality-quantity trade-off differs between high- and low-cost behaviours (Prediction 2). An interaction between degree (within-network mean centred and scaled) and population type was also included to examine whether the trade-off differs between captive and non-captive populations. Network ID was included as a random effect to account for non-independence of individuals within the same network, and a random slope of degree (within-network mean centred and scaled) within species was also included, which allows its effect to vary across species. For Model 1, because both relationship strength (the response) and degree (the predictor) were centred and scaled within each network, predictors that were constant within networks (population type, data collection technique and network mean degree) were not included.

Multicollinearity was assessed using adjusted variance inflation factors (VIF) using the ‘performance’ package (Lüdecke et al., 2021) (Supplementary Information S10-S13). Because a large proportion of low-cost networks were from a single species, *Camponotus fellah* (244/372 networks), we repeated our analyses excluding this species. The main effects of degree on total interaction strength, CV of edge weights, and TPP3 were qualitatively consistent with the full dataset, with behavioural-cost effects remaining in the same direction (Supplementary Information S14).

All analyses were conducted in R (v4.4.1; R Core Team, 2024). Linear mixed models (LMMs) with Gaussian error distributions were fitted using the R package ‘lme4’ (Bates et al., 2015), and generalised linear mixed models (GLMMs) with binomial and beta error distributions were fitted using the ‘glmmTMB’ package (McGillycuddy et al., 2025). Model fit was validated via diagnostic plots for LMMs and ‘DHARMa’ simulated residuals for GLMMs (Hartig, 2016). p-values for the Gaussian models were obtained via the ‘lmerTest’ package (Kuznetsova et al., 2017). Estimates are presented on the identity scale (Gaussian) or logit scale (Binomial/Beta). For logit-link models, 95% confidence intervals were calculated using Wald approximations and exponentiated onto the odds-ratio scale. Post-hoc pairwise comparisons were performed using ‘emmeans’ package with Tukey adjustments (Lenth & Piaskowski, 2017).

### Ethical Note

This study analysed publicly available, previously collected data. No animals were handled or observed by the authors, and no ethical approval was required.

## Results

Individual degree ranged from 2 to 632 (mean = 70.40, median = 69.00), with considerable variation both within and between networks. Social differentiation (CV of edge weights) ranged from 0 to 3.91 (mean = 0.94, median = 0.93), and TPP3 ranged from 0.016 to 0.99 (mean = 0.26, median = 0.17), indicating substantial variation among individuals in both the heterogeneity and concentration of their social relationships. Full data distributions and model result tables are available in the Supplementary Information (S8-S13).

### Does total social investment (strength) remain constant as number of partners increases? (Model 1)

A trade-off between relationship quantity and quality would be expected if individuals distribute a relatively fixed amount of social investment across their partners. Under a strict trade-off scenario, we would expect a slope of zero, indicating that relationship strength remains fixed even as degree increases, while under a complete lack of trade-off total relationship strength would increase proportionally with degree, producing a positive 1:1 relationship. We found that, relative to others in their network, individuals with more partners had higher total social investment (strength) (*β* = 0.637, 95% CI [0.575, 0.700], *t*(82.8) = 20.30, *p* < 0.001). This indicates no complete quantity–quality trade-off, although strength increased less than proportionally with partner number, suggesting a partial trade-off. This relationship did not differ between high- and low-cost behaviours (*β* = −0.018, 95% CI [−0.092, 0.056], *t*(344.6) = −0.48, *p* = 0.632).

Species varied in how strongly total strength increased with an individual’s degree. The species-level random slope had a standard deviation of 0.17 (σ² = 0.030), around a mean slope of 0.64 (β = 0.64, SE = 0.03, p < 0.001), indicating that the relationship was consistently positive on average but differed in steepness among species.

### Are individuals with more social partners less likely to show any social differentiation (CV > 0)? (Model 2: Binomial)

There was a statistically significant positive association between degree and the likelihood of non-zero CV (OR = 6.701, 95% CI = [4.172, 10.762], z = 7.868, *p* < 0.001), suggesting that as individuals gain more social partners, they are more likely to display social differentiation, contrary to our prediction. This relationship differed by behavioural cost, with a significantly steeper rate of increase in the likelihood of non-zero CV with degree for high-cost interactions compared to low-cost ones (OR = 0.558, 95% CI = [0.393, 0.795], z = -3.239, *p* = 0.0012).

At the network level, individuals in networks with higher mean degree were more likely to have non-zero CVs (OR = 1.029, 95% CI = [1.010, 1.048], *z* = 2.989, *p* = 0.003). The probability of non-zero CVs did not differ significantly between captive and non-captive populations (OR = 4.561, 95% CI = [0.492, 42.285], z = 1.336, *p* = 0.182), nor was there a statistically significant interaction between population type and degree (Degree × Population type: OR = 0.774, 95% CI = [0.373, 1.608], z = −0.687, *p* = 0.492). Data collection technique was retained as a significant predictor, though post-hoc pairwise comparisons revealed only one significant contrast: CMR (Capture Mark Recapture) was associated with lower odds of non-zero CV relative to focal sampling (OR = 0.009, 95% CI = [0.001, 0.12], z = -3.494, *p* = 0.014). All other contrasts were statistically non-significant (*p* > 0.05), with extremely wide confidence intervals throughout reflecting sparse method representation and high uncertainty (Supplementary Information S10).

Species-level random intercept variance (σ² = 7.85) was substantially larger than network-level variance (σ² = 1.10), indicating that the likelihood of social differentiation varies more between species than between networks within species, with additional variation in the degree-social differentiation relationship across species (slope variance σ² = 0.43).

### Among individuals showing differentiation, does its magnitude decrease with the number of social partners? (Model 3: Gaussian)

Contrary to our prediction, individuals with more partners showed greater social differentiation (Fig.3), with CV increasing with degree (β = 0.078, 95% CI = [0.050, 0.107], t(91.0) = 5.408, p < 0.001; high-cost behaviours as the reference level). As predicted, this relationship was moderated by behavioural cost (β = −0.050, 95% CI = [-0.079, −0.021], t(399.2) = -3.413, p < 0.001): for low-cost behaviours, there was no evidence of a degree-CV relationship (β = 0.028, 95% CI = [-0.003, 0.059], t(82.6) = 1.811, p = 0.074). The effect of degree on CV was therefore stronger for high-cost than low-cost behaviours, as predicted.

**Figure 3.**
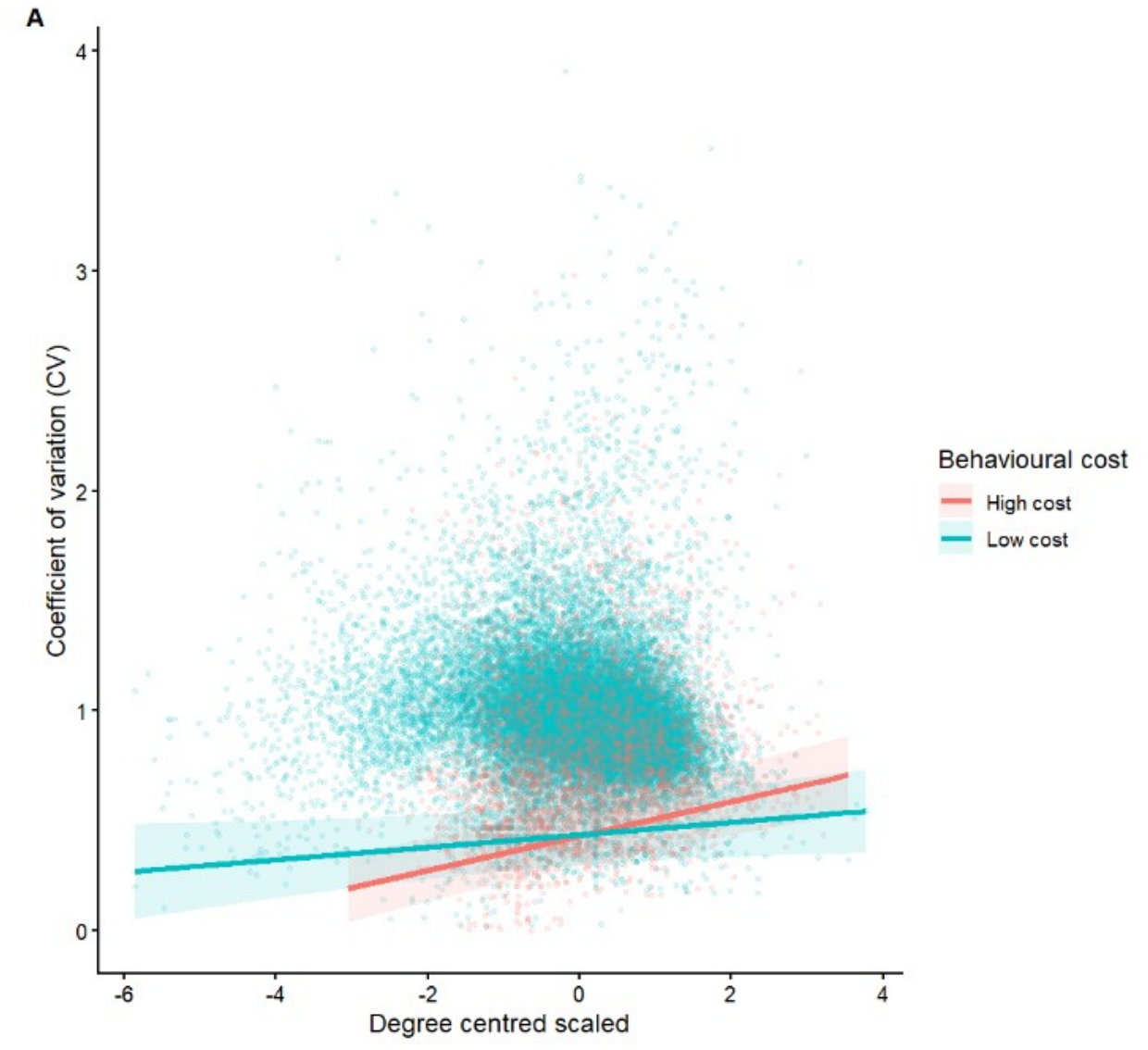
Relationship between degree (centred and scaled) and coefficient of variation (CV) in relationship strength. Data points are coloured by behavioural cost category: high-cost (red) and low-cost (blue). Lines represent model-predicted relationships, with predictions calculated by fixing degree and behavioural cost category while marginalising over the observed distribution of other covariates. Predictions are shown only within the observed degree range for each cost category.

Network mean degree had no statistically significant effect on individual CV (β = 0.0003, 95% CI = [-0.0001, 0.001], t(360.7) = 1.465, *p* = 0.144). Captive populations showed statistically significantly higher baseline social differentiation than non-captive populations (β = 0.175, 95% CI = [0.075, 0.275], t(289.0) = 3.442, *p* < 0.001), though the degree-CV slope did not statistically significantly differ between captive and non-captive networks (β = −0.029, 95% CI = [-0.064, 0.006], t(206.1) = - 1.612, *p* = 0.109). Data collection technique was also a statistically significant predictor of CV. Full pairwise comparisons are provided in the Supplementary Information (S10-S13).

Species varied in both their baseline social differentiation and to a lesser extent, how strongly social differentiation depended on degree (Fig. 4). Species-level intercept variance (σ^2^ = 0.049) was much larger than network-level variance (σ² = 0.008), and the species-level random slope variance for degree was σ² = 0.007. However, for many species (41/63), confidence intervals were wide and overlapped zero.

**Figure 4.**
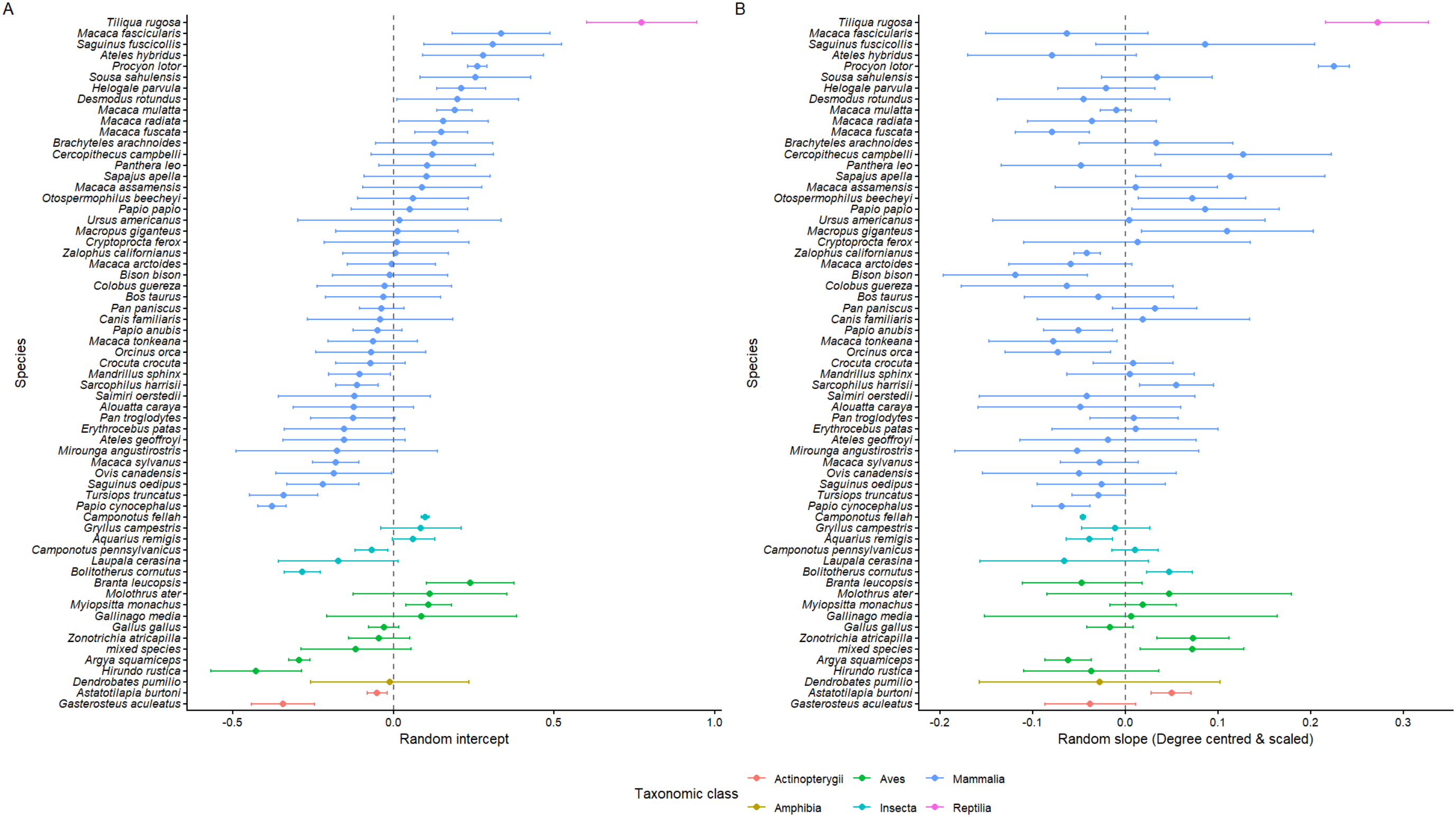
Species-level random effects from the Gaussian LMM (Model 3). (A) Random intercepts for social differentiation (CV) and (B) random slopes for how social differentiation (CV) changes across within-network centred degree, estimated for each species. Points represent BLUP estimates and horizontal lines represent approximate 95% confidence intervals (±1.96 SE). The dashed vertical line indicates zero. Species whose confidence intervals do not cross zero show the most consistent deviation from the population-average effect. Species are ordered within taxonomic class by intercept value (A) and the same ordering is preserved in (B) to facilitate comparison. Colours indicate taxonomic class. All other model random effect results are reported in the Supplementary Information.

### Do individuals with more social partners exhibit lower investment in their top three partners? (Models 4 & 5: TPP3)

#### Quintile model (Model 4)

In agreement with our prediction, individuals with more social partners showed consistently lower concentration of investment into their top 3 partners (Fig. 5). Relative to the ‘very low’ degree quintile, all higher quintiles showed statistically significantly reduced TPP3 (all *p* < 0.001), with individuals in the ‘very high’ degree quintile showing 62% lower TPP3 (OR = 0.379, 95% CI = [0.321, 0.448], z = -11.36, *p* < 0.001) than those in the ‘very low’ degree quintile.

**Figure 5.**
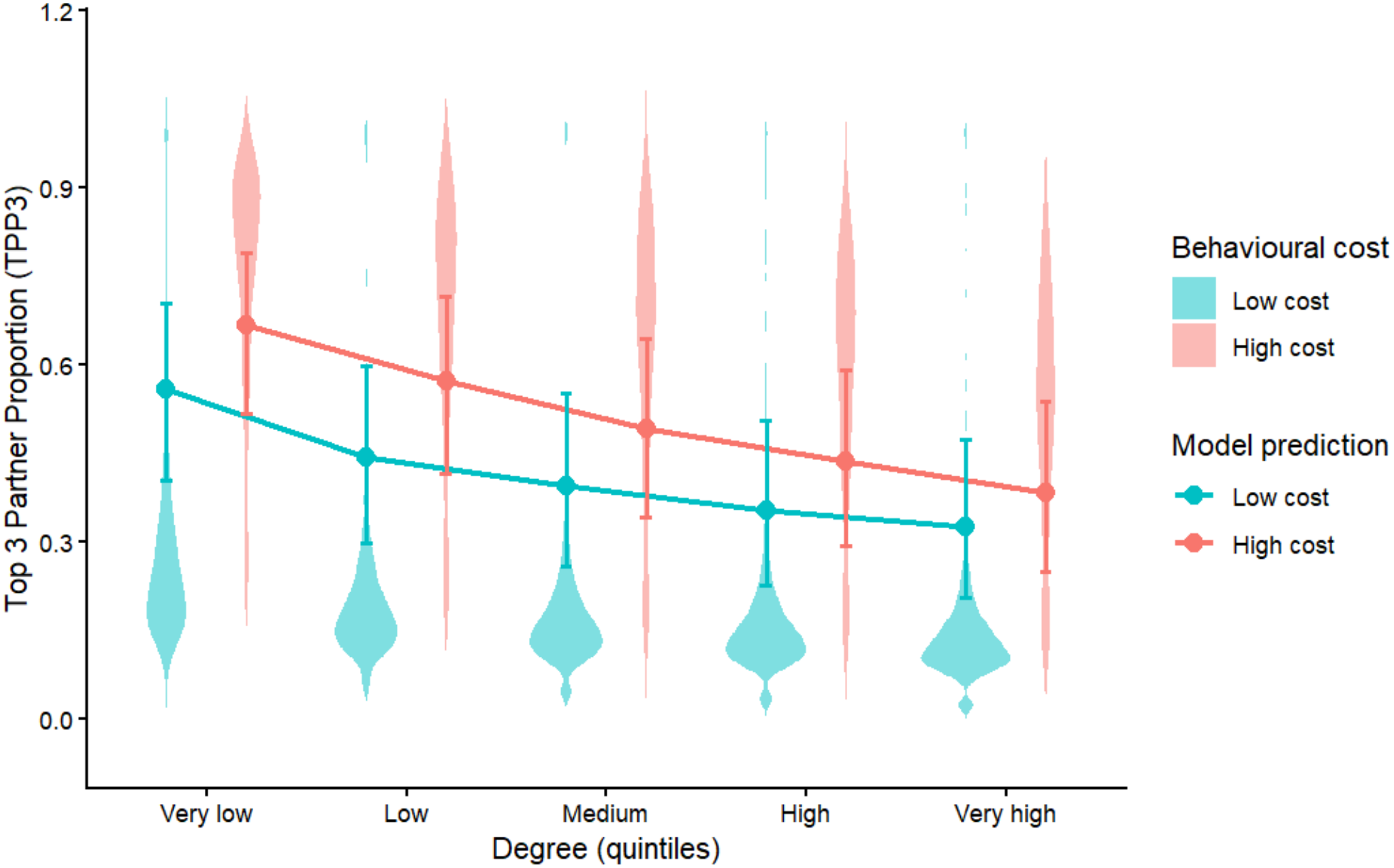
Relationship between degree and top 3 partner proportion (TPP3) across behavioural cost categories, based on the beta GLMM (Model 4). Violin plots show the distribution of TPP3 across each degree quintile separated by low-cost (blue) and high-cost (red) behaviours. Points and lines indicate model-predicted means from a beta regression, with error bars indicating 95% confidence intervals. Predictions are marginalised over the observed distribution of covariates and averaged across random effects of species and networks. Note that model prediction lines do not perfectly coincide with violin plot means because the violin plots reflect raw, unadjusted data, whereas model predictions represent the expected response after accounting for all other fixed covariates and averaging over species and network random effects.

At ‘very low’ degree, high-cost behaviours were associated with statistically significantly greater concentration of investment in top partners relative to low-cost behaviours (OR = 1.585, 95% CI [1.292, 1.943], *z* = 4.424, *p* < 0.001). This difference was not detectably different at ‘low’ and ‘medium’ degree (both *p* > 0.18), but was smaller, although statistically significant, at ‘high’ (OR = 0.893, 95% CI = [0.800, 0.996], *z* = −2.040, *p* = 0.041) and ‘very high’ degree (OR = 0.816, 95% CI = [0.720, 0.926], *z* = −3.147, *p* = 0.002). TPP3 therefore declined more steeply with degree for high-cost than low-cost behaviours, narrowing the gap between cost categories at higher degree.

Post-hoc comparisons confirmed this: from the lowest to highest quintile, odds of concentrated investment declined by a factor of 2.67 for low-cost behaviours (OR = 2.67, 95% CI = [2.26, 3.15], *z* = 11.939, *p* < 0.001) and 3.27 for high-cost behaviours (OR = 3.27, 95% CI = [2.81, 3.80], *z* = 15.590, *p* < 0.001).

Network-level mean degree showed a strong negative effect on TPP3 (β = −0.015, OR = 0.985, 95% CI = [0.984, 0.987], z = -17.325, *p* < 0.001), indicating that individuals in more connected networks invest proportionally less in their top partners. Population type had no statistically significant effect on TPP3 (β = 0.015, OR = 1.015, z = 0.080, 95% CI = [0.702, 1.469], *p* = 0.936), nor did it alter the relationship between degree and TPP3 (all degree × population type interactions: *p* > 0.24). Data collection technique statistically significantly affected TPP3, with higher-resolution and automated methods (e.g. loggers) yielding higher estimates than broad, event-based sampling (e.g. all-occurrence sampling; Supplementary Information S10-S13).

Species-level variance in baseline TPP3 (Intercept: σ^2^ = 0.680) was 5.6 times larger than network-level variance (σ^2^ = 0.121). Species also differed increasingly in how TPP3 changed relative to very low degree. Variance among species increased progressively from low (σ² = 0.049) to very high degree (σ² = 0.231). Thus, species were more variable in the extent to which TPP3 declined with degree at higher levels of connectivity. Notably, the Eastern grey kangaroo (*Macropus giganteus*) was the only species to show an increasing TPP3 trajectory across quintiles (Supplementary Information S12).

#### Robustness check: Standard deviation categorisation (Model 5)

Results using degree binned into five standard deviation categories were qualitatively consistent with Model 4, with higher-degree individuals showing lower concentration of investment in their top three partners. The cost interaction was only apparent in the highest categories (Supplementary Information S13).

## Discussion

Our study tested whether the trade-off between social network quantity and quality is a general feature of animal sociality among individuals, and whether this trade-off differs between high- and low-cost social behaviours. Across 661 networks spanning 63 species, our results pointed to only a weak quantity–quality trade-off being detectable at an among-individual level. However, the relationship between partner number and relative investment in different partners was moderated by behavioural cost. Overall, this suggests that if a trade-off between social relationship quantity and quality is present, it is difficult to detect among individuals and may manifest in a way that depends on the type of social interaction or behaviour measured.

First, we found that individuals with more partners also had greater total investment in those partners meaning that social effort was not a fixed budget divided among partners. However, strength increased less than proportionally with degree, so average investment per partner declined as partner number increased, suggesting that quantity does weakly constrain quality even in the absence of a strict trade-off. Consequently, this highlights the complexity of detecting a simple quantity–quality trade-off at the among-individual level, because increases in partner number can be accompanied by simultaneous changes in both total investment and how it is distributed across partners.

Contrary to expectations, individuals with relatively more partners also showed greater differentiation of investment across all partners (CV). The positive degree–CV relationship highlights a broader problem with CV as a stand-alone measure of social differentiation (Whitehead, 2008). Increasing CV with degree does not indicate that social quality is rising as quantity increases; rather, it suggests individuals adopt a tiered investment structure, maintaining a few strong relationships alongside a growing periphery of weaker associations. Consistent with this, Schülke *et al*. (2022) showed that weak ties accumulate faster than strong ones, and this distributional asymmetry alone is sufficient to drive CV upward. That is, adding many weak ties lowers the mean and raises the relative dispersion, so CV can increase with degree without any increase in differentiation. This points to a fundamental limitation: CV is a measure of relative dispersion, not of absolute investment, and is mechanically sensitive to sample size and the underlying mean–variance relationship of the edge-weight distribution (Senior *et al.,* 2020). As such, CV should not be treated uncritically as a direct index of selectivity, particularly when compared across individuals or networks that differ systematically in degree (Morrison *et al.,* 2020).

As predicted, individuals with relatively more partners directed a smaller proportion of their total investment to their top three partners (TPP3). Declining social investment in top partners with increasing degree does not necessarily imply that absolute investment in core relationships decreases as partner number increases. Total social investment may be genuinely fixed by time-budget constraints, such that adding partners forces a redistribution of effort away from top relationships (e.g., Lehmann et al., 2007). Alternatively, given the evidence from species where strong core bonds are maintained at high degree (e.g., Dakin & Ryder, 2020), top-partner investment may remain approximately constant while total social effort expands as more peripheral partners are added, diluting the proportional contribution of core bonds to the total. Our strength and CV results help distinguish these scenarios. strength increased with degree, which is inconsistent with a strict fixed social budget and suggests that total investment expands as partners may be added. It rose less than proportionally, however, so investment per partner declined, and the increase in CV indicates that investment became more uneven. This pattern fits individuals retaining a few strong core bonds while adding weaker peripheral ones, which would lower TPP3 without core investment falling (McFarland *et al*., 2017). Reduced TPP3 for individuals with more social partners is consistent with more socially well-connected individuals following (at least) a partial quantity strategy: social investment is distributed across a wider pool, and top partnerships, however strong in absolute terms, represent a smaller and smaller fraction of that total.

As predicted, we found that the trade-off between quantity and quality was moderated by behavioural cost. Social investment was more concentrated in top partners and declined more steeply with increasing degree in high-cost than low-cost behaviours. Consistent with this, we specifically found that CV increased with increasing degree in high-cost but not low-cost behaviours. These findings are consistent with the ARF’s proposal that high-cost social support relies on investment in relationship quality whereas low-cost tolerance favours quantity, but it extends the framework by showing that behavioural cost can modulate the quantity-quality trade-off (De Moor & Brent 2025). High-cost behaviours are more demanding and, under conditions where individuals are assumed to operate within a fixed time/energy budget, adding more partners should force a stronger reduction or redistribution of investment in existing partners than low-cost behaviours. Grooming is a clear case: time spent grooming one partner is unavailable for another. An individual with five grooming partners can invest fairly evenly, whereas one with twenty is effectively forced to groom two or three partners intensively and the rest opportunistically (Dunbar, 1991, 1992). Spatial proximity, a low-cost behaviour, is different. It can be maintained simultaneously with many partners at negligible cost because occupying the same space as one groupmate does not preclude co-occurrence with others. We also found, however, that individuals with more partners also maintained stronger relationships overall, meaning that increased sociality does not always mean simply dividing a fixed amount of effort among more partners. Instead, some individuals may have the capacity to invest more socially in all their partners. This is consistent with life-history models of acquisition and allocation, in which differences in the resources individuals acquire allow some to invest more in several competing demands at once, which can mask trade-offs among individuals (Laskowski *et al.,* 2021).

In addition to these effects of an individual’s own degree on measures of relationship quality, we also found that individuals in networks with a higher average degree directed a significantly smaller proportion of total investment toward their top three partners, indicating that network-level connectivity may also constrain how social investment is distributed across partners. In highly connected networks, an individual’s preferred partners are themselves connected to many others, reducing reciprocation rates and expanding the effective pool of competing relationships (Dunbar, 1991; Lehmann et al., 2007). The significant TPP3 effect also provides network-level empirical support for the theoretical prediction that group size structurally constrains relationship depth regardless of individual social strategy (Dunbar, 1991; Lehmann et al., 2007). Interestingly, captive populations showed higher baseline CV than non-captive populations (Pacheco & Madden, 2021), but the degree–CV and degree–TPP3 relationships did not differ between settings, suggesting that the core quantity–quality relationship could be robust to population context. Species varied substantially in baseline differentiation (CV and TPP3) and in how it changed with degree, likely reflecting a mix of phylogenetic history and species-specific factors such as social organisation, mating system, and cognitive capacity for tracking relationships (Dunbar, 1992; Shultz & Dunbar, 2007).

## Limitations

Several limitations constrain interpretation of the present results and point toward future research directions, many of which converge on a need to continually expand our data capabilities for comparative social network analysis with more species, behaviour types, and longitudinal network observations (Albery, Bansal & Silk, 2024). The binary categorisation of behavioural cost, while necessary, collapses substantial heterogeneity within cost categories, and is compounded by considerable inconsistency in interaction types. A continuous cost axis based on species- and behaviour-specific estimates of energetic expenditure (as in Fürtbauer et al., 2024), pathogen transmission probability, and opportunity cost would provide substantially finer resolution. Also, 66% of low-cost networks derive from a single species, *Camponotus fellah* (244/372 networks), although our robustness analysis showed that the main results were qualitatively consistent when this species was excluded.

We found that data collection technique explained variation in CV and TPP3, likely reflecting differences in how well methods capture rare versus frequent interactions (Supplementary Information S15). Although these methodological differences cannot be fully resolved statistically, accounting for collection technique as a covariate provides some control for this heterogeneity. Future work could address this limitation by systematically comparing data collection techniques and developing more standardised approaches to data collection in comparative research. In addition, the ASNR provides cross-sectional network snapshots rather than longitudinal individual trajectories, precluding inference about within-individual changes over time. Consequently, we cannot determine whether individuals alter their number or distribution of relationships as their social circumstances change (Siracusa *et al.,* 2022), highlighting the need to think carefully about the biological level at which trade-offs emerge (De Moor & Brent, 2025). Longitudinal datasets from primates, cetaceans, and ungulates (Clutton-Brock et al., 1982; Connor & Krützen, 2015; Ellis et al., 2021; Goodall, 1964; Siracusa et al., 2025) would allow these relationships to be tested within individuals across time.

Finally, our study highlights that species differ in the quantity-quality relationship, which we accounted for with random slopes. Next steps could consider phylogenetic reasons why species differ, since historical effects can shape variation in social behaviour even when sociality is measured with relatively simple metrics (Fuentes-González & Martins, 2019).

Phylogenetic comparative methods could then clarify whether between-species variation in the quantity-quality slope reflects adaptation to different socioecological pressures or phylogenetic constraints.

## Conclusion

In this study, we found that individuals with more partners did not simply sacrifice relationship quality; total social investment increased with the number of partners, although average investment per partner declined. With increasing degree, investment also became more variable among partners (higher CV), suggestive of a tiered structure in which a few stronger relationships are maintained alongside a growing periphery of weaker ones. At the same time, the proportion of investment going to an individual’s top three partners (TPP3) fell, as the periphery of weak ties absorbed a growing share of the total social investment. These latter effects were strongest for high-cost behaviours. Together our findings suggest that social relationships may not always operate under a strictly fixed investment budget.

Instead, individuals with more partners (quantity) may also invest more in relationships overall (quality), with behavioural cost shaping how that investment is allocated. By showing that the relationship between social quantity and quality is not fixed, but can be amplified under high-cost behaviours, these findings extend the ARF (De Moor & Brent, 2025), and illustrate that understanding trade-offs in animal social strategies requires explicit consideration of the behaviours through which individuals interact. Further work to better resolve behavioural, population and species differences in these patterns should therefore be a priority as growing human pressures change the constraints acting on social animals.

## Data accessibility

Supplementary Information is available with the manuscript. All data and code needed to reproduce the analyses is available at https://doi.org/10.5281/zenodo.25495812. The social network data used in this study are publicly available from the Animal Social Network Repository (ASNR version 3) at https://github.com/bansallab/asnr (Sah et al., 2019).

## Acknowledgements

We thank the Animal Social Network Repository team and researchers who shared their data openly. NW and MJS are supported by Royal Society University Research Fellowship URF/R1/221800.

