## Supplementary Information for "Can we detect a trade-off between social network quantity and quality across species?"

#### Contents


S1. Full exclusion criteria

S2. Distribution of networks in the final dataset

S3. Full species list

S4. Behavioural cost categorisation

S5. Definitions of interaction types

S6. Social quality measures: Correlation and PCA

S7. Grouping of data collection techniques

S8. Distributions of degree, CV and TPP3

S9. Model 1 - Association strength (Gaussian LMM)

S10. Model 2 - Binomial GLMM

S11. Model 3 - Gaussian LMM

S12. Model 4 - TPP3 (Quintiles)

S13. Model 5 - TPP3 (SD)

S14. Robustness analysis: Camponotus fellah excluded

S15. Average effect of data collection technique

S16. Reference list


#### S.1 Full exclusion criteria

##### S.1.1 Unweighted networks

We excluded networks with edge weight type ‘unweighted’ ($n = 98$ networks) as these provide no information on interaction strength, which is necessary for calculating social differentiation.

##### S.1.2 Small networks ($N < 6$ nodes)

We excluded networks with fewer than six nodes ($n = 27$ networks) because small network size fundamentally constrains the range of possible structural configurations, making social network measures unstable artefacts of mathematical necessity rather than reflections of social strategy (Anderson et al., 1999; Faust, 2006). A minimum of six individuals provides 15 possible dyadic relationships ($N(N-1)/2$), allowing degree to range from 0 to 5 with sufficient variation for reliable calculation of the social network measures. Below this threshold, such as at $N=3$ (3 dyads) or $N=5$

(10 dyads), metrics become mathematically constrained. While other social network studies have adopted a more conservative threshold of $N \geq 10$ (e.g., Beck et al., 2023), this would disproportionately eliminate 27% of species from the ASNR, including ecologically valid small groups: 69% of Barbary macaque (*Macaca sylvanus*) networks (9/13 lost), 89% of mandrill (*Mandrillus sphinx*) networks (8/9 lost), and 73% of bonobo (*Pan paniscus*) networks (8/11 lost). An $N \geq 10$ threshold would also eliminate the well-replicated cichlid *Astatotilapia burtoni* entirely (56 networks, all $N < 10$). Our $N \geq 6$ criterion retains 92% of species while balancing statistical sensitivity with the biological reality of taxa with naturally small group sizes, such as black-and-white colobus monkey (*Colobus guereza*, average group size 6.5; Harris & Chapman, 2007) and dwarf mongooses (*Helogale parvula*, average group size 8–9; Rood, 1990).

##### S.1.3 Structural and methodological artefacts

We excluded networks with interaction type ‘social projection bipartite’ ($n = 343$ networks), and interaction type ‘overall mix’ ($n = 3$ networks) to avoid structural artefacts arising from the projection process, and to avoid the confounding effects of aggregating heterogenous behaviours (e.g., grooming, body contact, spatial proximity, and agonistic interactions were combined in the *Macaca assamensis* network; Puga-Gonzalez et al., 2018; Table S7).

We also removed four *Thamnophis butleri* (Butler’s garter snake) spatial proximity networks (Networks 1019, 1020, 1021, 1022) and four *Ctenomys* opimus (Highland tuco-tuco) spatial proximity networks (Networks 990, 991, 992, 993). Edges in these networks were determined by spatial overlap using mark-capture-recapture rather than direct spatial co-occurrence, representing indirect rather than direct contact, which is not comparable to the direct interaction networks in the rest of the ASNR.

##### S.1.4 Uninformative individuals and networks

We removed individuals with degree $\leq 1$ (i.e., connected to only one or zero partners) (16,525 individuals; 27 networks removed entirely), as selectivity cannot be meaningfully calculated with fewer than two social partners. Networks that, after this step, contained fewer than 2 usable individuals were also excluded (Networks 793 and 854).

We excluded networks in which all individuals had identical edge weights ($n = 82$ networks), as these provide no information on variation in selectivity (all $CV = 0$). Note: a further 738 individuals (2.2%; 738/33675) exhibited zero social differentiation ($CV = 0$), meaning they distributed social effort equally across all partners, but were retained as other individuals within their networks showed social differentiation ($CV > 0$). We tested whether presence versus absence of any selectivity is itself predicted by our explanatory variables using a binomial model (see Model 2 in the model specifications (Sections S8–S12)).

We excluded 104 networks (895 individuals) in which all individuals had identical degrees (i.e., degree variance = 0 within the network). In these networks, every individual had the exact same number of social partners, resulting in a standard deviation of degree of zero. This creates two problems: (1) mathematically, within-network centred degree (Degree - Mean(Degree)) equals zero for all individuals, making it impossible to estimate individual-level effects, and (2) conceptually, these networks provide no information on how variation in social connectivity relates to selectivity, which is central to testing the quantity-quality trade-off.

We excluded two networks with missing weight attributes (Networks 340, 356) and one network with zero nodes (Network 313).

Five networks had missing edge weight type data. Three *Panthera leo* proximity networks (Networks 771, 772, 773) were manually inspected and identified as frequency data based on sampling descriptions and retained, while one *Panthera leo* ordinal proximity network (Network 774), and one unweighted *Stegodyphus dumicola* physical contact network (Network 915) were excluded. Network 774 was omitted because its edge weights represented ordinal spatial tiers (1, 2, 3) rather than continuous interaction frequencies. Including such categorical data would bias the CV, which requires a continuous scale to accurately represent the heterogeneity of social investment (Farine & Whitehead, 2015; Whitehead, 2008). Network 915 was excluded as unweighted networks provide no information on interaction strength, necessary for social differentiation.

### S.2 Distribution of networks in the final dataset

***Table S1.*** *Geographic distribution of networks included in the final dataset (N = 661 networks, 63 species, 32 countries). Countries are ranked by number of species. The dataset spans six continents (Europe, North America, Africa, Asia, South America, Oceania), demonstrating the global scope of the ASNR. Networks (n): Number of social networks from that country. Species (n): Number of unique species represented. Classes (n): Number of taxonomic classes (Mammalia, Aves, Actinopterygii, Insecta, Reptilia, Amphibia) represented. The ‘Multiple’ category represents captive networks with geographical location listed across the Netherlands, France, UK, Germany, and Belgium. Note: the total species count in this table (70) is greater than the number of unique species in the final dataset (63) because there are 5 species that have networks from 2 countries (Gasterosteus aculeatus: UK, USA; Macaca fuscata: Japan, Canada; Macaca sylvanus: Morocco, Germany; Mandrillus sphinx: Gabon, Portugal; Saguinus Oedipus: Germany, Mixed), and 1 network with networks from 3 countries (Macaca mulatta: Netherlands, Puerto Rico, USA).*

| Country | Species (n) | Networks (n) | Classes (n) |
| --- | --- | --- | --- |
| United States | 22 | 182 | 4 |
| Australia | 5 | 16 | 3 |
| Kenya | 3 | 48 | 1 |
| Multiple (Netherlands, France, UK, Germany, Belgium) | 3 | 14 | 1 |
| Germany | 3 | 6 | 1 |
| United Kingdom | 2 | 24 | 2 |
| India | 2 | 3 | 1 |
| Netherlands | 2 | 3 | 2 |
| Puerto Rico | 2 | 3 | 1 |
| Canada | 2 | 2 | 1 |
| Colombia | 2 | 2 | 1 |
| Costa Rica | 2 | 2 | 2 |
| Switzerland | 1 | 244 | 1 |
| Israel | 1 | 61 | 1 |
| South Africa | 1 | 10 | 1 |
| Morocco | 1 | 8 | 1 |
| Japan | 1 | 6 | 1 |
| Portugal | 1 | 6 | 1 |
| Georgia | 1 | 2 | 1 |
| Paraguay | 1 | 2 | 1 |
| Spain | 1 | 2 | 1 |
| Tanzania | 1 | 2 | 1 |
| Brazil | 1 | 1 | 1 |
| Ethiopia | 1 | 1 | 1 |
| France | 1 | 1 | 1 |
| Gabon | 1 | 1 | 1 |
| Italy | 1 | 1 | 1 |
| Ivory Coast | 1 | 1 | 1 |
| Madagascar | 1 | 1 | 1 |
| Norway | 1 | 1 | 1 |
| Panama | 1 | 1 | 1 |
| Zambia | 1 | 1 | 1 |

***Table S2.*** *Distribution of networks by population type and taxonomic class. Number of networks (661) categorised by population type: captive (406 networks) vs. non-captive (wild/free/semi-ranging; 255 networks). Non-captive populations include wild, free-ranging, and semi-ranging animals in natural or semi-natural environments. Captive populations include animals in zoos, laboratories, or controlled breeding facilities). Population type was included as a fixed effect in all models to account for potential differences in behaviour between captive and non-captive populations (e.g., partner availability, social density, or interaction rates).*

| Population type | Amphibia | Aves | Insecta | Mammalia | Reptilia | Actinopterygii | Total (n) |
| --- | --- | --- | --- | --- | --- | --- | --- |
| Non-captive (wild/free/semi-ranging) | 1 | 70 | 2 | 181 | 1 | 0 | 255 |
| Captive | 0 | 30 | 281 | 34 | 0 | 61 | 406 |

***Table S3.*** *Number of networks by taxonomic class and data collection technique. Data collection technique was included as a fixed effect in all models because different methods could systematically affect network properties.*

| Data collection technique | Actinopterygii | Amphibia | Aves | Insecta | Mammalia | Reptilia | Total |
| --- | --- | --- | --- | --- | --- | --- | --- |
| Video | 61 | 0 | 0 | 262 | 1 | 0 | 324 |
| Capture-mark-recapture (CMR) | 0 | 1 | 2 | 0 | 8 | 0 | 11 |
| All-occurrence/Event sampling | 0 | 0 | 8 | 1 | 15 | 0 | 24 |
| Focal sampling | 0 | 0 | 61 | 0 | 76 | 0 | 137 |
| Logger | 0 | 0 | 2 | 0 | 64 | 1 | 67 |
| Observation | 0 | 0 | 20 | 8 | 3 | 0 | 31 |
| Scan/Instantaneous sampling | 0 | 0 | 7 | 12 | 39 | 0 | 58 |
| Photographic survey | 0 | 0 | 0 | 0 | 1 | 0 | 1 |
| Unspecified | 0 | 0 | 0 | 0 | 8 | 0 | 8 |
| **Total** | 61 | 1 | 100 | 283 | 215 | 1 | 661 |

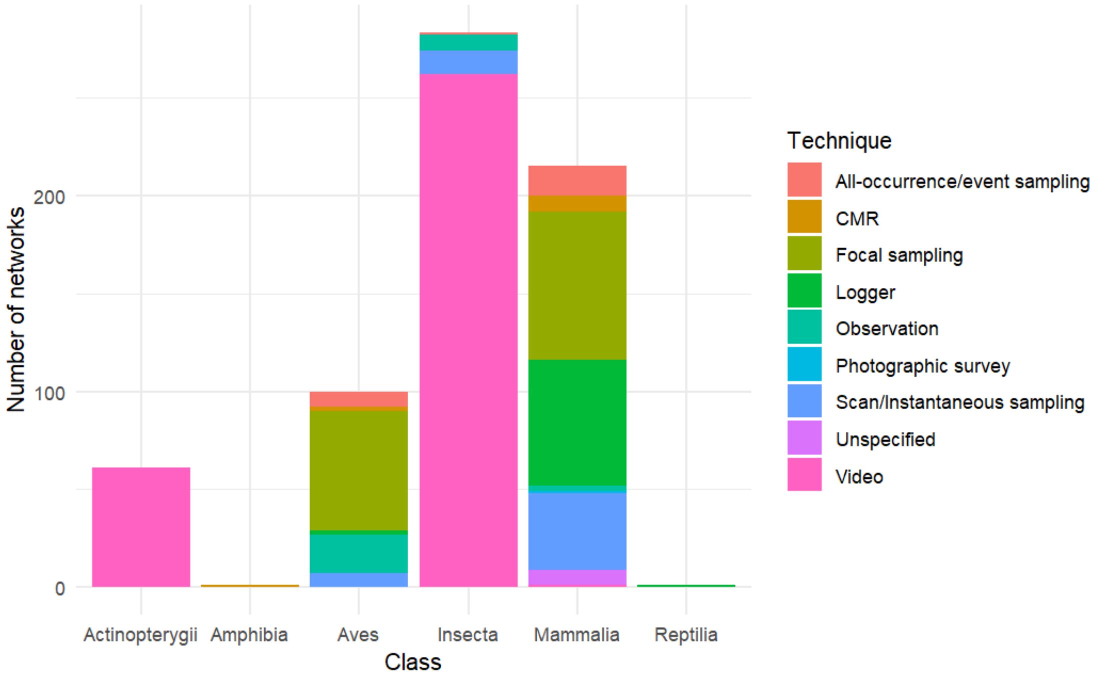


***Figure S1.*** *Distribution of networks by taxonomic class and data collection technique. Each colour represents a different data collection technique, grouped into 9 categories. Data collection method was included as a fixed effect in all models because different methods could systematically affect network properties.*

***Table S4.*** *Final dataset broken down by taxonomic class. The dataset is heavily weighted toward Insecta (283 networks, 26566 individuals, 6 species), primarily due to extensive data from Camponotus fellah (244 networks, 25303 individuals). This taxonomic imbalance reflects both the availability of social network data in the ASNR and the exclusion criteria applied. All statistical models included random effects for species to account for phylogenetic non-independence.*

| Class | Networks (n) | Individuals (n) | Species |
| --- | --- | --- | --- |
| Insecta | 283 | 26,566 | 6 |
| Mammalia | 215 | 5,125 | 44 |
| Aves | 100 | 1,334 | 9 |
| Actinopterygii | 61 | 584 | 2 |
| Amphibia | 1 | 6 | 1 |
| Reptilia | 1 | 60 | 1 |

***Table S5.*** *Final dataset broken down by interaction type, grouped into high-cost and low-cost social behaviours. High-cost behaviours (289 networks, 4649 individuals, 58 species) included grooming, dominance, mating, physical contact (excluding Camponotus fellah), non-physical social interactions, food sharing, and trophallaxis. Low-cost behaviours (372 networks, 29026 individuals, 25 species) included physical contact in Camponotus fellah, spatial proximity, group membership, and foraging. The dataset is numerically dominated by low-cost behaviours due to extensive Camponotus fellah physical contact networks (accounting for 87% of all individuals across low-cost behaviours). Note that interaction types are not mutually exclusive across networks (e.g., some studies measured both grooming and dominance in the same population), but each network represents only one interaction type. Species counts reflect the number of unique species contributing data for each interaction type; some species contributed multiple networks of the same interaction type, and some species appear in both high- and low-cost categories (e.g., a species with both grooming and proximity networks).*

| Interaction Type | Networks (n) | Individuals (n) | Species (n) |
| --- | --- | --- | --- |
| **High Cost** | | | |
| Grooming | 89 | 1223 | 23 |
| Dominance | 97 | 1280 | 12 |
| Mating (FE/NFE) | 41 | 1033 | 13 |
| Physical contact (excluding *Camponotus fellah*) | 14 | 502 | 6 |
| Non-physical social interaction | 18 | 159 | 1 |
| Food sharing | 14 | 105 | 2 |
| Trophallaxis | 16 | 347 | 1 |
| TOTAL | 289 | 4649 | 58 |

| Interaction Type | Networks (n) | Individuals (n) | Species (n) |
| --- | --- | --- | --- |
| **High Cost** | | | |
| **Low Cost** | | | |
| Physical contact (*Camponotus fellah*) | 244 | 25303 | 1 |
| Spatial proximity | 117 | 3359 | 19 |
| Group membership | 9 | 321 | 4 |
| Foraging | 2 | 43 | 1 |
| TOTAL | 372 | 29026 | 25 |

### S.3 Full species list

***Table S6.*** *Full table of the unique species and their interaction types in the final dataset. Total: 63 species (6 classes) across 661 networks with 10 different interaction types. Actinopterygii: 2 species, 61 networks; Amphibia: 1 species, 1 network; Aves: 9 species (including 1 network defined as ‘mixed species’), 100 networks; Insecta: 6 species, 283 networks; Mammalia: 44 species, 215 networks; Reptilia: 1 species, 1 network.*

| Species | Dominance | Group membership | Spatial proximity | Mating (FE/NFE) | Food sharing | Grooming | Non-physical social interaction | Physical contact | Foraging | Trophallaxis | Total networks |
| --- | --- | --- | --- | --- | --- | --- | --- | --- | --- | --- | --- |
| **Actinopterygii** | | | | | | | | | | | |
| *Astatotilapia burtoni* | 56 | 0 | 0 | 0 | 0 | 0 | 0 | 0 | 0 | 0 | 56 |
| *Gasterosteus aculeatus* | 0 | 1 | 4 | 0 | 0 | 0 | 0 | 0 | 0 | 0 | 5 |
| **Amphibia** | | | | | | | | | | | |
| *Dendrobates pumilio* | 0 | 0 | 0 | 1 | 0 | 0 | 0 | 0 | 0 | 0 | 1 |
| **Aves** | | | | | | | | | | | |
| *Argya squamiceps* | 18 | 0 | 19 | 0 | 13 | 5 | 18 | 7 | 0 | 0 | 61 |
| *Branta leucopsis* | 0 | 0 | 0 | 0 | 0 | 0 | 0 | 0 | 2 | 0 | 2 |
| *Gallinago media* | 0 | 0 | 0 | 1 | 0 | 0 | 0 | 0 | 0 | 0 | 1 |
| *Gallus gallus* | 0 | 0 | 0 | 20 | 0 | 0 | 0 | 0 | 0 | 0 | 20 |
| *Hirundo rustica* | 0 | 0 | 1 | 0 | 0 | 0 | 0 | 1 | 0 | 0 | 2 |
| *Molothrus ater* | 0 | 0 | 0 | 1 | 0 | 0 | 0 | 0 | 0 | 0 | 1 |
| *Myiopsitta monachus* | 8 | 0 | 0 | 0 | 0 | 0 | 0 | 0 | 0 | 0 | 8 |
| *Zonotrichia atricapilla* | 0 | 4 | 0 | 0 | 0 | 0 | 0 | 0 | 0 | 0 | 4 |
| *Mixed species* | 0 | 1 | 0 | 0 | 0 | 0 | 0 | 0 | 0 | 0 | 1 |

| | | | | | | | | | | | |
|---|---|---|---|---|---|---|---|---|---|---|---|
| **Insecta** | | | | | | | | | | | |
| *Aquarius remigis* | 0 | 0 | 0 | 8 | 0 | 0 | 0 | 0 | 0 | 0 | 8 |
| *Bolitotherus cornutus* | 0 | 0 | 12 | 0 | 0 | 0 | 0 | 0 | 0 | 0 | 12 |
| *Camponotus fellah* | 0 | 0 | 0 | 0 | 0 | 0 | 0 | 244 | 0 | 0 | 244 |
| *Camponotus pennsylvanicus* | 0 | 0 | 0 | 0 | 0 | 0 | 0 | 0 | 0 | 16 | 16 |
| *Gryllus campestris* | 0 | 0 | 0 | 2 | 0 | 0 | 0 | 0 | 0 | 0 | 2 |
| *Laupala cerasina* | 0 | 0 | 0 | 1 | 0 | 0 | 0 | 0 | 0 | 0 | 1 |
| **Mammalia** | | | | | | | | | | | |
| *Alouatta caraya* | 0 | 0 | 0 | 2 | 0 | 0 | 0 | 0 | 0 | 0 | 2 |
| *Ateles geoffroyi* | 0 | 0 | 0 | 0 | 0 | 1 | 0 | 0 | 0 | 0 | 1 |
| *Ateles hybridus* | 0 | 0 | 0 | 0 | 0 | 0 | 0 | 1 | 0 | 0 | 1 |
| *Bison bison* | 1 | 0 | 0 | 0 | 0 | 0 | 0 | 0 | 0 | 0 | 1 |
| *Bos taurus* | 1 | 0 | 0 | 0 | 0 | 0 | 0 | 0 | 0 | 0 | 1 |
| *Brachyteles arachnoides* | 0 | 0 | 1 | 0 | 0 | 0 | 0 | 0 | 0 | 0 | 1 |
| *Canis familiaris* | 0 | 0 | 0 | 1 | 0 | 0 | 0 | 0 | 0 | 0 | 1 |
| *Cercopithecus campbelli* | 0 | 0 | 0 | 0 | 0 | 1 | 0 | 0 | 0 | 0 | 1 |
| *Colobus guereza* | 0 | 0 | 0 | 0 | 0 | 1 | 0 | 0 | 0 | 0 | 1 |
| *Crocuta crocuta* | 0 | 3 | 0 | 0 | 0 | 0 | 0 | 0 | 0 | 0 | 3 |
| *Cryptoprocta ferox* | 0 | 0 | 0 | 1 | 0 | 0 | 0 | 0 | 0 | 0 | 1 |
| *Desmodus rotundus* | 0 | 0 | 0 | 0 | 1 | 0 | 0 | 0 | 0 | 0 | 1 |
| *Erythrocebus patas* | 0 | 0 | 0 | 0 | 0 | 1 | 0 | 0 | 0 | 0 | 1 |
| *Helogale parvula* | 0 | 0 | 0 | 0 | 0 | 10 | 0 | 0 | 0 | 0 | 10 |
| *Macaca arctoides* | 0 | 0 | 0 | 0 | 0 | 2 | 0 | 0 | 0 | 0 | 2 |
| *Macaca assamensis* | 0 | 0 | 0 | 0 | 0 | 1 | 0 | 0 | 0 | 0 | 1 |
| *Macaca fascicularis* | 0 | 0 | 0 | 0 | 0 | 2 | 0 | 0 | 0 | 0 | 2 |
| *Macaca fuscata* | 1 | 0 | 1 | 0 | 0 | 5 | 0 | 0 | 0 | 0 | 7 |
| *Macaca mulatta* | 3 | 0 | 0 | 0 | 0 | 6 | 0 | 3 | 0 | 0 | 12 |
| *Macaca radiata* | 0 | 0 | 0 | 0 | 0 | 2 | 0 | 0 | 0 | 0 | 2 |
| *Macaca sylvanus* | 6 | 0 | 0 | 0 | 0 | 4 | 0 | 0 | 0 | 0 | 10 |
| *Macaca tonkeana* | 0 | 0 | 0 | 0 | 0 | 2 | 0 | 0 | 0 | 0 | 2 |
| *Macropus giganteus* | 0 | 0 | 1 | 0 | 0 | 0 | 0 | 0 | 0 | 0 | 1 |
| *Mandrillus sphinx* | 2 | 0 | 2 | 1 | 0 | 2 | 0 | 0 | 0 | 0 | 7 |
| *Mirounga angustirostris* | 1 | 0 | 0 | 0 | 0 | 0 | 0 | 0 | 0 | 0 | 1 |
| *Orcinus orca* | 0 | 0 | 1 | 0 | 0 | 0 | 0 | 0 | 0 | 0 | 1 |

| | | | | | | | | | | | |
|---|---|---|---|---|---|---|---|---|---|---|---|
| *Otospermophilus beecheyi* | 0 | 0 | 1 | 0 | 0 | 0 | 0 | 0 | 0 | 0 | 1 |
| *Ovis canadensis* | 1 | 0 | 0 | 0 | 0 | 0 | 0 | 0 | 0 | 0 | 1 |
| *Pan paniscus* | 0 | 0 | 0 | 0 | 0 | 12 | 0 | 0 | 0 | 0 | 12 |
| *Pan troglodytes* | 0 | 0 | 1 | 0 | 0 | 1 | 0 | 0 | 0 | 0 | 2 |
| *Panthera leo* | 0 | 0 | 2 | 0 | 0 | 0 | 0 | 0 | 0 | 0 | 2 |
| *Papio anubis* | 1 | 0 | 3 | 0 | 0 | 3 | 0 | 0 | 0 | 0 | 7 |
| *Papio cynocephalus* | 0 | 0 | 18 | 0 | 0 | 20 | 0 | 0 | 0 | 0 | 38 |
| *Papio papio* | 0 | 0 | 0 | 0 | 0 | 1 | 0 | 0 | 0 | 0 | 1 |
| *Procyon lotor* | 0 | 0 | 52 | 0 | 0 | 0 | 0 | 0 | 0 | 0 | 52 |
| *Saguinus fuscicollis* | 0 | 0 | 0 | 0 | 0 | 1 | 0 | 0 | 0 | 0 | 1 |
| *Saguinus oedipus* | 0 | 0 | 0 | 0 | 0 | 4 | 0 | 0 | 0 | 0 | 4 |
| *Saimiri oerstedii* | 0 | 0 | 0 | 1 | 0 | 0 | 0 | 0 | 0 | 0 | 1 |
| *Sapajus apella* | 0 | 0 | 0 | 0 | 0 | 1 | 0 | 0 | 0 | 0 | 1 |
| *Sarcophilus harrisii* | 0 | 0 | 12 | 0 | 0 | 0 | 0 | 0 | 0 | 0 | 12 |
| *Sousa sahulensis* | 0 | 0 | 1 | 0 | 0 | 0 | 0 | 0 | 0 | 0 | 1 |
| *Tursiops truncatus* | 0 | 0 | 2 | 0 | 0 | 0 | 0 | 1 | 0 | 0 | 3 |
| *Ursus americanus* | 0 | 0 | 0 | 1 | 0 | 0 | 0 | 0 | 0 | 0 | 1 |
| *Zalophus californianus* | 0 | 0 | 1 | 0 | 0 | 0 | 0 | 0 | 0 | 0 | 1 |
| **Reptilia** | | | | | | | | | | | |
| *Tiliqua rugosa* | 0 | 0 | 1 | 0 | 0 | 0 | 0 | 0 | 0 | 0 | 1 |

### S.4 Behavioural cost categorisation

We categorised interaction types into two behavioural cost categories based on the degree of active effort, time investment, energetic expenditure, opportunity costs, intimacy and risk of injury or pathogen transmission associated with each behaviour (Collier et al., 2022; Freeberg et al., 2012; Rocha et al., 2021). Behavioural cost in this context refers to: (1) the sustained attention and active effort required to perform the behaviour, (2) the energetic demands and physiological stress associated with the interaction, (3) opportunity costs, wherein time spent interacting with one partner represents time unavailable for foraging, vigilance, or other partners (Dunbar 1991, 1992) and (4) the risk of aggression, injury, or pathogen transmission through close contact or fluid exchange (Collier et al., 2022; Sapolsky, 2005).

This distinction aligns with the Adaptive Relationships Framework (De Moor & Brent, 2025). High-cost behaviours correspond to those providing social support: active help, resource sharing, and coalitionary assistance that require trust, reciprocity, and fitness interdependence with specific, reliable partners (De Moor & Brent, 2025). Low-cost behaviours correspond to those providing social tolerance: passive acceptance and safety that arise from mere presence or spatial proximity, allowing individuals to benefit from integration into the broader network without requiring differentiated bonds with specific partners (De Moor & Brent, 2025).

This categorisation was necessary for two reasons: (1) the distribution of interaction types was highly uneven: six interaction types occurred in fewer than 20 networks, precluding meaningful statistical analysis at the level of individual behaviours; (2) specific interaction types were strongly confounded with taxonomy. For example, 83.1% (74/89 networks) of grooming networks were from primates, 100% (18/18 networks) of non-physical social contact networks were from *Argya squamiceps* (Arabian babbler), and 56.6% (56/99 networks) of dominance networks were from a single cichlid fish species (*Astatotilapia burtoni*), and several interaction types (avoidance, foraging, non-physical social interaction) were represented by only one species. By grouping behaviours into broader cost categories based on shared functional properties, we increased statistical power whilst avoiding misleading associations between social structure and taxonomy that would arise from treating each interaction type as a separate predictor. Interaction definitions were verified against the original source for every species in the ASNR to justify their classification as high- or low-cost.

#### S.4.1 High-cost behaviours

Intimate or resource-expensive behaviours requiring sustained attention, active reciprocity, significant time allocation, and often carry elevated levels of risk through aggression, injury or pathogen transmission (Collier et al., 2022; Freeberg et al., 2012; Rocha et al., 2021). These behaviours reflect active social investment rather than passive co-occurrence, and correspond to social support behaviours in the ARF, wherein individuals invest in strong, stable relationships with specific partners to navigate competitive or risky social situations (De Moor & Brent, 2025), including:

##### S.4.1.1 Grooming

Active removal of ectoparasites, dirt, or parasites from a partner's fur or feathers through manipulation with hands, mouth, or beak (Veà et al., 1999). Grooming requires sustained, uninterrupted attention and time that cannot be simultaneously allocated to foraging or vigilance (Dunbar, 1991). The act of giving grooming is energetically demanding (Fürtbauer et al., 2024) and carries multiple costs including: (1) time, energy, and cognitive investment, (2) reduced vigilance against predators, (3) risk of aggression from the recipient or third parties, (4) exposure to pathogens through contact with ectoparasites or open wounds, and (5) ingestion of hair or feather material (Christensen, Bracken, O’Riain, et al., 2024; Veà et al., 1999). Grooming also functions primarily in social bonding, coalition formation, and relationship maintenance rather than purely hygienic purposes (Dunbar, 1991; Schino, 2007; Veà et al., 1999), making it a marker of selective social investment. Evidence linking grooming effort to energetic state comes from chacma baboons (*Papio ursinus*), where the effect of physical proximity on giving grooming was moderated by circulating triiodothyronine (fT3; a physiological marker of energy availability) such that individuals only increased grooming effort in response to social opportunities when energy availability was high, confirming an energetic cost (Fürtbauer et al., 2024).

##### S.4.1.2 Physical Contact (excluding C*amponotus fellah*)

Active body-to-body contact behaviours including embraces, play-fighting, physical play, and tactile interaction (Dragić et al., 2021; Gazda et al., 2015; Griffin & Nunn, 2012; Levin et al., 2016; Rimbach et al., 2015). High-cost physical contact involves repeated, directed interactions with specific partners. For example, in Arabian babblers (*Argya squamiceps*), physical contact networks comprised play-fights, tug-of-war, and displacements accompanied by play signals such as crouching, rolling over, stick elevation, play bows, eye contact, and freezing (Dragić et al., 2021). Similarly, in barn swallows (*Hirundo rustica*), physical contact interactions (≤0.1 m) were associated with elevated stress-induced corticosterone levels and gut microbial transmission, both indicators of physiologically costly active social exchange, and showed distinct functional patterns from passive spatial proximity networks (0.1-5m; Levin et al., 2016). In brown spider monkeys (*Ateles hybridus*), physical contact events included grooming, mating, embracing, and physical play; all behaviours requiring sustained time investment and selective partner choice independent of spatial proximity (Rimbach et al., 2015b).

##### S.4.1.3 Dominance

Agonistic and competitive interactions, ranging from ritualised displays and vocalisations to physical contests such as biting, lunging, displacements, slaps and clashing, whereby one individual establishes priority of access to resources or space through the clear subordination or retreat of another (Balasubramaniam et al., 2018; Fedurek et al., 2022; Maguire et al., 2021; Pereira et al., 2020; Takahata, 1991). Dominance interactions are energetically expensive and carry substantial injury risk, particularly in species with steep dominance hierarchies where contests involve direct physical combat (Sapolsky, 2005). For example, in Burton's mouthbrooder cichlids (*Astatotilapia burtoni*), dominance interactions included aggressive displays (chasing, border conflicts, lateral display) and courtship behaviours (leading, quivering) that require physiological arousal and metabolic investment, as dominant males maintain bright coloration and territories at high energetic cost (Maguire et al., 2021). In Arabian babblers, dominance involved ‘aggressive and ritualised chases’ directed at lower-ranked individuals (Dragić et al., 2021). In rhesus macaques (*Macaca mulatta*), aggression ranged from mild displays (open-mouth stare, brow flash, ear flap) to high-severity physical contact (wrestle, pin, bite; Balasubramaniam et al., 2018). In American bison (*Bison bison*) and domestic cattle (*Bos taurus*), dominance relationships were ascertained from direct physical contests requiring significant metabolic investment and carrying high risk of injury (Lott, 1979; Schein & Fohrman, 1955). Even in the absence of physical contact, competitive displacements over food (as in Japanese macaques, *Macaca fuscata*;Takahata, 1991) impose opportunity costs through lost feeding time and elevated stress in subordinates who must then ‘work harder’ to get food (Sapolsky, 2005).

##### S.4.1.4 Food Sharing

Active transfer of food (allofeeding) or regurgitated blood between individuals (Carter & Wilkinson, 2013; Dragić et al., 2021). In vampire bats (*Desmodus rotundus*), food sharing involves regurgitation of blood to feed hungry roost-mates. It is a ‘life-or-death donation’ where the cost of sharing is only balanced if the partner reciprocates in the future, requiring high-quality, long-term social bonds maintained through complex mechanisms of reciprocity rather than kinship or harassment (Carter & Wilkinson, 2013). In Arabian babblers, allofeeding (one individual feeding another) functions both as parental care and as a dominance display (competitive altruism), carrying both the energy cost of the donated food and the social risk of the display, as individuals use the act of feeding others to establish dominance and gain social prestige within the group (Dragić et al., 2021).

##### S.4.1.5 Mating

Sexual interactions including courtship, copulation, and mating-related behaviours. we combined fluid-exchange mating (n = 42 networks) and non-fluid-exchange mating (n = 1 network) into a single ‘Mating (FE/NFE)’ category because both involve time-intensive, competitive interactions governed by intra-sexual competition and inter-sexual choice (McDonald et al., 2017). Fluid-exchange mating represents peak social investment due to: (1) direct exchange of biological material carrying the highest pathogen transmission risk (Collier et al., 2022), (2) intense pre-copulatory competition (e.g., aggressive, young males in red junglefowl (*Gallus gallus*); McDonald et al., 2017), (3) post-copulatory costs such as sperm competition and parental investment (e.g., crickets (*Gryllus campestris*); Fisher et al., 2016), and (4) social exclusion of low-ranking individuals mediated by dominance (e.g., mandrills (*Mandrillus sphinx*); (Wickings et al., 1993)). Non-fluid-exchange mating (e.g., amplexus in poison dart frogs (*Dendrobates pumilio*) also involves substantial investment: males compete intensely for mating opportunities, with contact events lasting minutes leaving individuals vulnerable to predation (Arak, 1988; Pröhl & Hodl, 1999).

##### S.4.1.6 Trophallaxis (1 species: *Camponotus pennsylvanicus*)

Oral food transfer in social insects, defined as ants engaging in mandible-to-mandible contact for >1 second (Quevillon et al., 2015). Trophallaxis, a form of reciprocal food sharing, involves the voluntary transfer of specialised ‘social fluid’ containing vital nutrients, energetically expensive proteins, immune defence components, and key developmental regulators like juvenile hormone (LeBoeuf, 2017).

##### S.4.1.7 Non-Physical Social Interaction: Scrounging (1 species: *Argya squamiceps*)

Competitive foraging tactics including direct theft (kleptoparasitism), joining food patches discovered by others, and taking over food patches discovered by others (Dragić et al., 2021; Keynan et al., 2015). All three scrounging tactics involve: (1) active exploitation of another individual's foraging effort, (2) competition over limited resources (food); and (3) risk of aggression from producers, particularly in species with clear dominance hierarchies such as *Argya squamiceps* (Dragić et al., 2021).

#### S.4.2 Low-cost behaviours

Passive or opportunistic associations requiring minimal active social effort, carrying lower pathogen transmission risk, and often arising from shared interest in a resource or location rather than selective partner choice (Collier et al., 2022; Freeberg et al., 2012; Rocha et al., 2021). These behaviours correspond to social tolerance behaviours in the ARF, wherein individuals benefit from broad integration into their social network without requiring differentiated bonds with specific partners. Low-cost behaviours include:

##### S.4.2.1 Spatial Proximity

Co-occurrence within a defined spatial threshold (e.g., <3 body lengths, within 1–5 m, within 10 m, nearest neighbour). Proximity can arise passively from shared interest in a resource (e.g., foraging patch, water source, basking site) or habitat feature (e.g., shelter, territory boundary) and does not necessarily require active social investment. For example, in barn swallows, proximity at 0.1–5 m reflected the visual signalling range but showed no evidence of physiological costs or time-budget constraints, unlike contact interactions at ≤0.1 m (Levin et al., 2016). In baboons (*Papio cynocephalus*), spatial proximity networks were constructed from nearest-neighbour data during focal sampling (Franz et al., 2015), capturing passive co-occurrence rather than active social investment. Proximity thresholds varied by species and study design (e.g., <1 m in chimpanzees, <10 m in baboons, <2 body lengths in sticklebacks) but consistently represented spatial association rather than sustained interaction.

##### S.4.2.2 Group Membership

Co-occurrence in the same social group, flock, school, or aggregation, typically quantified using the “gambit-of-the-group” approach where all individuals observed together within a defined spatial radius are assumed to be associated (Atton et al., 2014). For example, in golden-crowned sparrows (*Zonotrichia atricapilla*), flocks were defined as individuals within a 5m radius, and association strength was calculated using the Simple Ratio Index, which ranges from 0 (never seen together) to 1 (always seen together; Shizuka et al., 2014). Group membership is functionally similar to spatial proximity for this study, but used when researchers were unable to observe every dyadic interaction within a group.

##### S.4.2.3 Physical Contact (*Camponotus fellah)*

Although labelled as ‘physical contact’ in the ASNR, these networks represent low-cost spatial associations within ant nests based on two main lines of evidence: (1) interaction patterns were fully explained by spatial fidelity (the specific nest chambers occupied by an ant) rather than active partner choice. Mersch et al., 2013 demonstrated that the observed interaction frequencies were primarily a byproduct of age-induced changes in spatial location and did not significantly differ from a model of random encounters based on spatial overlap; and (2) interaction rates were extremely high (>1500 interactions per ant per day; Mersch et al., 2013), inconsistent with time-intensive behaviours (e.g., grooming which can occupy up to 20% of the total day (Dunbar, 1991). This contrasts with active physical contact behaviours (social play, petting, embracing) in other species, justifying their separate classification.

##### S.4.2.4 Foraging (1 species: *Branta leucopsis*)

Animals grazing on the same patch during a sampling period, assumed to be associating via the gambit-of-the-group (Kurvers et al., 2013). These networks represent passive association at a shared resource and are primarily mediated by passive factors such as early-life familiarity and kinship rather than active social investment (Kurvers et al., 2013).

### S.5 Definitions of interaction types

***Table S7.*** *Unique definitions of each interaction type from the original study publications. Each row represents a distinct definition, with the corresponding species. Multiple species may share the same definition when networks were drawn from meta-analyses using standardised protocols (e.g., Griffin & Nunn, 2012). This table illustrates the substantial heterogeneity in how interaction types are defined across studies, which complicates cross-study comparisons and meta-analyses. For example, ‘spatial proximity’ encompasses definitions ranging from ‘within 30cm’ (Sarcophilus harrisii) to ‘proximity within 10m’ (Pan troglodytes), while ‘grooming’ definitions vary from observing any grooming bout (Macaca fascicularis) to bouts lasting >5 seconds (Helogale parvula). Similarly, ‘dominance’ interactions are defined in 16 different ways, ranging from ritualised chases without physical contact (Argya squamiceps) to severe physical aggression involving bites and wrestling (Macaca mulatta). Original citations for individual studies are available via the ASNR (Sah et al., 2019).*

| Interaction type | Definition | Species (with original publications) |
| --- | --- | --- |
| **Avoidance** | One individual retreats from its location at the sight of another individual approaching. | *Mandrillus sphinx* (Pereira et al., 2020) |
| **Dominance** | Aggressive behavioural displays including chasing, border conflicts, lateral display and courtship behaviours including leading and quivering | *Astatotilapia burtoni* (Maguire et al., 2021) |
| | Brief aggressive and ritualised chases, usually towards a lower ranked individual. | *Argya squamiceps* (Dragić et al., 2021) |
| | Dominance interaction recorded based on agonistic behaviour until each bird has established its dominance and/or subordination. | *Gallus domesticus* (Guhl, 1968) |
| | Based on intentional aggressive behaviour during novel group formation | *Myiopsitta monachus* (Hobson & DeDeo, 2015) |
| | Only those aggressive interactions were analysed that led to an outcome in which the loser and the winner could be categorized unambiguously | *Bison bison* (Lott, 1979) |
| | The dominance relationship was ascertained from direct physical contests. | *Bos taurus* (Schein & Fohrman, 1955) |
| | Indicators of dominance as well as subordination was included. If a series of interactions occurred during a particular event, the winners/losers were determined only on conclusion of the event, when individuals or groups moved apart. | *Elephas maximus* (de Silva et al., 2016) |
| | The dominance relations between females were determined based on approach-retreat episodes around the food. The dominance rank order was arranged based on these dyadic relations. | *Macaca fuscata* (Takahata, 1991) |
| | Based on approach retreat episodes around food and dyadic relations | *Macaca fuscata fuscata* (Takahata, 1991) |

| | | |
|---|---|---|
| | Aggression was categorised according to severity (open mouth stare, brow flash, ear flap, threat and follow, wrestle, chase, pin or bite) | *Macaca mulatta* (Balasubramaniam et al., 2018) |
| | Aggressive behaviour i.e. bite, charge, chase, displace, grab, lunge, slap | *Macaca sylvanus* (Fedurek et al., 2022) |
| | One individual directly attacks another by chasing it, lunging at it, striking it, biting it, or aggressively grabbing it. This interaction is normally accompanied by screams and flight from the receptor. | *Mandrillus sphinx* (Pereira et al., 2020) |
| | Dominance status determined by Elo rating based on winner of a competitive interaction and intensity of interaction | *Mirounga angustirostris* (Casey et al., 2015) |
| | Fighting | *Mus musculus* (So et al., 2015) |
| | Social status was determined by assembling a win-loss matrix based on the outcome of agonistic interactions. The winner of a dominance fight, involving a series of butts and clashes, was recorded as winning one interaction. | *Ovis canadensis* (Hass, 1991) |
| | Physical contact aggression | *Papio anubis* (Pritchard et al., 2023) |
| **Food sharing** | Allofeeding — act of an individual feeding another individual within the group. Can be an act of parental care or a dominance display | *Argya squamiceps* (Dragić et al., 2021) |
| | Food sharing events were defined as periods where food could be passed that lasted at least 5s and were separated by more than 5s | *Desmodus rotundus* (Carter & Wilkinson, 2013) |
| **Foraging** | Animals grazing on the same patch during a sampling period were assumed to be associating (gambit of the group) | *Branta leucopsis* (Kurvers et al., 2013) |
| **Grooming** | Allopreening — an individual cleaning and grooming other members of the group | *Argya squamiceps* (Dragić et al., 2021) |
| **Grooming** | Based on observation of grooming interaction | *Alouatta guariba* (Griffin & Nunn, 2012); *Ateles geoffroyi* (Griffin & Nunn, 2012); *Cercopithecus campbelli* (Griffin & Nunn, 2012); *Colobus guereza* (Griffin & Nunn, 2012); *Erythrocebus patas* (Griffin & Nunn, 2012); *Macaca arctoides* (Griffin & Nunn, 2012); *Macaca assamensis* (Griffin & Nunn, 2012); *Macaca fuscata* (Griffin & Nunn, 2012); *Macaca mulatta* (Griffin & Nunn, 2012); *Macaca radiata* (Griffin & Nunn, 2012); *Pan paniscus* (Griffin & Nunn, 2012); *Pan troglodytes* (Griffin & Nunn, 2012); *Papio papio* (Griffin & Nunn, 2012); *Saguinus fuscicollis* (Griffin & Nunn, 2012); *Saguinus mystax* (Griffin & Nunn, 2012); *Sapajus apella* (Griffin & Nunn, 2012) |
| **Grooming** | All observed grooming bouts lasting longer than 5 s that occurred between individuals aged 12 months and older | *Helogale parvula* (Kern & Radford, 2021) |
| | Observations on dominance/submission, individual activity, non-contact friendly behaviour, and aggression were performed | *Macaca arctoides* (Puga-Gonzalez et al., 2018) |
| | Observation of grooming bouts | *Macaca fascicularis* (Puga-Gonzalez et al., 2018) |

| | | |
|---|---|---|
| | Grooming defined as a monkey picks through and/or slowly brushes aside the fur of another individual with one or both hands | *Macaca fuscata* (Puga-Gonzalez et al., 2018) |
| | Intergroup encounter occurred when two groups approached and members of the study group were regarded to have recognized the other group | *Macaca fuscata* (Puga-Gonzalez et al., 2018) |
| | Observations of bouts of grooming and agonistic behaviour | *Macaca fuscata* (Puga-Gonzalez et al., 2018) |
| | Edge defined based on who was grooming whom | *Macaca mulatta* (Massen & Sterck, 2013) |
| | Grooming was defined as an animal cleaning or manipulating the fur of another individual | *Macaca mulatta* (Balasubramaniam et al., 2018) |
| | Observation of allo-grooming | *Macaca mulatta* (Puga-Gonzalez et al., 2018) |
| | Direct observation of grooming groups and solitary animals | *Macaca radiata* (Puga-Gonzalez et al., 2018) |
| | Grooming behaviour (physical contact) | *Macaca sylvanus* (Fedurek et al., 2022); *Pan troglodytes* (Rawlings et al., 2023); *Papio anubis* (Pritchard et al., 2023); *Papio ursinus* (Roatti et al., 2023); *Saguinus oedipus* (Díaz et al., 2023) |
| | Observed allogrooming and agonistic behaviours (threatening face or growl, charge, avoidance, attack, chase, and aggressive slap, grab, or bite) | *Macaca sylvanus* (Puga-Gonzalez et al., 2018) |
| | Measured number of body contacts between individuals (social grooming or contact sitting) | *Macaca tonkeana* (Puga-Gonzalez et al., 2018) |
| | One individual uses its own hands or mouth to manipulate the fur of another individual. | *Mandrillus sphinx* (Pereira et al., 2020) |
| | Each instance where a subject manipulates the receiver’s body surface and hair with its fingers or lips. | *Pan paniscus* (Torfs et al., 2023) |
| | Number of grooming events between the members of each dyad within a given time frame | *Papio cynocephalus* (Franz et al., 2015) |
| **Group membership** | A pair of individuals were classed as shoaling if they were within four body lengths of one another from head to head. Gambit of the group approach was then used to assume that a string of fish connected by less than two body lengths were all assumed to be associating with one another. | *Gasterosteus aculeatus* (Atton et al., 2014) |
| | A flock was defined as a group of birds within an approximately 5-metre radius. Social networks of flock co-membership were constructed where nodes represent individual birds and edges represent the simple ratio association index | *Zonotrichia atricapilla* (Arnberg et al., 2015) |
| | Flocks were defined as a group of individuals found within a single 5 m radius. For each season, Simple Ratio association index was calculated for each pair of individuals, which ranged from 0 for pairs never seen in the same flock and 1 for pairs always seen in the same flock. | *Zonotrichia atricapilla* (Shizuka et al., 2014) |
| | Flock membership was identified based on frequent interactions between flocks and large gaps between flocks. Association strength of each dyad was calculated using the simple ratio index. | Mixed species (Farine & Milburn, 2013) |
| | Association patterns were recorded based on the co-occurrence of each pair of individuals, during the period for which they were concurrently present in the clan. | *Crocuta crocuta* (Holekamp et al., 2012) |

| | | |
|---|---|---|
| | A group was defined as a set of one or more individuals that is spatially cohesive and distinct from other groups at the time of observation. Edges were constructed based on half-weight index (HWI). | *Equus grevyi* (Sundaresan et al., 2007) |
| **Mating (FE/NFE)** | Body to body contact, no fluid exchange (non-fluid exchange mating) | *Dendrobates pumilio* (Pröhl & Hödl, 1999); *Epidalea calamita* (Arak, 1988); *Sepia apama* (Naud et al., 2004) |
| | Fluid exchange occurs (fluid-exchange mating) | *Serracutisoma proximum* (Muniz et al., 2015); *Gallinago media* (Fiske & Kålås, 1995); *Gallus gallus* (McDonald et al., 2017); *Molothrus ater* (Yokel, 1986); *Aquarius remigis* (Montiglio et al., 2016); *Gryllus campestris* (Fisher et al., 2016); *Gryllus campestris* (Rost & Honegger, 1987); *Laupala cerasina* (Turnell & Shaw, 2015); *Rhynchophorus ferrugineus* (Inghilesi et al., 2015); *Alouatta caraya* (Oklander et al., 2014); *Canis familiaris* (Cafazzo et al., 2014); *Canis familiaris* (Pal, 2011); *Cryptoprocta ferox* (Hawkins & Racey, 2009); *Dipodomys spectabilis* (Randall, 1991); *Lemur catta* (Pereira & Weiss, 1991); *Macaca fascicularis* (Overduin-de Vries et al., 2013); *Mandrillus sphinx* (Wickings et al., 1993); *Saimiri oerstedii* (Boinski, 1987); *Ursus americanus* (Schenk & Kovacs, 1995); *Agkistrodon contortrix* (Levine et al., 2015) |
| **Non-physical social interaction** | Scrounging — direct theft, joining food patches discovered by others, taking over food patches discovered by others | *Argya squamiceps* (Dragić et al., 2021) |
| **Overall mix** | Recorded all social interactions, including grooming, body contact, approaches into and departures from a distance of 1.5 m to other individuals and vice versa, and agonistic interactions | *Macaca assamensis* (Puga-Gonzalez et al., 2018) |
| | Based on observations of social interactions including grooming, play behaviour and agonistic behaviour | *Trachypithecus johnii* (Griffin & Nunn, 2012) |
| | The overall network does not take behaviour into account but is built from all of the sightings of two dolphins being observed together. | *Tursiops truncatus* (Gazda et al., 2015) |
| **Physical contact** | Physical contact between any body parts of two spiders, when the colony is not active | *Stegodyphus dumicola* (Hunt et al., 2018) |
| | Play-fights, tug-of-war and displacements. Several play signals like crouching, rolling over, elevation of sticks, play bow, eye contact, freezing | *Argya squamiceps* (Dragić et al., 2021) |
| | Interaction 0.1 m and closer | *Hirundo rustica* (Levin et al., 2016) |
| | A pair of ants was considered to interact when the front end of one ant was located within the trapezoidal shape representing the other ant. | *Camponotus fellah* (Mersch et al., 2013) |
| | Physical contact event between the two individuals (e.g. grooming, mating and embracing) | *Ateles hybridus* (Rimbach et al., 2015) |
| | Edge defined based on individuals sitting in contact with each other. | *Macaca mulatta* (Massen & Sterck, 2013); *Macaca tonkeana* (Griffin & Nunn, 2012) |
| | Huddling was defined as the occurrence of all forms of body-contact that did not involve a social behavioural interaction | *Macaca mulatta* (Balasubramaniam et al., 2018) |

| | | |
|---|---|---|
| | Interactions characterized by repeated incidents of body contact such as rubbing and petting with no consistent direction of movement. | *Tursiops truncatus* (Gazda et al., 2015) |
| **Social projection bipartite** | A machine learning algorithm was applied to identify clusters of detections on feeders. Next, the network was generated based on patterns of co-occurrence by individuals in the same feeding events. Associations between birds were defined using the simple ratio index. | *Haemorhous mexicanus* (Adelman et al., 2015) |
| | A network edge was drawn between individuals that used the same nest chambers either for roosting or nest-building at any given time within a series of observations at the same colony in the same year, either together in the nest chamber at the same time or at different times. | *Philetairus socius* (van Dijk et al., 2014) |
| | An edge was inserted into the network whenever two voles were caught in at least one common trap over the primary trapping sessions being considered | *Microtus agrestis (Lopes et al., 2016)* |
| | Information on identity of animal entering or exiting, nest box number, and timestamp were collected | *Mus musculus domesticus (Lopes et al., 2016)* |
| | Roost network was first constructed as a two-mode network that consisted of bats and roosts. Single-mode projection of the bat nodes was used to assess colony social structure. | *Myotis sodalis* (Silvis et al., 2014) |
| | Belowground associations determined using PIT tags and aboveground associations determined by observation | *Otospermophilus beecheyi* (Smith et al., 2018) |
| | The proximity loggers recorded the identity of interacting individuals (based on a threshold proximity set to detect den-sharing events) and the time and length of those interactions. From these data, den-sharing was recorded as a binary variable with “1” representing an instance of day-time den-sharing and “0” representing the use of separate dens for every pairwise combination of individuals on each of the 223 days of data collection. | *Trichosurus cunninghami (Banks et al., 2012)* |
| | A bipartite network was first constructed based on burrow use — an edge connecting a tortoise node to a burrow node indicated burrow use by the individual. Social networks of desert tortoises were then constructed by projecting the bipartite network into a single-mode projection of tortoise nodes. | *Gopherus agassizii* (Sah et al., 2016) |
| **Spatial proximity** | Fish were deemed to be shoaling if they were within 2 body lengths of each other. | *Gasterosteus aculeatus* (Webster et al., 2013) |
| | 2 individuals were within one body length of one another | *Gasterosteus aculeatus* (Neumann & Bell, 2023) |
| | A contact phase between two individuals was one or more consecutive observations in which they were recorded as being within four body lengths of one another. | *Poecilia reticulata* (Hasenjager & Dugatkin, 2016) |
| | Non-contact interaction. Individuals that are foraging within 1 m distance for more than 10 seconds of each other | *Argya squamiceps* (Dragić et al., 2021) |
| | Proximities between 0.1 and 5 m | *Hirundo rustica* (Levin et al., 2016) |
| | Social partners were defined as any beetle within 3 cm (i.e., approximately 2 body lengths) of the focal beetle. | *Bolitotherus cornutus* (Formica et al., 2017) |

| | | |
|---|---|---|
| | Spatial proximity less than 5 m | *Brachyteles arachnoides* (Griffin & Nunn, 2012) |
| | Spatial overlap | *Ctenomys opimus* (O’Brien et al., 2021) |
| | Intergroup encounter occurred when two groups approached and members of the study group were regarded to have recognized the other group | *Macaca fuscata* (Puga-Gonzalez et al., 2018) |
| | Two individuals were assumed to be associating if they occurred within 120 cm of another at set 15-min intervals in the enclosure. | *Macropus giganteus* (Grant, 1973) |
| | One individual is observed within arm’s reach of the focal individual when the focal individual is feeding or foraging. | *Mandrillus sphinx* (Pereira et al., 2020) |
| | Individuals surfacing synchronously or successively within one body length | *Orcinus orca* (Weiss et al., 2020) |
| | Recorded social interactions between individuals | *Orcinus orca* (Guimarães Jr et al., 2007) |
| | Belowground associations determined using PIT tags and aboveground associations determined by observation | *Otospermophilus beecheyi* (Smith et al., 2018) |
| | Proximity of 1–1.5 m for longer than 1 s | *Ovis aries* (Morris et al., 2023) |
| | Proximity within 10 m | *Pan troglodytes* (Rawlings et al., 2023); *Papio ursinus* (Roatti et al., 2023) |
| | Proximity within 1 m | *Pan troglodytes* (Rawlings et al., 2023) |
| | 1: Direct neighbour, 2: 2nd tier neighbour, 3: 3rd tier | *Panthera leo* (Craft et al., 2009) |
| | Male coalitions that were resident in multiple prides | *Panthera leo* (Craft, 2010) |
| | Males resident in a non-natal pride | *Panthera leo* (Craft, 2010) |
| | Pride interaction frequencies | *Panthera leo* (Craft, 2010) |
| | Close spatial proximity of a 2 m radius | *Papio anubis* (Pritchard et al., 2023) |
| | Spatial proximity of a 5 m radius | *Papio anubis* (Pritchard et al., 2023) |
| | These networks were constructed based on nearest neighbour data collected during focal sampling. | *Papio cynocephalus* (Franz et al., 2015) |
| | Close proximity (within 1–1.5 m). Any contacts <1 s in duration were excluded. | *Procyon lotor* (Reynolds et al., 2015) |
| | Proximity of 30 cm or less | *Sarcophilus harrisii* (Hamilton et al., 2020) |
| | All dolphins sighted within a school were considered associated (schools were defined as dolphins with relatively close spatial cohesion and involved in similar behavioural activities) | *Sousa sahulensis* (Hunt et al., 2019) |
| | All members of a school were assumed associated. Half-weight index (HWI) was used to quantify the frequency of association among individuals. | *Tursiops truncatus* (Lusseau et al., 2003) |
| | Interactions characterised by prey capture or persistent incidents of prey searching as indicated by long dives or specialized feeding behaviours with direction shifts between surfacings. | *Tursiops truncatus* (Gazda et al., 2015) |
| | Interactions characterised by spatial progress that is largely regular in terms of speed and consistent in terms of direction. | *Tursiops truncatus* (Gazda et al., 2015) |
| | Calculated associations between pairs of individuals as proportion of times they were seen together | *Zalophus californianus* (Schakner et al., 2017) |
| | Spatial proximity of 50 m and temporal proximity of 5 days | *Thamnophis butleri* (Skinner et al., 2023) |
| | Two lizards were assumed to have made a social contact if they were within 2 m of each other at any of the synchronized 10 min GPS locations. | *Tiliqua rugosa* (Bull et al., 2012) |
| **Trophallaxis** | A trophallaxis event was recorded when ants engaged in mandible-to-mandible contact for greater than 1 s | *Camponotus pennsylvanicus* (Quevillon et al., 2015) |

#### S.6 Social quality measures: Correlation and PCA

To identify non-redundant metrics of social quality, we examined correlations among six measures (CV, Gini coefficient, Shannon Entropy, Top 1 Partner Proportion (TPP1), Top 2 Partner Proportion (TPP2), and Top 3 Partner Proportion (TPP3)) (Fig. S2; Table S8) and conducted principal components analysis (PCA). The coefficient of variation (CV) and Gini coefficient were extremely highly correlated ($r = 0.979$), indicating they capture the same underlying property of partner selectivity. We selected CV as it has been more widely used throughout the animal social network literature. Shannon entropy was excluded due to substantial redundancy: it was nearly perfectly inversely correlated with all three top partner proportion metrics ($r$ = -0.983 to -0.993), representing the inverse of the same dimension of social investment. The three top partner proportion metrics (TPP1, TPP2, TPP3) were nearly perfectly intercorrelated ($r > 0.983$), supporting our use of TPP3 as a representative measure.

PCA confirmed that CV and TPP3 capture two relatively independent axes of social quality, with PC1 and PC2 explaining 98.9% of total variance (PC1: 67.9%; PC2: 31.0% respectively; Table S9; Table S10), with CV primarily loading on PC2 (loading = -0.694) and TPP3 primarily loading on PC1 (loading = 0.490), justifying the use of both metrics as complementary but independent measures of social strategy in separate models.

***Table S8.*** *Correlation matrix for six candidate social quality measures. Pearson correlations among network-level means of six candidate social quality measures (n = 661 networks). Measures: Coefficient of Variation (CV) and Gini coefficient quantify heterogeneity of social investment across partners; Shannon diversity index and Top Partner Proportion (TPP1, TPP2, TPP3) quantify concentration of investment on the top 1, 2, or 3 partners, respectively. Key findings: Two distinct correlation clusters: (1) CV and Gini are extremely highly correlated (r = 0.979), indicating measurement redundancy; (2) Shannon and TPP measures are very highly intercorrelated (r = −0.98 to −0.99), also indicating redundancy within this cluster. Weak cross-cluster correlations between the CV/Gini and TPP metrics (r = −0.16 to −0.36) suggest the two clusters capture partially distinct dimensions of social quality.*

| | Mean CV | Mean Gini | Mean Shannon | Mean TPP1 | Mean TPP2 | Mean TPP3 |
|---|---|---|---|---|---|---|
| **Mean CV** | 1.0000 | 0.9790 | 0.2694 | -0.1559 | -0.2251 | -0.2652 |
| **Mean Gini** | 0.9790 | 1.0000 | 0.3595 | -0.2579 | -0.3215 | -0.3576 |
| **Mean Shannon** | 0.2694 | 0.3595 | 1.0000 | -0.9833 | -0.9930 | -0.9934 |
| **Mean TPP1** | -0.1559 | -0.2579 | -0.9833 | 1.0000 | 0.9923 | 0.9834 |
| **Mean TPP2** | -0.2251 | -0.3215 | -0.9930 | 0.9923 | 1.0000 | 0.9959 |
| **Mean TPP3** | -0.2652 | -0.3576 | -0.9934 | 0.9834 | 0.9959 | 1.0000 |

***Table S9.*** *Principal components analysis (PCA) showing standard deviation, proportion of variance explained, and cumulative variance for each component derived from the six candidate social quality measures. The first two principal components (PC1 and*

*PC2) collectively explain 98.91% of total variance (PC1: 67.90%; PC2: 31.01%), confirming substantial redundancy among the six measures.*

| | PC1 | PC2 | PC3 | PC4 | PC5 | PC6 |
|---|---|---|---|---|---|---|
| **Standard Deviation** | 2.0180 | 1.3642 | 0.1898 | 0.1456 | 0.0713 | 0.0531 |
| **Proportion of Variance** | 0.6790 | 0.3101 | 0.0060 | 0.0035 | 0.0009 | 0.0005 |
| **Cumulative Proportion** | 0.6790 | 0.9891 | 0.9951 | 0.9987 | 0.9995 | 1.0000 |

***Table S10.*** *Principal components analysis (PCA) loadings for social quality measures. Component loadings showing the contribution of each measure to the first six principal components. Larger absolute values indicate stronger contributions. PC1 (67.90% variance) is primarily driven by Shannon diversity and TPP measures (loadings: -0.49 to 0.49). PC2 (31.01% variance) is driven by CV and Gini (loadings: -0.69 and -0.64). Based on these results, CV and TPP3 were selected as complementary, non-redundant measures for subsequent analyses.*

| Variable | PC1 | PC2 | PC3 | PC4 | PC5 | PC6 |
|---|---|---|---|---|---|---|
| **Mean CV** | -0.1574 | -0.6937 | 0.0400 | 0.2546 | 0.6468 | -0.0960 |
| **Mean Gini** | -0.2433 | -0.6361 | 0.1996 | -0.3476 | -0.6119 | 0.0338 |
| **Mean Shannon** | -0.4892 | 0.0368 | -0.7264 | -0.3902 | 0.1540 | 0.2361 |
| **Mean TPP1** | 0.4523 | -0.2858 | -0.5021 | 0.4674 | -0.2901 | 0.3987 |
| **Mean TPP2** | 0.4822 | -0.1538 | -0.3664 | -0.3536 | 0.0111 | -0.6960 |
| **Mean TPP3** | 0.4895 | -0.0870 | 0.2110 | -0.5644 | 0.3150 | 0.5390 |

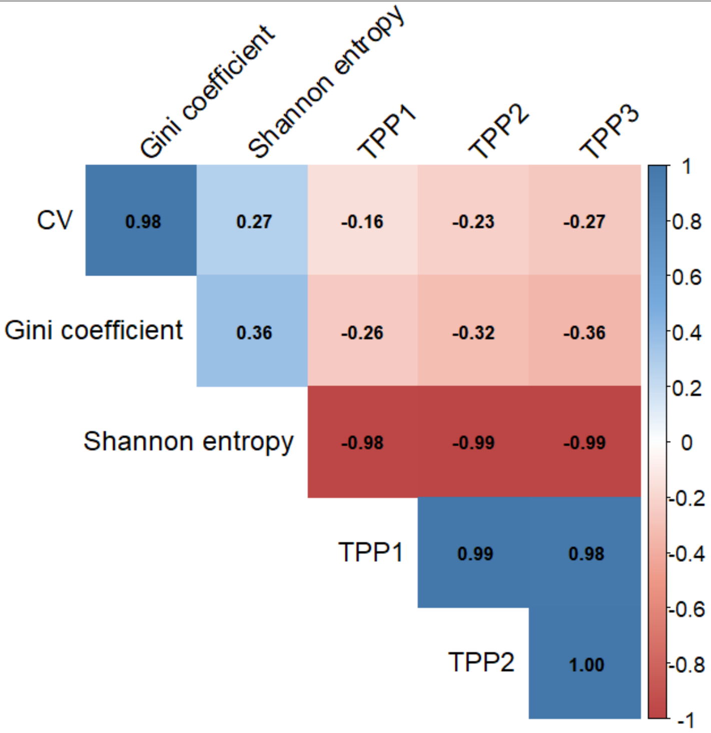


***Figure S2.*** *Pearson correlation coefficients among six candidate measures of social quality. Each measure was averaged across all individuals within each network (n = 661 networks), yielding means for: coefficient of variation of edge weights (CV), Gini coefficient, Shannon entropy, Top 1 Partner Proportion (TPP1), Top 2 Partner Proportion (TPP2), and Top 3 Partner Proportion (TPP3).*

*Correlation coefficients are displayed numerically within each cell and represented by colour intensity, with the colour scale ranging from dark red (strong negative correlation, $r = -1$) through white ($r = 0$) to dark blue (strong positive correlation, $r = 1$).*

### S.7 Grouping of data collection techniques

We grouped the raw data collection techniques into 9 categories to enable comparison of largely similar methods of data collection:

1) Scan/Instantaneous sampling: Periodic snapshots recording behaviour or interactions of all individuals at set intervals (includes "scan_sampling", “scan sampling”, “Scan_sampling”, "instantaneous scan sampling", "instantaneous sampling and focal sampling", “instantaneous sampling”, “survey scan”, “focal sampling and scan sampling”).
2) Focal sampling: Continuous observation of a single individual, recording all behaviours or interactions (includes “focal_sampling”, “focal sampling”, “Focal_sampling”)
3) All-occurrence/event sampling: Recording all instances of specified behaviours whenever they occur (includes “event sampling”, “all_occurrence_sampling”, “visual census”, “visual census (all occurrence sampling)”).
4) Observation: Low-effort, ad-hoc observation (includes "ad-libitum", "encounter observation", and “captive observation”).
5) Logger: Technological/automated data collection (includes "logger", "proximity logger")
6) Capture-mark-recapture (CMR): Mark-recapture-based association data (includes “mark_capture_recapture”, “mark-capture-recapture”, “mark recapture”).
7) Photographic survey: Photographic identification-based association data (includes “Photographic_survey”).
8) Video: (includes “video” and “Video”).
9) Unspecified: Miscellaneous or unspecified methods (includes “mn/unspecified).

### S.8 Distributions of degree, CV and TPP3

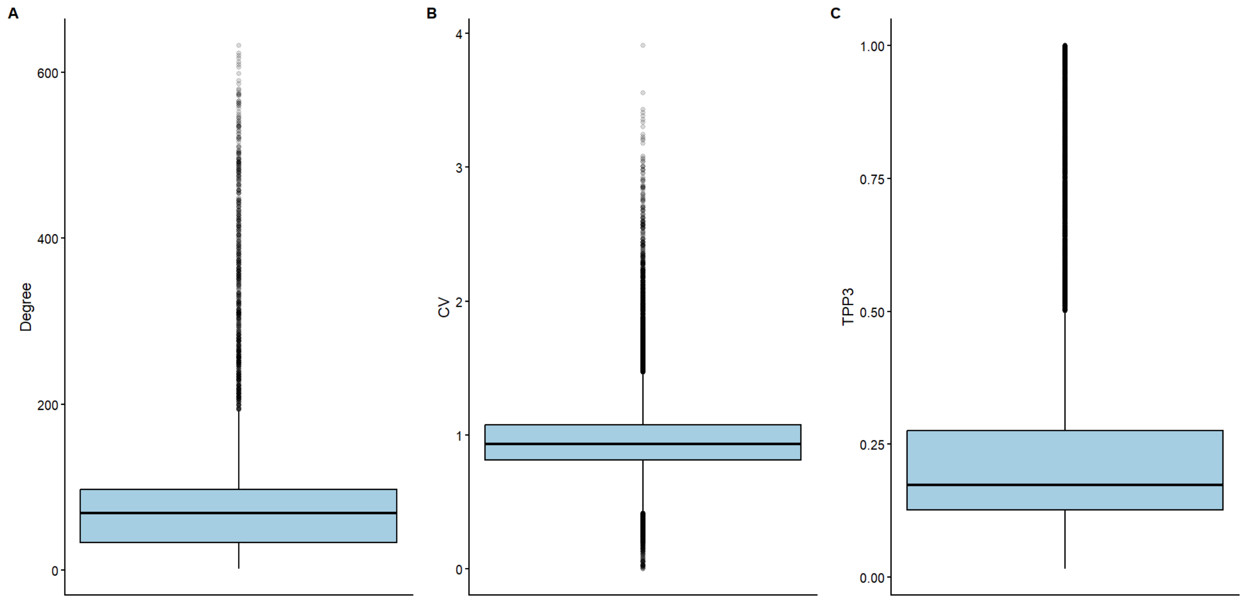


***Figure S3.*** *Distributions of degree, CV and TPP3 across the full dataset. A) Distribution of degree; B) Distribution of CV; C) Distribution of TPP3. Boxes show median and interquartile range (IQR). Degree: median = 69; IQR: 64; range: 2-632. CV: median = 0.929; IQR: 0.268; range: 0-3.91. TPP3: median 0.173, IQR: 0.149; range: 0.016-0.9998.*

***Table S11.*** *Summary statistics for individual values of degree, CV and TPP3 across all networks. N: Number of individuals; SD: Standard deviation; IQR: Interquartile range (75th percentile – 25th percentile). Sample size for TPP3 (n = 32,130) is smaller than degree and CV (n = 33,675) because individual with degree $\leq 3$ were excluded from TPP3 calculations.*

| Variable | N | Mean | SD | Median | IQR | Min | Max |
|---|---|---|---|---|---|---|---|
| **Degree** | 33675 | 70.4 | 56.7 | 69 | 64 | 2 | 632 |
| **CV** | 33675 | 0.940 | 0.321 | 0.929 | 0.268 | 0 | 3.91 |
| **TPP3** | 32130 | 0.258 | 0.218 | 0.173 | 0.149 | 0.016 | 0.99998 |

### S.9 Model 1 - Association strength (Gaussian LMM)

Response variable: Strength (within network centred and scaled)

Family: Gaussian

Sample size: N = 33,675 individuals from 661 networks

Full model specification:

Strength centred scaled ~ Degree centred scaled × Behavioural cost category + (0 | Degree centred scaled | Species)

Random slope effect of species was included. Degree and strength were centred and scaled within networks, which removes between-network variance in the mean, so random intercepts were not fitted.

***Table S12.*** *Fixed effects from Model 1*

| Fixed effects | Estimate | SE | df | t | 95% CI | *P*-value |
|---|---|---|---|---|---|---|
| **Intercept** | 0.000 | 0.012 | 33,620 | 0.00 | -0.023, 0.023 | 1.000 |

| | | | | | | |
|---|---|---|---|---|---|---|
| **Degree (centred, scaled)** | 0.637 | 0.031 | 82.83 | 20.30 | 0.575, 0.700 | < 0.001 |
| **Social cost: Low cost** | 0.000 | 0.013 | 33,620 | 0.00 | -0.025, 0.025 | 1.000 |
| **Degree × Social cost (Low cost)** | -0.018 | 0.038 | 344.6 | -0.48 | -0.092, 0.056 | 0.632 |

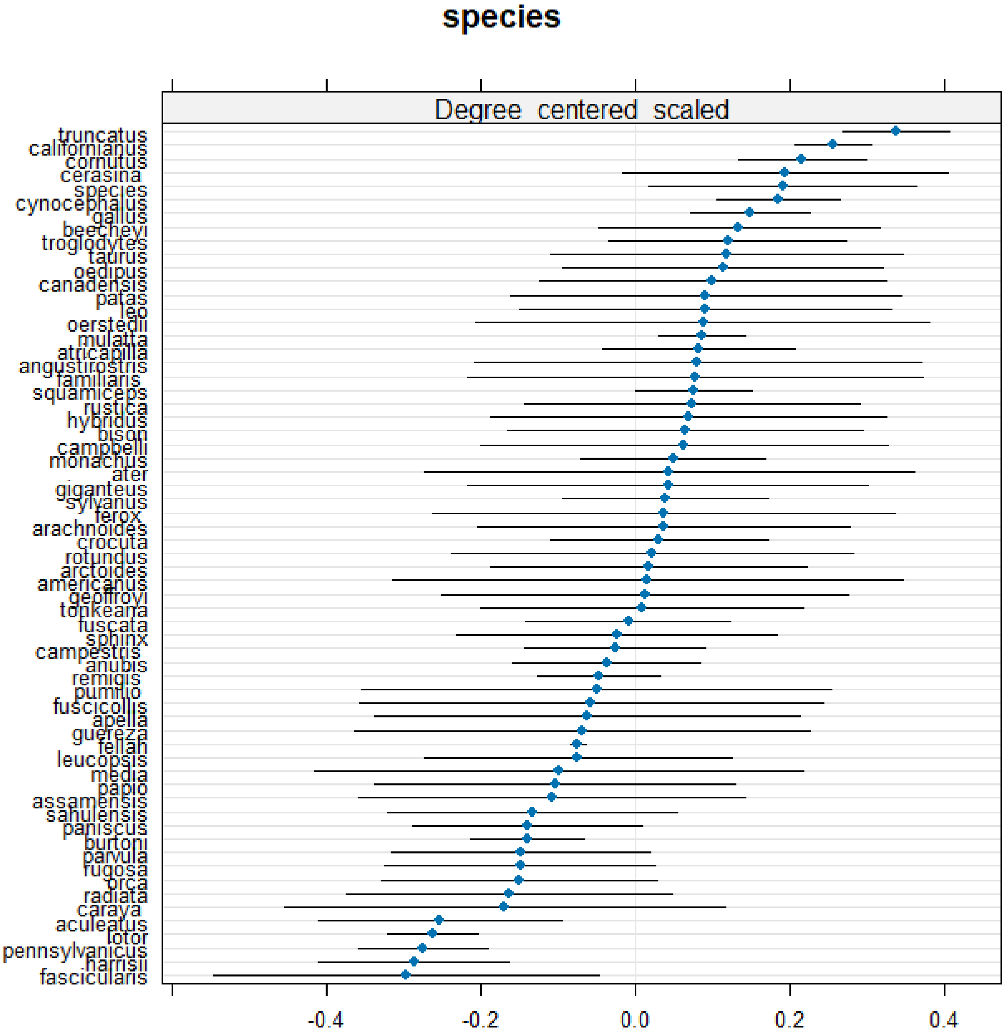


***Figure S4.*** *Species-level random slopes for how within-network centred strength changes across within-network centred degree, estimated for each species. Points represent BLUP estimates and horizontal lines represent approximate 95% confidence intervals (±1.96 SE).*

***Table S13.*** *Random effects from the linear mixed model of strength as a function of degree and behavioural cost category. Variance and standard deviation (SD) are shown for the species-level random slope of degree and for the residual.*

| Group | Variance | SD |
|---|---|---|
| Species (Degree slope) | 0.030 | 0.173 |
| Residual | 0.645 | 0.803 |

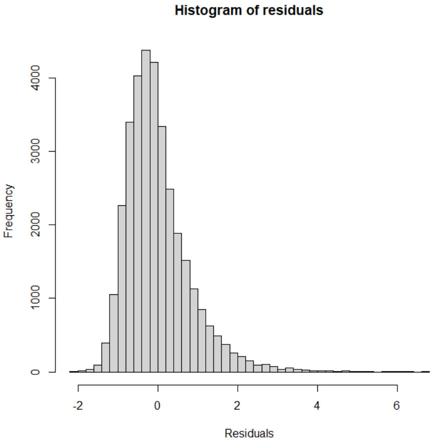


***Figure S5.** Histogram of residuals from Model 1. Residuals showed moderate right skew, driven by a small number of individuals with exceptionally high relationship strength. However, the bulk of residuals were symmetrically distributed around zero.*

### S.10 Model 2 - Binomial GLMM

Response variable: CV binary (individuals with CV > 0 were scored as 1 and individuals with CV = 0 were scored as 0)

Family: Binomial (logit link)

Sample size: N = 33,675 individuals from 661 networks

Full model specification:

CV binary ~ Degree centred scaled × Behavioural cost category +

Degree network mean +

Data collection method (grouped) +

Degree centred scaled × Population type +

(1 | Network ID) +

(Degree centred scaled | Species)

***Table S14.** Variance Inflation Factors (VIFs) for fixed effects predictors in Model 2. VIFs assess multicollinearity among predictor variables. All adjusted VIFs are below our threshold of 5.00.*

| Term | VIF | VIF 95% CI | adj. VIF | Tolerance | Tolerance 95% CI |
| --- | --- | --- | --- | --- | --- |
| Degree centred scaled | 1.89 | [1.86, 1.92] | 1.37 | 0.53 | [0.52, 0.54] |
| Behavioural cost category | 1.08 | [1.07, 1.09] | 1.04 | 0.93 | [0.92, 0.94] |
| Degree network mean | 1.06 | [1.05, 1.07] | 1.03 | 0.95 | [0.93, 0.96] |
| Population type | 2.09 | [2.06, 2.12] | 1.45 | 0.48 | [0.47, 0.49] |
| Data record technique grouped | 1.88 | [1.85, 1.91] | 1.37 | 0.53 | [0.52, 0.54] |

| | | | | | |
|---|---|---|---|---|---|
| Degree centred scaled × Behavioural cost category | 1.28 | [1.26, 1.30] | 1.13 | 0.78 | [0.77, 0.79] |
| Degree centred scaled × Population type | 1.99 | [1.96, 2.02] | 1.41 | 0.50 | [0.49, 0.51] |

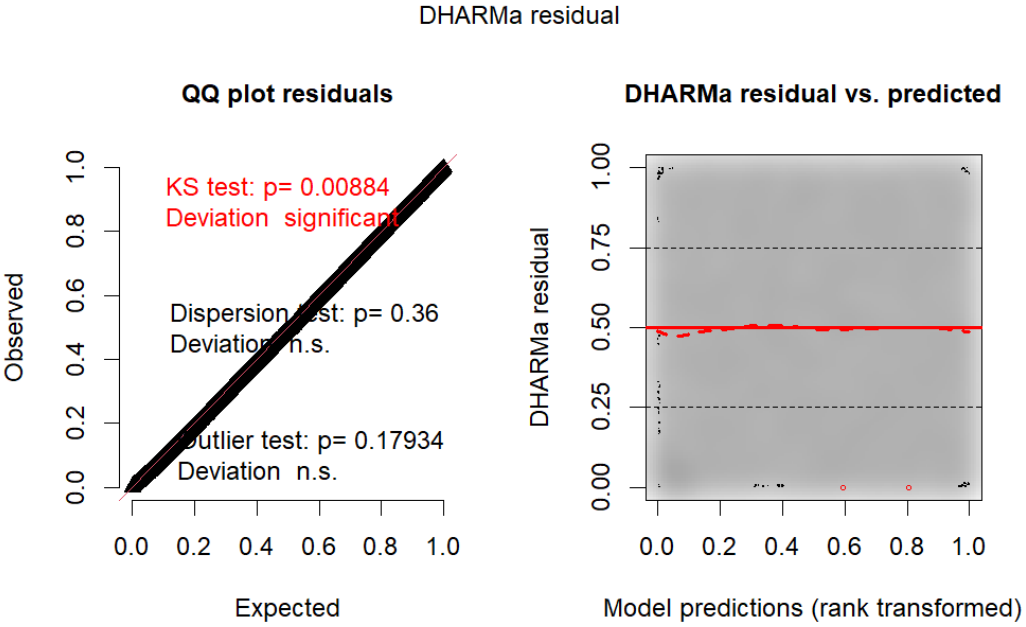



***Figure S6.*** *DHARMa residual diagnostic plots for Model 2. There was no evidence of overdispersion (Dispersion = 1.292, $p = 0.360$) or excess outliers ($p = 0.1793$). There was a significant deviation from uniformity ($p < 0.01$), but this was likely due to the large sample size, with minimal deviation visible in the QQ-plot.*

***Table S15.*** *Complete post-hoc pairwise comparisons for data collection technique from Model 2. Estimated marginal means were calculated for all nine levels of data collection technique using the emmeans package with Tukey adjustment for multiple comparisons. Estimates represent differences in predicted log-odds of exhibiting selectivity ($CV > 0$) between data collection techniques, holding all other predictors at their mean values. OR = odds ratio. Positive estimates indicate the first method is associated with higher probability of selectivity than the second method. 95% confidence intervals (CI) were calculated using Wald approximations on the log-scale and exponentiated onto the odds ratio scale. Comparisons involving ‘Photographic survey’ were excluded due to numerical instability (SE = 74.90) and complete separation, and comparisons involving ‘Unspecified’ were excluded due to lack of informative categorisation and low sample size ($n = 8$ networks). Results are averaged over the levels of behavioural cost category and population type.*

| Contrast | Estimate | SE | z-ratio | OR | 95% CI (OR) | *P*-value |
|---|---|---|---|---|---|---|
| All-occurrence - CMR | 3.666 | 1.68 | 2.178 | 39.12 | [1.46, 1046.47] | 0.4120 |
| All-occurrence - Focal | -1.017 | 1.58 | -0.642 | 0.36 | [0.02, 7.93] | 0.999 |
| All-occurrence - Logger | -0.0006 | 1.99 | 0.000 | 1.00 | [0.02, 49.26] | 1.000 |
| All-occurrence - Observation | 3.982 | 1.81 | 2.199 | 53.58 | [1.54, 1864.91] | 0.406 |
| All-occurrence - Scan | 1.036 | 1.34 | 0.774 | 2.82 | [0.21, 37.46] | 0.998 |
| All-occurrence - Video | -0.263 | 1.81 | -0.145 | 0.77 | [0.02, 26.81] | 1.000 |
| **CMR - Focal** | -4.683 | 1.34 | -3.494 | 0.009 | [0.001, 0.12] | **0.0141** |
| CMR - Logger | -3.667 | 1.79 | -2.046 | 0.026 | [0.001, 0.87] | 0.511 |
| CMR - Observation | 0.316 | 1.83 | 0.173 | 1.37 | [0.04, 49.10] | 1.000 |
| CMR - Scan | -2.631 | 1.30 | -2.029 | 0.072 | [0.006, 0.92] | 0.523 |

| | | | | | | |
|---|---|---|---|---|---|---|
| CMR - Video | -3.929 | 1.80 | -2.188 | 0.020 | [0.001, 0.69] | 0.414 |
| Focal - Logger | 1.0163 | 1.71 | 0.595 | 2.76 | [0.10, 74.08] | 0.9996 |
| Focal - Observation | 4.999 | 1.64 | 3.045 | 148.29 | [5.97, 3681.44] | 0.059 |
| Focal - Scan | 2.052 | 1.11 | 1.842 | 7.78 | [1.03, 58.72] | 0.654 |
| Focal - Video | 0.754 | 1.72 | 0.439 | 2.13 | [0.07, 61.74] | 1.000 |
| Logger - Observation | 3.983 | 2.10 | 1.895 | 53.60 | [0.87, 3294.60] | 0.617 |
| Logger - Scan | 1.036 | 1.66 | 0.624 | 2.82 | [0.15, 52.73] | 0.9995 |
| Logger - Video | -0.262 | 2.08 | -0.126 | 0.77 | [0.01, 44.80] | 1.000 |
| Observation - Scan | -2.946 | 1.48 | -1.990 | 0.052 | [0.003, 0.94] | 0.550 |
| Observation - Video | -4.245 | 1.78 | -2.379 | 0.014 | [0.0004, 0.47] | 0.295 |
| Scan - Video | -1.298 | 1.50 | -0.867 | 0.27 | [0.02, 5.12] | 0.995 |

***Table S16.** Fixed effects from the binomial GLMM with logit link function (Model 2) based on 33,675 individuals from 661 networks across 63 species. Degree was centred within each network and then standardised (mean = 0, SD = 1). Degree network mean represents the network-level average degree. Data record technique was included as a categorical predictor with 9 levels (see Section S7 for groupings). Logit estimates ($\beta$), standard errors (SE), z-values, odds ratios (OR), 95% Confidence Intervals (CI), and P-values are shown. Significant effects ($P < 0.05$) are indicated in bold. Odds ratios (OR) represent the multiplicative change in odds of exhibiting selectivity ($CV > 0$) for a one-unit increase in the predictor. 95% confidence intervals (CI) were calculated using Wald approximations and then exponentiated onto the odds ratio scale. Reference categories: Social cost = High, Population type = Non-captive (wild/free-ranging/semi-ranging), Data record technique = All occurrence/event sampling. Photographic survey showed extreme estimates due to perfect separation (all individuals in this category had $CV > 0$); n = 57 networks) and were excluded from interpretation. The data collection technique ‘unspecified’ was also excluded due to lack of informative categorisation and low sample size (n = 8 networks).*

| Fixed effects | Estimate | SE | z | OR | 95% CI (OR) | *P*-value |
|---|---|---|---|---|---|---|
| **(Intercept)** | 5.716 | 1.401 | 4.081 | 303.735 | [19.511, 4728.343] | **<0.001** |
| **Degree centred scaled** | 1.902 | 0.242 | 7.868 | 6.701 | [4.172, 10.762] | **<0.001** |
| Social cost category | | | | | | |
| High cost | — | — | — | — | — | — |
| Low cost | -0.093 | 0.368 | -0.252 | 0.912 | [0.443, 1.874] | 0.801 |
| **Degree network mean** | 0.028 | 0.009 | 3.097 | 1.029 | [1.010, 1.047] | **0.00196** |
| Population type | | | | | | |
| Non-captive (wild/free/semi-ranging) | — | — | — | — | — | — |
| Captive | 1.517 | 1.136 | 1.336 | 4.561 | [0.492, 42.285] | 0.182 |
| Data record technique grouped | | | | | | |
| All-occurrence/event sampling | — | — | — | — | — | — |
| **CMR** | -3.666 | 1.683 | -2.178 | 0.026 | [0.001, 0.692] | **0.0294** |
| Focal sampling | 1.017 | 1.584 | 0.642 | 2.764 | [0.124, 61.639] | 0.521 |
| Logger | 0.001 | 1.994 | 0.000 | 1.001 | [0.020, 49.815] | 1.000 |

| Fixed effects | Estimate | SE | z | OR | 95% CI (OR) | *P*-value |
|---|---|---|---|---|---|---|
| **Observation** | -3.982 | 1.811 | -2.199 | 0.019 | [0.001, 0.649] | **0.0279** |
| Photographic survey | - | - | - | - | - | - |
| Scan/Instantaneous sampling | -1.036 | 1.338 | -0.774 | 0.355 | [0.026, 4.887] | 0.439 |
| Video | 0.263 | 1.806 | 0.145 | 1.300 | [0.038, 44.828] | 0.884 |
| Degree centred scaled × social cost category | | | | | | |
| **Degree centred scaled × Low cost** | -0.583 | 0.180 | -3.239 | 0.558 | [0.393, 0.795] | **0.00120** |
| Degree centred scaled × population type | | | | | | |
| Degree centred scaled × Captive | -0.256 | 0.373 | -0.687 | 0.774 | [0.373, 1.608] | 0.492 |

***Table S17.*** *Random effects for the binomial GLMM (Model 2). The model accounts for the non-independence of the data through a random intercept for Network ID (nesting individuals within specific study groups) and a random slope for degree nested within species. This random slope allows the relationship between degree and CV to vary across different taxa. Variance (*$\sigma^2$*) and Standard Deviation (SD) are reported for each component, alongside the correlation between the random intercept and the random slope for species.*

**Random effects**

| Group | Variance | SD | Corr |
|---|---|---|---|
| Network ID (Intercept) | 1.101 | 1.049 | |
| Species (Intercept) | 7.851 | 2.802 | |
| Species (Degree slope) | 0.434 | 0.659 | 0.47 |

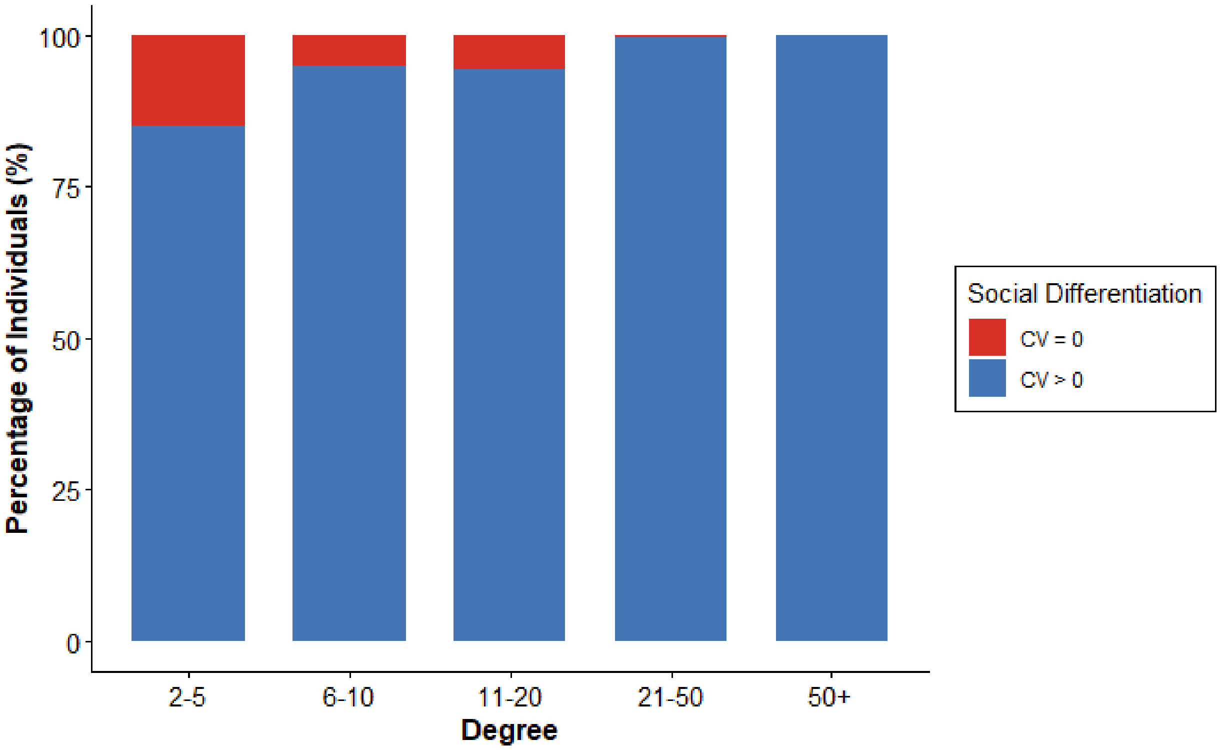


***Figure S7.*** *Proportion of individuals exhibiting no selectivity (CV = 0; red) versus any selectivity at all (CV = 0; blue) across five degree categories: 2-5 partners, 6-10 partners, 11-20 partners, 21-50 partners, and >50 partners. Data includes 33,675 individuals from 661 networks. See Table S17 for detailed counts and percentages.*

***Table S18.*** *Sample sizes and proportions of individuals exhibiting no selectivity (CV = 0) by degree category.*

| Degree | Number of individuals with CV = 0 | Total number of individuals | Percentage of individuals with CV = 0 |
| --- | --- | --- | --- |
| 2-5 | 492 | 3097 | 15.9 |
| 6-10 | 140 | 2279 | 6.1 |
| 11-20 | 87 | 1512 | 5.8 |
| 21-50 | 19 | 4774 | 0.4 |
| 50+ | 0 | 22013 | 0.0 |

#### S.11 Model 3 - Gaussian LMM

Response variable: CV (among individuals with CV > 0 only)

Family: Gaussian

Sample size: N = 32,937 individuals from 661 networks

Full model specification:

CV ~ Degree centred scaled × Behavioural cost category +

Degree network mean +

Data record technique (grouped) +

Degree centred scaled × Population type +

(1 | Network ID) +

(Degree centred scaled | Species)

***Table S19.*** *Variance Inflation Factors (VIFs) for fixed effects predictors in Model 3. VIFs assess multicollinearity among predictor variables. All adjusted VIFs are below our threshold of 5.00.*

| Term | VIF | VIF 95% CI | Adj. VIF | Tolerance | Tolerance 95% CI |
| --- | --- | --- | --- | --- | --- |
| Degree centred scaled | 1.50 | [1.48, 1.52] | 1.22 | 0.67 | [0.66, 0.68] |
| Behavioural cost category | 1.07 | [1.06, 1.09] | 1.04 | 0.93 | [0.92, 0.94] |
| Degree network mean | 1.02 | [1.01, 1.03] | 1.01 | 0.98 | [0.97, 0.99] |
| Data record technique grouped | 2.00 | [1.97, 2.03] | 1.41 | 0.50 | [0.49, 0.51] |
| Population type | 1.87 | [1.84, 1.90] | 1.37 | 0.53 | [0.53, 0.54] |
| Degree centred scaled × Behavioural cost category | 1.24 | [1.22, 1.26] | 1.11 | 0.81 | [0.80, 0.82] |
| Degree centred scaled × population type | 1.26 | [1.25, 1.28] | 1.12 | 0.79 | [0.78, 0.80] |

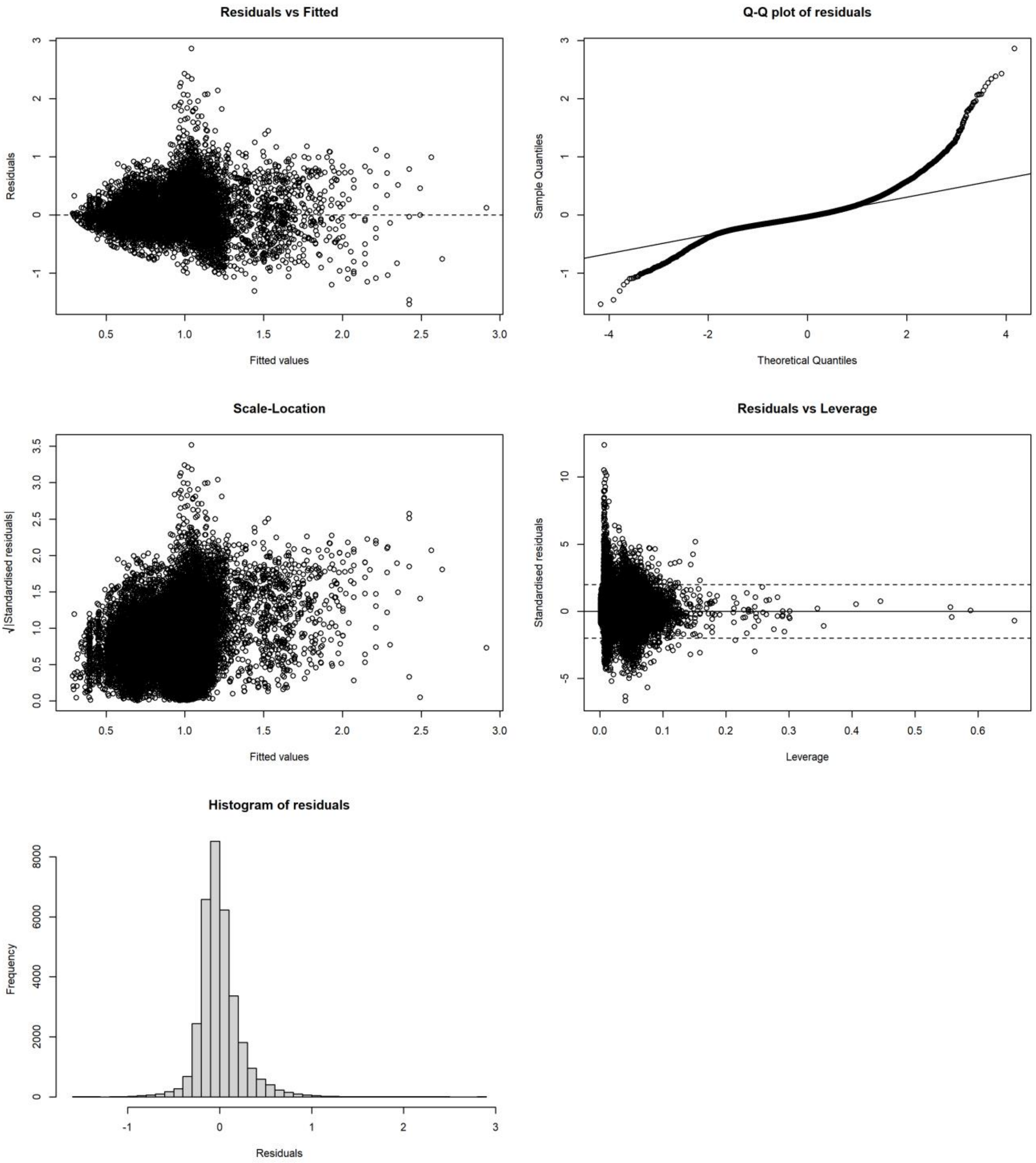


***Figure S8.*** *Diagnostic plots for Model 3. Panel descriptions: (Top left) Residuals vs Fitted; (Top right) Q-Q plot; (Middle left) Scale-Location; (Middle right): Residuals vs Leverage; (Bottom) Histogram of residuals. Model diagnostics indicated that the random effects structure was appropriate, with no evidence of singularity (isSingular = FALSE) and substantial variation in both intercepts and slopes across species. Residual diagnostics revealed some deviations from normality, with several extreme residual values (range: −6.57 to 12.29), suggesting the presence of outliers and potential heteroscedasticity. Despite this, fixed effect estimates remained stable with reasonable standard errors, indicating that the model provides a robust overall fit, although results should be interpreted with some caution due to residual non-normality. Given the large sample size, the model is likely robust to moderate deviations from normality; however, future analyses could explore transformations of the response variable or alternative modelling approaches to better account for heteroscedasticity.*

***Table S20.*** *Complete post-hoc pairwise comparisons for data collection technique from Model 3. Estimated marginal means were calculated for all nine levels of data collection technique using the emmeans package with Tukey adjustment for multiple comparisons. Estimates represent differences in predicted CV between data collection techniques, holding all other predictors at their mean values. Positive estimates indicate the first method is associated with higher predicted CV than the second method. 95% confidence intervals (CI) were calculated using Wald approximations. Comparisons involving ‘Unspecified’ were excluded due to lack of informative* *categorisation and low sample size (n = 8 networks). Results are averaged over the levels of behavioural cost category and population type.*

| **Contrast** | **Estimate** | **SE** | **z** | **95% CI** | ***P*-value** |
| --- | --- | --- | --- | --- | --- |
| All-occurrence/event sampling - CMR | -0.187 | 0.107 | -1.744 | [-0.397, 0.023] | 0.719 |
| **All-occurrence/event sampling - Focal sampling** | -0.491 | 0.073 | -6.781 | [-0.634, -0.349] | **<0.0001** |
| **All-occurrence/event sampling - Logger** | -0.757 | 0.130 | -5.819 | [-1.012, -0.502] | **<0.0001** |
| All-occurrence/event sampling - Observation | -0.116 | 0.091 | -1.267 | [-0.295, 0.063] | 0.941 |
| **All-occurrence/event sampling – Photographic survey** | -1.234 | 0.242 | -5.109 | [-1.709, -0.760] | **<0.0001** |
| **All-occurrence/event sampling - Scan/Instantaneous sampling** | -0.337 | 0.057 | -5.893 | [-0.449, -0.225] | **<0.0001** |
| All-occurrence/event sampling - Video | -0.281 | 0.109 | -2.579 | [-0.494, -0.067] | 0.195 |
| **CMR - Focal sampling** | -0.305 | 0.095 | -3.224 | [-0.490, -0.119] | **0.035** |
| **CMR - Logger** | -0.570 | 0.139 | -4.114 | [-0.842, -0.297] | **0.0013** |
| CMR - Observation | 0.071 | 0.117 | 0.611 | [-0.158, 0.300] | 0.9996 |
| **CMR – Photographic survey** | -1.047 | 0.246 | -4.253 | [-1.530, -0.565] | **0.0007** |
| CMR - Scan/Instantaneous sampling | -0.150 | 0.096 | -1.562 | [-0.338, 0.038] | 0.825 |
| CMR - Video | -0.094 | 0.128 | -0.731 | [-0.345, 0.157] | 0.998 |
| Focal sampling - Logger | -0.265 | 0.120 | -2.212 | [-0.501, -0.030] | 0.398 |
| **Focal sampling - Observation** | 0.376 | 0.078 | 4.818 | [0.223, 0.529] | **<0.0001** |
| **Focal sampling – Photographic survey** | -0.743 | 0.237 | -3.141 | [-1.208, -0.278] | **0.045** |
| Focal sampling - Scan/Instantaneous sampling | 0.154 | 0.052 | 2.985 | [0.053, 0.256] | 0.070 |
| Focal sampling - Video | 0.211 | 0.107 | 1.966 | [0.001, 0.420] | 0.568 |
| **Logger - Observation** | 0.641 | 0.137 | 4.682 | [0.373, 0.909] | **<0.0001** |
| Logger – Photographic survey | -0.478 | 0.256 | -1.869 | [-0.979, 0.024] | 0.636 |
| **Logger - Scan/Instantaneous sampling** | 0.420 | 0.121 | 3.481 | [0.183, 0.657] | **0.015** |
| **Logger - Video** | 0.476 | 0.147 | 3.229 | [0.188, 0.764] | **0.034** |
| **Observation – Photographic survey** | -1.119 | 0.246 | -4.556 | [-1.601, -0.637] | **0.0002** |
| Observation - Scan/Instantaneous sampling | -0.221 | 0.076 | -2.907 | [-0.370, -0.072] | 0.087 |
| Observation - Video | -0.165 | 0.117 | -1.417 | [-0.395, 0.064] | 0.892 |
| **Photographic survey - Scan/Instantaneous sampling** | 0.897 | 0.237 | 3.790 | [0.433, 1.362] | **0.0048** |
| **Photographic survey - Video** | 0.954 | 0.251 | 3.793 | [0.462, 1.445] | **0.0047** |
| Scan/Instantaneous sampling - Video | 0.056 | 0.099 | 0.568 | [-0.138, 0.250] | 0.9997 |

***Table S21.*** *Species-level random effects from the Gaussian LMM (Model 3). Random intercepts and random slopes for the effect of degree centred scaled on CV for each of the 63 species in the dataset. Intercept values represent species-specific deviations from the grand mean CV (across all species), with positive values indicating species tend to exhibit higher CV than average, and negative values indicating lower CV than average. Degree centred scaled values represent species-specific slopes for the relationship between degree and CV, with positive values indicating a positive relationship. 95% confidence intervals were calculated as ±1.96 × the conditional standard error derived from the posterior variance of each random effect. Species are ordered alphabetically within taxonomic class.*

| Species | Class | Intercept | Intercept 95% CI | Slope | Slope 95% CI |
|---|---|---|---|---|---|
| *Astatotilapia burtoni* | Actinopterygii | -0.051 | [-0.082, -0.02] | 0.050 | [0.028, 0.071] |
| *Gasterosteus aculeatus* | Actinopterygii | -0.344 | [-0.442, -0.246] | -0.038 | [-0.087, 0.011] |
| *Dendrobates pumilio* | Amphibia | -0.011 | [-0.257, 0.236] | -0.028 | [-0.158, 0.102] |
| *Argya squamiceps* | Aves | -0.293 | [-0.326, -0.26] | -0.062 | [-0.087, -0.037] |
| *Branta leucopsis* | Aves | 0.240 | [0.104, 0.376] | -0.047 | [-0.111, 0.018] |
| *Gallinago media* | Aves | 0.087 | [-0.208, 0.383] | 0.006 | [-0.152, 0.164] |
| *Gallus gallus* | Aves | -0.030 | [-0.077, 0.016] | -0.017 | [-0.042, 0.008] |
| *Hirundo rustica* | Aves | -0.427 | [-0.567, -0.286] | -0.037 | [-0.11, 0.036] |
| *Molothrus ater* | Aves | 0.114 | [-0.126, 0.354] | 0.047 | [-0.085, 0.179] |
| *Myiopsitta monachus* | Aves | 0.109 | [0.038, 0.181] | 0.019 | [-0.017, 0.055] |
| *Zonotrichia atricapilla* | Aves | -0.045 | [-0.14, 0.05] | 0.073 | [0.034, 0.112] |
| *Mixed species* | Aves | -0.117 | [-0.287, 0.054] | 0.072 | [0.016, 0.128] |
| *Aquarius remigis* | Insecta | 0.062 | [-0.004, 0.129] | -0.039 | [-0.064, -0.014] |
| *Bolitotherus cornutus* | Insecta | -0.283 | [-0.34, -0.227] | 0.047 | [0.023, 0.072] |
| *Camponotus fellah* | Insecta | 0.100 | [0.088, 0.112] | -0.046 | [-0.049, -0.043] |
| *Camponotus pennsylvanicus* | Insecta | -0.068 | [-0.119, -0.018] | 0.010 | [-0.015, 0.035] |
| *Gryllus campestris* | Insecta | 0.086 | [-0.04, 0.212] | -0.011 | [-0.047, 0.026] |
| *Laupala cerasina* | Insecta | -0.172 | [-0.358, 0.015] | -0.066 | [-0.157, 0.025] |

| | | | | | |
|---|---|---|---|---|---|
| *Alouatta caraya* | Mammalia | -0.124 | [-0.312, 0.064] | -0.049 | [-0.159, 0.06] |
| *Ateles geoffroyi* | Mammalia | -0.153 | [-0.344, 0.037] | -0.019 | [-0.114, 0.076] |
| *Ateles hybridus* | Mammalia | 0.280 | [0.092, 0.467] | -0.079 | [-0.17, 0.012] |
| *Bison bison* | Mammalia | -0.011 | [-0.19, 0.169] | -0.119 | [-0.197, -0.041] |
| *Bos taurus* | Mammalia | -0.032 | [-0.212, 0.147] | -0.029 | [-0.109, 0.052] |
| *Brachyteles arachnoides* | Mammalia | 0.127 | [-0.056, 0.309] | 0.033 | [-0.05, 0.116] |
| *Canis familiaris* | Mammalia | -0.041 | [-0.267, 0.186] | 0.019 | [-0.095, 0.134] |
| *Cercopithecus campbelli* | Mammalia | 0.121 | [-0.07, 0.311] | 0.127 | [0.032, 0.222] |
| *Colobus guereza* | Mammalia | -0.028 | [-0.238, 0.181] | -0.063 | [-0.177, 0.051] |
| *Crocuta crocuta* | Mammalia | -0.072 | [-0.18, 0.037] | 0.008 | [-0.035, 0.051] |
| *Cryptoprocta ferox* | Mammalia | 0.010 | [-0.216, 0.236] | 0.013 | [-0.11, 0.135] |
| *Desmodus rotundus* | Mammalia | 0.200 | [0.011, 0.389] | -0.045 | [-0.138, 0.048] |
| *Erythrocebus patas* | Mammalia | -0.153 | [-0.339, 0.034] | 0.011 | [-0.079, 0.1] |
| *Helogale parvula* | Mammalia | 0.211 | [0.135, 0.287] | -0.021 | [-0.073, 0.032] |
| *Macaca arctoides* | Mammalia | -0.006 | [-0.143, 0.131] | -0.059 | [-0.126, 0.007] |
| *Macaca assamensis* | Mammalia | 0.090 | [-0.095, 0.276] | 0.011 | [-0.076, 0.099] |
| *Macaca fascicularis* | Mammalia | 0.336 | [0.183, 0.488] | -0.063 | [-0.151, 0.024] |
| *Macaca fuscata* | Mammalia | 0.150 | [0.067, 0.232] | -0.079 | [-0.119, -0.039] |
| *Macaca mulatta* | Mammalia | 0.191 | [0.136, 0.245] | -0.010 | [-0.027, 0.006] |
| *Macaca radiata* | Mammalia | 0.156 | [0.017, 0.295] | -0.036 | [-0.106, 0.033] |
| *Macaca sylvanus* | Mammalia | -0.180 | [-0.252, -0.107] | -0.028 | [-0.07, 0.014] |

| | | | | | |
|---|---|---|---|---|---|
| *Macaca tonkeana* | Mammalia | -0.064 | [-0.203, 0.076] | -0.078 | [-0.147, -0.009] |
| *Macropus giganteus* | Mammalia | 0.012 | [-0.179, 0.202] | 0.110 | [0.017, 0.203] |
| *Mandrillus sphinx* | Mammalia | -0.105 | [-0.201, -0.009] | 0.005 | [-0.063, 0.074] |
| *Mirounga angustirostris* | Mammalia | -0.176 | [-0.49, 0.138] | -0.052 | [-0.184, 0.079] |
| *Orcinus orca* | Mammalia | -0.070 | [-0.242, 0.101] | -0.073 | [-0.13, -0.016] |
| *Otospermophilus beecheyi* | Mammalia | 0.061 | [-0.111, 0.233] | 0.072 | [0.014, 0.13] |
| *Ovis canadensis* | Mammalia | -0.185 | [-0.365, -0.005] | -0.050 | [-0.154, 0.055] |
| *Pan paniscus* | Mammalia | -0.037 | [-0.106, 0.032] | 0.032 | [-0.014, 0.077] |
| *Pan troglodytes* | Mammalia | -0.126 | [-0.257, 0.004] | 0.009 | [-0.038, 0.057] |
| *Panthera leo* | Mammalia | 0.105 | [-0.045, 0.255] | -0.048 | [-0.134, 0.038] |
| *Papio anubis* | Mammalia | -0.050 | [-0.126, 0.026] | -0.051 | [-0.088, -0.014] |
| *Papio cynocephalus* | Mammalia | -0.378 | [-0.421, -0.334] | -0.069 | [-0.101, -0.038] |
| *Papio papio* | Mammalia | 0.050 | [-0.131, 0.231] | 0.086 | [0.007, 0.166] |
| *Procyon lotor* | Mammalia | 0.261 | [0.231, 0.291] | 0.225 | [0.208, 0.242] |
| *Saguinus fuscicollis* | Mammalia | 0.309 | [0.095, 0.523] | 0.086 | [-0.032, 0.204] |
| *Saguinus oedipus* | Mammalia | -0.220 | [-0.332, -0.107] | -0.026 | [-0.095, 0.043] |
| *Saimiri oerstedii* | Mammalia | -0.121 | [-0.358, 0.115] | -0.042 | [-0.158, 0.075] |
| *Sapajus apella* | Mammalia | 0.104 | [-0.092, 0.301] | 0.113 | [0.011, 0.215] |
| *Sarcophilus harrisii* | Mammalia | -0.113 | [-0.179, -0.048] | 0.055 | [0.015, 0.095] |
| *Sousa sahulensis* | Mammalia | 0.255 | [0.083, 0.427] | 0.034 | [-0.026, 0.094] |
| *Tursiops truncatus* | Mammalia | -0.341 | [-0.447, -0.235] | -0.029 | [-0.058, 0] |

| | | | | | |
|---|---|---|---|---|---|
| *Ursus americanus* | Mammalia | 0.019 | [-0.298, 0.335] | 0.004 | [-0.143, 0.151] |
| *Zalophus californianus* | Mammalia | 0.007 | [-0.157, 0.171] | -0.042 | [-0.056, -0.027] |
| *Tiliqua rugosa* | Reptilia | 0.773 | [0.602, 0.944] | 0.272 | [0.216, 0.327] |

***Table S22.*** *Fixed effects from the Gaussian LMM (Model 3) based on 32,937 individuals from 661 networks across 63 species, but with low-cost behaviours set as the reference level for behavioural cost category. Degree was centred within each network and then standardised (mean = 0, SD = 1). Degree network mean represents the network-level average degree. Data record technique was included as a categorical predictor with 9 levels (see Section S7 for groupings). Estimates ($\beta$), standard errors (SE), degrees of freedom (df), t-values, 95% Confidence Intervals (CI), and P-values are shown. Significant effects ($P < 0.05$) are indicated in bold. 95% confidence intervals (CI) were calculated using Wald approximations. P-values were calculated using the package ‘lmerTest’. Reference categories: Behavioural cost = Low, Population type = Non-captive (wild/free-ranging/semi-ranging), Data record technique = All occurrence/event sampling. The data collection technique ‘unspecified’ was excluded due to lack of informative categorisation and low sample size ($n = 8$ networks).*

| **Fixed effects** | **Estimate** | **SE** | **df** | **t** | **95% CI** | ***P*-value** |
|---|---|---|---|---|---|---|
| **(Intercept)** | 0.412 | 0.072 | 206.6 | 5.749 | [0.272, 0.553] | **< 0.001** |
| Degree centred scaled | 0.028 | 0.016 | 82.6 | 1.811 | [-0.003, 0.059] | 0.074 |
| Behavioural cost category | | | | | | |
| Low cost | — | — | — | — | — | — |
| High cost | -0.005 | 0.030 | 748.2 | -0.182 | [-0.064, 0.053] | 0.855 |
| Degree network mean | 0.0003 | 0.0002 | 360.7 | 1.465 | [-0.0001, 0.001] | 0.144 |
| Data record technique grouped | | | | | | |
| All-occurrence/event sampling | — | — | — | — | — | — |
| CMR | 0.187 | 0.107 | 119.0 | 1.744 | [-0.023, 0.397] | 0.084 |
| **Focal sampling** | 0.491 | 0.072 | 326.4 | 6.781 | [0.349, 0.633] | **< 0.001** |
| **Logger** | 0.757 | 0.130 | 67.2 | 5.819 | [0.502, 1.012] | **< 0.001** |
| Observation | 0.116 | 0.091 | 405.0 | 1.267 | [-0.063, 0.295] | 0.206 |
| **Photographic survey** | 1.234 | 0.242 | 65.3 | 5.109 | [0.761, 1.708] | **< 0.001** |
| **Scan/Instantaneous sampling** | 0.337 | 0.057 | 373.2 | 5.893 | [0.225, 0.449] | **< 0.001** |
| **Video** | 0.281 | 0.109 | 68.9 | 2.579 | [0.067, 0.494] | **0.012** |
| Population type | | | | | | |
| Non-captive (wild/free/semi-ranging) | — | — | — | — | — | — |
| **Captive** | 0.175 | 0.051 | 289.0 | 3.442 | [0.075, 0.275] | **< 0.001** |
| Degree centred scaled × Behavioural cost category | | | | | | |
| **Degree × High cost** | 0.050 | 0.015 | 399.2 | 3.413 | [0.021, 0.079] | **< 0.001** |
| Degree centred scaled × Population type | | | | | | |
| Degree × Captive | -0.029 | 0.018 | 206.1 | -1.612 | [-0.064, 0.006] | 0.109 |

***Table S23**. Variance explained ($R^2$) for fixed effects and overall model fit from the Gaussian LMM (Model 3). Marginal $R^2$ represents the variance explained by fixed effects alone, while conditional $R^2$ represents the variance explained by both fixed and random effects. Partial $R^2$ values for individual predictors were calculated using the ‘r2glmm’ package, with 95% confidence intervals (CI) based on* *model approximations. Overall marginal and conditional $R^2$ values were obtained using the ‘performance’ package. Interaction terms represent the additional variance explained beyond main effects.*

| **Effect** | $\mathbf{R^2}$ | **95% CI** |
|---|---|---|
| Marginal $R^2$ | 0.069 | |
| Conditional $R^2$ | 0.574 | |
| **Fixed Effects** | | |
| Data record technique (grouped) | 0.050 | [0.045, 0.054] |
| Population type | 0.006 | [0.004, 0.007] |
| Degree × Social cost category | 0.002 | [0.001, 0.003] |
| Degree centred scaled | 0.001 | [0.000, 0.001] |
| Degree × Population type | 0.001 | [0.000, 0.001] |
| Degree network mean | 0.001 | [0.000, 0.001] |
| Social cost category | 0.000 | [0.000, 0.000] |

***Table S24.*** *Fixed effects from the Gaussian LMM (Model 3) based on 32,937 individuals from 661 networks across 63 species. Degree was centred within each network and then standardised (mean = 0, SD = 1). Degree network mean represents the network-level average degree. Data record technique was included as a categorical predictor with 9 levels (see Section S7 for groupings). Estimates ($\beta$), standard errors (SE), degrees of freedom (df), t-values, 95% Confidence Intervals (CI), and P-values are shown. Significant effects ($P < 0.05$) are indicated in bold. 95% confidence intervals (CI) were calculated using Wald approximations. P-values were calculated using the package ‘lmerTest’. Reference categories: Social cost = High, Population type = Non-captive (wild/free-ranging/semi-ranging), Data record technique = All occurrence/event sampling. The data collection technique ‘unspecified’ was excluded due to lack of informative categorisation and low sample size (n = 8 networks).*

| Fixed effects | Estimate | SE | df | t | 95% CI | *P*-value |
| --- | --- | --- | --- | --- | --- | --- |
| **(Intercept)** | 0.407 | 0.070 | 201.8 | 5.782 | [0.269, 0.545] | **< 0.001** |
| **Degree centred scaled** | 0.078 | 0.014 | 91.0 | 5.408 | [0.050, 0.107] | **<0.001** |
| Behavioural cost category | | | | | | |
| High cost | — | — | — | — | — | — |
| Low cost | 0.005 | 0.030 | 748.2 | 0.182 | [-0.053, 0.064] | 0.855 |
| Degree network mean | 0.0003 | 0.0002 | 360.7 | 1.465 | [-0.0001, 0.001] | 0.144 |
| Data record technique grouped | | | | | | |
| All-occurrence/event sampling | — | — | — | — | — | — |
| CMR | 0.187 | 0.107 | 119.0 | 1.744 | [-0.023, 0.397] | 0.084 |
| **Focal sampling** | 0.491 | 0.072 | 326.4 | 6.781 | [0.349, 0.633] | **< 0.001** |
| **Logger** | 0.757 | 0.130 | 67.2 | 5.819 | [0.502, 1.012] | **< 0.001** |
| Observation | 0.116 | 0.091 | 405.0 | 1.267 | [-0.063, 0.295] | 0.206 |
| **Photographic survey** | 1.234 | 0.242 | 65.3 | 5.109 | [0.761, 1.708] | **< 0.001** |
| **Scan/Instantaneous sampling** | 0.337 | 0.057 | 373.2 | 5.893 | [0.225, 0.449] | **< 0.001** |
| **Video** | 0.281 | 0.109 | 68.9 | 2.579 | [0.067, 0.494] | **0.0120** |
| Population type | | | | | | |
| Non-captive (wild/free/semi-ranging) | — | — | — | — | — | — |
| **Captive** | 0.175 | 0.051 | 289.0 | 3.442 | [0.075, 0.275] | **< 0.001** |
| Degree centred scaled × Behavioural cost category | | | | | | |
| **Degree centred scaled × Low cost** | -0.050 | 0.015 | 399.2 | -3.413 | [-0.079, -0.021] | **< 0.001** |

| Fixed effects | Estimate | SE | df | t | 95% CI | *P*-value |
| --- | --- | --- | --- | --- | --- | --- |
| Degree centred scaled × Population type | | | | | | |
| Degree centred scaled × Captive | -0.029 | 0.018 | 206.1 | -1.612 | [-0.064, 0.006] | 0.109 |

***Table S25.*** *Random effects for the Gaussian LMM (Model 3). The model accounts for the non-independence of the data through a random intercept for Network ID (nesting individuals within specific study groups) and a random slope for degree nested within species. This random slope allows the relationship between degree and CV to vary across different taxa. Variance () and Standard Deviation (SD) are reported for each component, alongside the correlation between the random intercept and the random slope for species.*$\sigma^2$

| Group | Variance | SD | Corr |
| --- | --- | --- | --- |
| Network ID (Intercept) | 0.008 | 0.091 | |
| Species (Intercept) | 0.049 | 0.222 | |
| Species (Degree centred scaled) | 0.007 | 0.081 | 0.35 |
| Residual | 0.054 | 0.233 | |

### S.12 Model 4 - TPP3 (Quintiles)

Response variable: Top 3 partner proportion (TPP3)

Family: Beta regression (logit link)

Sample size: N = 32,130 individual from 627 networks

Full model specification:

TPP3 ~ Degree quintile × Behavioural cost category +

Degree network mean +

Data record technique grouped +

Degree quintile × Population type +

(1 | Network ID) +

(Degree quintile | Species)

Note: Beta regressions are appropriate for modelling continuous variables bounded between 0 and 1, and are recommended over transformed Gaussian models because they respect the bounded scale of the response and produce more interpretable parameter estimates (Geissinger et al., 2022). They is also well suited to proportion data because variance commonly changes across the range of fitted values, violating assumptions of normal linear models (Geissinger et al., 2022).

In this model, any individuals with a degree of 3 or fewer were excluded in order to calculate TPP3. After this exclusion, a further 13 networks were left with just 1 individual, and so were removed as well as $\sigma_{Degree} = 0$.

***Table S26.*** *Sample size for Model 4. Numbers represent the number of individuals within each category. Quintiles were calculated within each network based on individuals’ degree. Sample size: N = 32,130 individuals from 661 networks.*

| | Very low | Low | Medium | High | Very high |
|---|---|---|---|---|---|
| **Individuals (n)** | 6655 | 6546 | 6463 | 6310 | 6156 |

***Table S27.*** *Variance Inflation Factors (VIFs) for fixed effects predictors in Model 4. VIFs assess multicollinearity among predictor variables. All adjusted VIFs are below our threshold of 5.00.*

| Term | VIF | VIF 95% CI | adj. VIF | Tolerance | Tolerance 95% CI |
|---|---|---|---|---|---|
| Behavioural cost category | 1.22 | [1.20, 1.24] | 1.10 | 0.82 | [0.81, 0.83] |
| Degree network mean | 1.06 | [1.04, 1.07] | 1.03 | 0.95 | [0.94, 0.96] |
| Data record technique grouped | 2.57 | [2.52, 2.61] | 1.60 | 0.39 | [0.38, 0.40] |
| Population type | 2.16 | [2.13, 2.20] | 1.47 | 0.46 | [0.45, 0.47] |
| Degree quintile × Population type | 8.03 | [7.87, 8.19] | 2.83 | 0.12 | [0.12, 0.13] |
| Degree quintile | 26.65 | [26.09, 27.23] | 1.51 | 0.04 | [0.04, 0.04] |
| Degree quintile × Behavioural cost category | 15.46 | [15.14, 15.79] | 3.93 | 0.06 | [0.06, 0.07] |

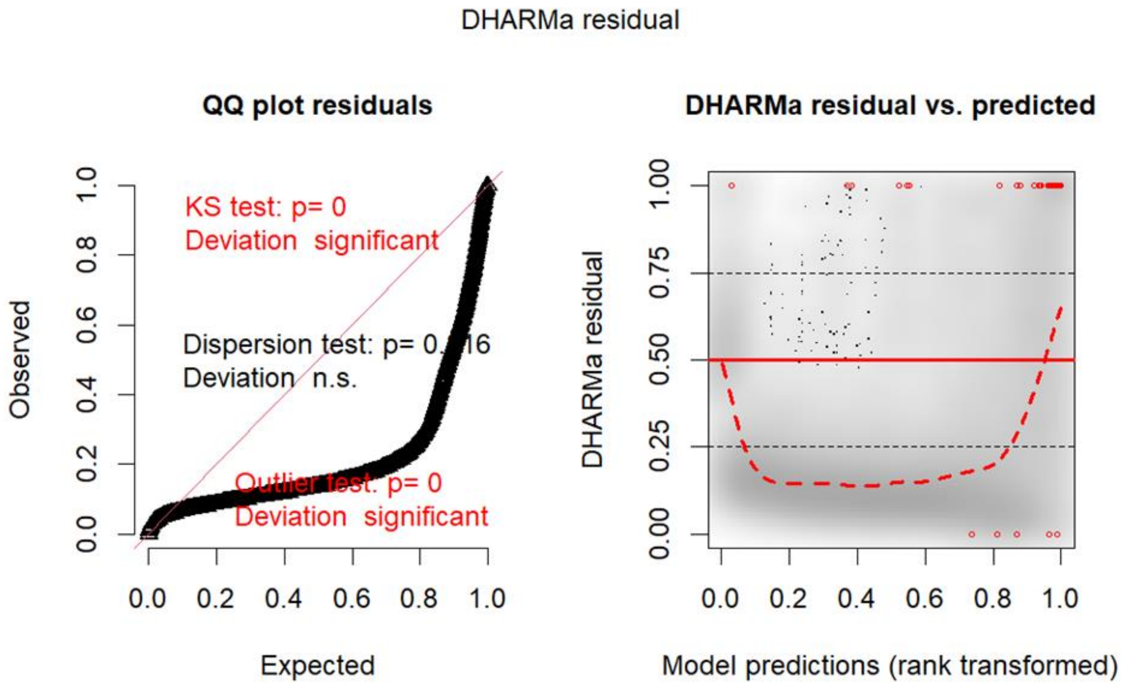



***Figure S9.*** *DHARMa plots from Model 4. Model diagnostics indicated a significant deviation from residual uniformity (Kolmogorov–Smirnov test, $p < 0.001$), suggesting imperfect model fit. However, there was no evidence of overdispersion ($p = 0.816$) or zero-inflation ($p = 1$), and the observed frequency of outliers was lower than expected. These results suggest that, despite some deviation from distributional assumptions, the model provides a reasonable approximation of the data.*

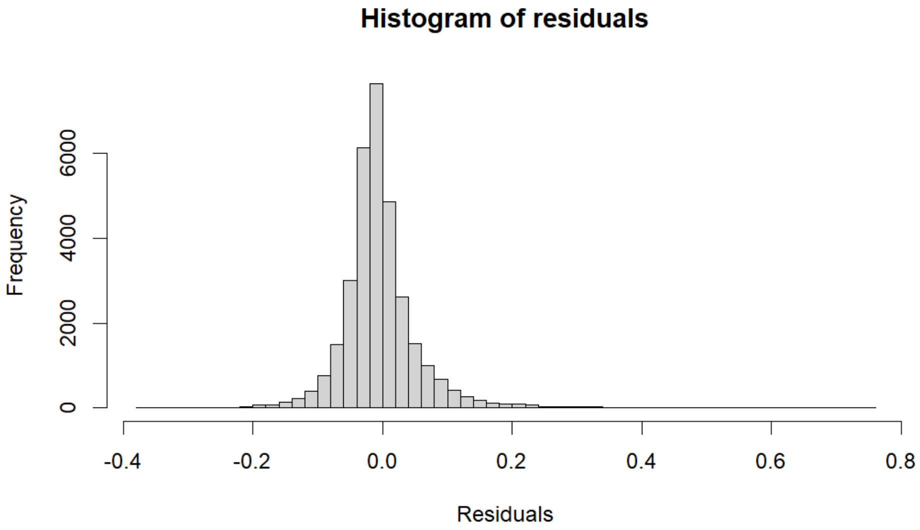


***Figure S10.*** *Histogram of residuals from Model 4.*

***Table S28.*** *Complete post-hoc pairwise comparisons for data collection technique from Model 4. Estimated marginal means were calculated for all nine levels of data collection technique using the emmeans package with Tukey adjustment for multiple comparisons. Estimates represent differences in predicted log-odds of top 3 partner proportion (TPP3) between data recording methods, holding all other predictors at their mean values. OR = odds ratio. Positive estimates indicate the first method is associated with higher predicted TPP3 than the second method. 95% confidence intervals (CI) were calculated using Wald approximations on the log-scale and exponentiated onto the odds ratio scale. Comparisons involving ‘Unspecified’ were excluded due to lack of informative categorisation and low sample size (n = 8 networks). Results are marginalised over the observed distribution of other covariates and averaged across random effects.*

| Contrast | Estimate | SE | z | OR | 95% CI (OR) | *P*-value |
| --- | --- | --- | --- | --- | --- | --- |
| All-occurrence/event sampling - CMR | -1.003 | 0.525 | -1.910 | 0.37 | [0.13, 1.02] | 0.6069 |
| **All-occurrence/event sampling - Focal sampling** | -1.325 | 0.256 | -5.187 | 0.27 | [0.16, 0.44] | **<0.0001** |
| **All-occurrence/event sampling - Logger** | -2.308 | 0.433 | -5.333 | 0.10 | [0.04, 0.24] | **<0.0001** |
| All-occurrence/event sampling - Observation | -0.269 | 0.305 | -0.884 | 0.76 | [0.42, 1.38] | 0.9938 |
| All-occurrence/event sampling - Photographic survey | -0.271 | 0.796 | -0.340 | 0.76 | [0.16, 3.61] | 1.0000 |
| **All-occurrence/event sampling - Scan/Instantaneous sampling** | -0.888 | 0.210 | -4.231 | 0.41 | [0.27, 0.63] | **0.0008** |
| **All-occurrence/event sampling - video** | -1.100 | 0.352 | -3.128 | 0.33 | [0.17, 0.66] | **0.0462** |
| CMR - Focal sampling | -0.322 | 0.496 | -0.649 | 0.72 | [0.27, 1.92] | 0.9993 |
| CMR - Logger | -1.305 | 0.579 | -2.252 | 0.27 | [0.09, 0.84] | 0.3717 |
| CMR - Observation | 0.734 | 0.539 | 1.363 | 2.08 | [0.72, 6.02] | 0.9118 |
| CMR - Photographic survey | 0.732 | 0.893 | 0.820 | 2.08 | [0.36, 11.99] | 0.9963 |
| CMR - Scan/Instantaneous sampling | 0.115 | 0.500 | 0.229 | 1.12 | [0.42, 3.00] | 1.0000 |
| CMR - Video | -0.097 | 0.554 | -0.176 | 0.91 | [0.31, 2.69] | 1.0000 |
| Focal sampling - Logger | -0.983 | 0.394 | -2.494 | 0.37 | [0.17, 0.80] | 0.2347 |
| **Focal sampling - Observation** | 1.056 | 0.252 | 4.195 | 2.88 | [1.76, 4.71] | **0.0009** |
| Focal sampling - Photographic survey | 1.055 | 0.781 | 1.351 | 2.87 | [0.62, 13.32] | 0.9158 |
| Focal sampling - Scan/Instantaneous sampling | 0.437 | 0.174 | 2.508 | 1.55 | [1.10, 2.17] | 0.2281 |
| Focal sampling - Video | 0.225 | 0.332 | 0.677 | 1.25 | [0.65, 2.42] | 0.9991 |
| **Logger - Observation** | 2.039 | 0.446 | 4.571 | 7.68 | [3.21, 18.40] | **0.0002** |
| Logger - Photographic survey | 2.037 | 0.831 | 2.452 | 7.67 | [1.50, 39.14] | 0.2557 |

| | | | | | | |
|---|---|---|---|---|---|---|
| **Logger - Scan/Instantaneous sampling** | 1.420 | 0.401 | 3.545 | 4.14 | [1.88, 9.12] | **0.0118** |
| Logger - Video | 1.208 | 0.471 | 2.563 | 3.35 | [1.33, 8.45] | 0.2024 |
| Observation - Photographic survey | -0.002 | 0.811 | -0.002 | 1.00 | [0.20, 4.94] | 1.0000 |
| Observation - Scan/Instantaneous sampling | -0.619 | 0.248 | -2.499 | 0.54 | [0.33, 0.87] | 0.2321 |
| Observation - Video | -0.831 | 0.357 | -2.329 | 0.44 | [0.22, 0.89] | 0.3247 |
| Photographic survey - Scan/Instantaneous sampling | -0.617 | 0.782 | -0.790 | 0.54 | [0.12, 2.41] | 0.9972 |
| Photographic survey - Video | -0.830 | 0.814 | -1.019 | 0.44 | [0.09, 2.17] | 0.9842 |
| Scan/Instantaneous sampling - Video | -0.212 | 0.307 | -0.691 | 0.81 | [0.44, 1.50] | 0.9989 |

***Table S29.*** *Species-level predicted TPP3 across degree quintiles from the beta GLMM (Model 4). Values represent the predicted proportion of total social investment directed towards an individual's top three partners (TPP3) at each within-network degree quintile, derived by combining population-level fixed effects with species-level random effects. Quintiles represent the lowest (Q1) to highest (Q5) 20% of within-network centred and scaled degree values. Net change (Q5 − Q1) indicates the overall direction and magnitude of change in predicted TPP3 from the lowest to the highest degree quintile; positive values indicate an increasing trajectory counter to the population-level trend. All predictions are conditional on high-cost behaviours, non-captive populations, and all-occurrence/event sampling (reference categories). Species are ordered alphabetically within taxonomic class. Bold indicates the only species (Macropus giganteus) showing a positive net change, with TPP3 increasing across degree quintiles counter to the population-level trend.*

| Species | Class | Q1 | Q2 | Q3 | Q4 | Q5 | Net change (Q5 - Q1) |
|---|---|---|---|---|---|---|---|
| Astatotilapia burtoni | Actinopterygii | 0.650 | 0.546 | 0.489 | 0.434 | 0.423 | -0.227 |
| Gasterosteus aculeatus | Actinopterygii | 0.402 | 0.369 | 0.360 | 0.340 | 0.357 | -0.045 |
| Poecilia reticulata | Actinopterygii | 0.524 | 0.505 | 0.503 | 0.472 | 0.481 | -0.042 |
| Argya squamiceps | Aves | 0.341 | 0.301 | 0.299 | 0.288 | 0.287 | -0.054 |
| Branta leucopsis | Aves | 0.561 | 0.440 | 0.396 | 0.361 | 0.329 | -0.232 |
| Gallus gallus | Aves | 0.637 | 0.544 | 0.509 | 0.457 | 0.409 | -0.228 |
| Hirundo rustica | Aves | 0.211 | 0.134 | 0.112 | 0.103 | 0.100 | -0.111 |
| Myiopsitta monachus | Aves | 0.549 | 0.438 | 0.402 | 0.378 | 0.363 | -0.186 |
| Zonotrichia atricapilla | Aves | 0.585 | 0.377 | 0.307 | 0.276 | 0.223 | -0.362 |
| Mixed species | Aves | 0.335 | 0.222 | 0.192 | 0.184 | 0.170 | -0.165 |
| Aquarius remigis | Insecta | 0.788 | 0.717 | 0.666 | 0.578 | 0.526 | -0.262 |
| Bolitotherus cornutus | Insecta | 0.576 | 0.414 | 0.347 | 0.298 | 0.252 | -0.324 |
| Camponotus fellah | Insecta | 0.353 | 0.250 | 0.217 | 0.192 | 0.173 | -0.180 |
| Camponotus pennsylvanicus | Insecta | 0.778 | 0.720 | 0.657 | 0.536 | 0.489 | -0.289 |
| Gryllus campestris | Insecta | 0.689 | 0.567 | 0.509 | 0.445 | 0.387 | -0.301 |
| Laupala cerasina | Insecta | 0.625 | 0.481 | 0.420 | 0.370 | 0.323 | -0.302 |
| Ateles geoffroyi | Mammalia | 0.557 | 0.389 | 0.324 | 0.284 | 0.247 | -0.310 |
| Ateles hybridus | Mammalia | 0.665 | 0.435 | 0.327 | 0.261 | 0.207 | -0.458 |
| Bison bison | Mammalia | 0.369 | 0.219 | 0.180 | 0.172 | 0.151 | -0.218 |
| Bos taurus | Mammalia | 0.321 | 0.238 | 0.222 | 0.219 | 0.207 | -0.115 |
| Brachyteles arachnoides | Mammalia | 0.514 | 0.380 | 0.334 | 0.304 | 0.277 | -0.237 |

| | | | | | | | |
|---|---|---|---|---|---|---|---|
| Cercopithecus campbelli | Mammalia | 0.578 | 0.453 | 0.406 | 0.369 | 0.339 | -0.239 |
| Colobus guereza | Mammalia | 0.684 | 0.637 | 0.607 | 0.543 | 0.525 | -0.159 |
| Crocuta crocuta | Mammalia | 0.289 | 0.223 | 0.208 | 0.199 | 0.189 | -0.100 |
| Cryptoprocta ferox | Mammalia | 0.522 | 0.432 | 0.398 | 0.362 | 0.342 | -0.181 |
| Desmodus rotundus | Mammalia | 0.706 | 0.422 | 0.300 | 0.247 | 0.187 | -0.520 |
| Erythrocebus patas | Mammalia | 0.660 | 0.524 | 0.449 | 0.372 | 0.326 | -0.335 |
| Helogale parvula | Mammalia | 0.694 | 0.672 | 0.671 | 0.639 | 0.629 | -0.065 |
| Macaca arctoides | Mammalia | 0.420 | 0.327 | 0.299 | 0.273 | 0.249 | -0.171 |
| Macaca assamensis | Mammalia | 0.345 | 0.257 | 0.237 | 0.231 | 0.225 | -0.120 |
| Macaca fascicularis | Mammalia | 0.876 | 0.832 | 0.793 | 0.719 | 0.682 | -0.194 |
| Macaca fuscata | Mammalia | 0.542 | 0.453 | 0.438 | 0.421 | 0.385 | -0.157 |
| Macaca mulatta | Mammalia | 0.404 | 0.306 | 0.274 | 0.247 | 0.225 | -0.179 |
| Macaca radiata | Mammalia | 0.545 | 0.372 | 0.306 | 0.270 | 0.235 | -0.310 |
| Macaca sylvanus | Mammalia | 0.587 | 0.471 | 0.421 | 0.372 | 0.341 | -0.246 |
| Macaca tonkeana | Mammalia | 0.364 | 0.308 | 0.313 | 0.321 | 0.314 | -0.050 |
| **Macropus giganteus** | **Mammalia** | **0.348** | **0.324** | **0.343** | **0.360** | **0.374** | **0.026** |
| Mandrillus sphinx | Mammalia | 0.645 | 0.616 | 0.611 | 0.579 | 0.574 | -0.071 |
| Orcinus orca | Mammalia | 0.604 | 0.512 | 0.461 | 0.401 | 0.384 | -0.220 |
| Otospermophilus beecheyi | Mammalia | 0.655 | 0.462 | 0.358 | 0.277 | 0.227 | -0.429 |
| Ovis canadensis | Mammalia | 0.259 | 0.179 | 0.162 | 0.159 | 0.151 | -0.109 |
| Pan paniscus | Mammalia | 0.627 | 0.568 | 0.564 | 0.556 | 0.550 | -0.077 |
| Pan troglodytes | Mammalia | 0.582 | 0.400 | 0.328 | 0.276 | 0.217 | -0.365 |
| Panthera leo | Mammalia | 0.725 | 0.688 | 0.658 | 0.590 | 0.574 | -0.151 |
| Papio anubis | Mammalia | 0.396 | 0.310 | 0.286 | 0.271 | 0.261 | -0.135 |
| Papio cynocephalus | Mammalia | 0.520 | 0.428 | 0.370 | 0.298 | 0.276 | -0.243 |
| Papio papio | Mammalia | 0.624 | 0.506 | 0.452 | 0.400 | 0.369 | -0.255 |
| Procyon lotor | Mammalia | 0.877 | 0.828 | 0.780 | 0.696 | 0.668 | -0.209 |
| Saguinus fuscicollis | Mammalia | 0.665 | 0.647 | 0.636 | 0.588 | 0.586 | -0.079 |
| Saguinus mystax | Mammalia | 0.473 | 0.448 | 0.448 | 0.427 | 0.434 | -0.039 |
| Saguinus oedipus | Mammalia | 0.660 | 0.506 | 0.426 | 0.357 | 0.313 | -0.347 |
| Sapajus apella | Mammalia | 0.468 | 0.379 | 0.360 | 0.352 | 0.346 | -0.122 |
| Sarcophilus harrisii | Mammalia | 0.630 | 0.489 | 0.432 | 0.378 | 0.315 | -0.315 |
| Sousa sahulensis | Mammalia | 0.388 | 0.272 | 0.241 | 0.228 | 0.210 | -0.177 |
| Tursiops truncatus | Mammalia | 0.477 | 0.239 | 0.158 | 0.125 | 0.099 | -0.378 |

| | | | | | | | |
|---|---|---|---|---|---|---|---|
| Zalophus californianus | Mammalia | 0.732 | 0.564 | 0.477 | 0.404 | 0.336 | -0.396 |
| Tiliqua rugosa | Reptilia | 0.647 | 0.473 | 0.390 | 0.332 | 0.289 | -0.359 |

***Table S30.*** *Fixed effects from the Beta GLMM (Model 4) based on 32,130 individuals from 627 networks across 57 species. Degree was centred within each network, then standardised (mean = 0, SD = 1), and divided into 5 quintiles (Q1-Q5; Q1 represented individuals in the lowest 20% of degree values within their network and Q5 represented those in the highest 20%; Q1: Very low; Q2: Low; Q3: Medium; Q4: High; Q5: Very high). Degree network mean represents the network-level average degree. Data record technique was included as a categorical predictor with 9 levels (see Section S7 for groupings). Logit estimates ($\beta$), standard errors (SE), z-values, odds ratios (OR), 95% Confidence Intervals (CI), and P-values are shown. Significant effects ($P < 0.05$) are indicated in bold. Odds ratios (OR) represent the multiplicative change in odds of high TPP3 for a one-unit increase in the predictor; OR >1 indicates increased concentration (more selective investment in top three partners). 95% confidence intervals (CI) were calculated using Wald approximations and then exponentiated onto the odds ratio scale. Reference categories: Social cost = High, Population type = Non-captive (wild/free-ranging/semi-ranging), Data record technique = All occurrence/event sampling. The data collection technique ‘unspecified’ was excluded due to lack of informative categorisation and low sample size (n = 8 networks).*

| **Fixed effects** | **Estimate** | **SE** | **z** | **OR** | **95% CI (OR)** | ***P*-value** |
|---|---|---|---|---|---|---|
| (Intercept) | 0.225 | 0.258 | 0.872 | 1.252 | [0.756, 2.074] | 0.383 |
| Degree quintile | | | | | | |
| Very low | — | — | — | — | — | — |
| **Low** | -0.468 | 0.049 | -9.583 | 0.626 | [0.569, 0.689] | **<0.001** |
| **Medium** | -0.660 | 0.064 | -10.290 | 0.517 | [0.456, 0.586] | **<0.001** |
| **High** | -0.840 | 0.073 | -11.496 | 0.432 | [0.374, 0.498] | **<0.001** |
| **Very high** | -0.969 | 0.085 | -11.362 | 0.379 | [0.321, 0.448] | **<0.001** |
| Social cost category | | | | | | |
| Low cost | — | — | — | — | — | — |
| **High cost** | 0.460 | 0.104 | 4.424 | 1.585 | [1.292, 1.943] | **<0.001** |
| **Degree network mean** | -0.015 | 0.001 | -17.325 | 0.985 | [0.984, 0.987] | **<0.001** |
| Data record technique grouped | | | | | | |
| CMR | 1.003 | 0.525 | 1.910 | 2.727 | [0.974, 7.635] | 0.056 |
| **Focal sampling** | 1.325 | 0.256 | 5.187 | 3.764 | [2.281, 6.211] | **<0.001** |
| **Logger** | 2.308 | 0.433 | 5.333 | 10.056 | [4.306, 23.486] | **<0.001** |
| Observation | 0.269 | 0.305 | 0.884 | 1.309 | [0.721, 2.378] | 0.377 |
| Photographic survey | 0.271 | 0.796 | 0.340 | 1.311 | [0.275, 6.243] | 0.734 |
| **Scan/Instantaneous sampling** | 0.888 | 0.210 | 4.231 | 2.431 | [1.611, 3.669] | **<0.001** |
| **Video** | 1.100 | 0.352 | 3.128 | 3.006 | [1.508, 5.989] | **0.002** |
| Population type | | | | | | |

| **Fixed effects** | **Estimate** | **SE** | **z** | **OR** | **95% CI (OR)** | ***P*-value** |
| --- | --- | --- | --- | --- | --- | --- |
| Non-captive (wild/free/semi-ranging) | — | — | — | — | — | — |
| Captive | 0.015 | 0.189 | 0.080 | 1.015 | [0.702, 1.469] | 0.936 |
| Degree quintile × Social cost category | | | | | | |
| Low × High cost | 0.059 | 0.047 | 1.264 | 1.061 | [0.968, 1.163] | 0.206 |
| Medium × High cost | -0.070 | 0.053 | -1.319 | 0.932 | [0.840, 1.035] | 0.187 |
| **High × High cost** | -0.114 | 0.056 | -2.040 | 0.893 | [0.800, 0.996] | **0.041** |
| **Very high × High cost** | -0.203 | 0.064 | -3.147 | 0.816 | [0.720, 0.926] | **0.002** |
| Degree quintile × Population type | | | | | | |
| Low × Captive | -0.069 | 0.060 | -1.159 | 0.933 | [0.830, 1.049] | 0.246 |
| Medium × Captive | -0.038 | 0.072 | -0.528 | 0.963 | [0.836, 1.108] | 0.598 |
| High × Captive | 0.012 | 0.077 | 0.151 | 1.012 | [0.870, 1.176] | 0.880 |
| Very high × Captive | -0.026 | 0.089 | -0.294 | 0.974 | [0.818, 1.160] | 0.769 |

***Table S31.*** *Random effects from the Beta GLMM (Model 4). The model accounts for the non-independence of the data through a random intercept for Network ID (nesting individuals within specific study groups) and a random slope for degree nested within species. This random slope allows the relationship between degree and CV to vary across different taxa. Variance ($\sigma^2$) and Standard Deviation (SD) are reported for each component, alongside the correlation between the random intercept and the random slope for species.*

| **Group** | **Variance** | **SD** | **Corr** | | | |
| --- | --- | --- | --- | --- | --- | --- |
| Network ID (Intercept) | 0.121 | 0.348 | | | | |
| Species (Intercept; Very low) | 0.680 | 0.824 | | | | |
| Species (Low) | 0.049 | 0.222 | 0.00 | | | |
| Species (Medium) | 0.113 | 0.336 | -0.17 | 0.95 | | |
| Species (High) | 0.164 | 0.406 | -0.42 | 0.77 | 0.93 | |
| Species (Very high) | 0.231 | 0.481 | -0.43 | 0.77 | 0.92 | 0.99 |

***Table S32.*** *Post-hoc pairwise comparisons of degree quintiles within each behavioural cost category for top 3 partner proportion (TPP3), based on estimated marginal means from a beta model. Contrasts show differences between degree quintiles. Logit estimates ($\beta$), standard errors (SE), z-values, odds ratios (OR), 95% Confidence Intervals (CI), and P-values are shown. Odds ratios (OR) represent the multiplicative change in the odds of higher TPP3 between two degree quintiles, with values >1 indicating higher partner preference in the first quintile relative to the second. 95% confidence intervals (CI) were calculated using Wald approximations and then exponentiated onto the odds ratio scale. All comparisons are presented separately for low- and high-cost interactions. Results are averaged over the observed levels of data collection technique and population type, and random effects are accounted for in the model.*

| **Behavioural cost** | **Contrast** | **Estimate** | **SE** | **z** | **OR** | **95% CI (OR)** | ***P*-value** |
| --- | --- | --- | --- | --- | --- | --- | --- |
| **Low cost** | Very low - Low | 0.503 | 0.047 | 10.700 | 1.65 | [1.50, 1.81] | <0.0001 |
| | Very low - Medium | 0.679 | 0.062 | 11.001 | 1.97 | [1.74, 2.23] | <0.0001 |
| | Very low - High | 0.834 | 0.070 | 11.897 | 2.30 | [2.01, 2.63] | <0.0001 |

| | | | | | | | |
|---|---|---|---|---|---|---|---|
| | Very low - Very high | 0.982 | 0.082 | 11.939 | 2.67 | [2.26, 3.15] | <0.0001 |
| | Low - Medium | 0.176 | 0.033 | 5.372 | 1.19 | [1.12, 1.27] | <0.0001 |
| | Low - High | 0.331 | 0.054 | 6.159 | 1.39 | [1.25, 1.56] | <0.0001 |
| | Low - Very high | 0.479 | 0.062 | 7.685 | 1.61 | [1.42, 1.82] | <0.0001 |
| | Medium - High | 0.156 | 0.036 | 4.324 | 1.17 | [1.09, 1.26] | 0.0001 |
| | Medium - Very high | 0.304 | 0.046 | 6.613 | 1.36 | [1.24, 1.49] | <0.0001 |
| | High - Very high | 0.148 | 0.033 | 4.484 | 1.16 | [1.09, 1.24] | <0.0001 |
| **High cost** | Very low - Low | 0.444 | 0.042 | 10.691 | 1.56 | [1.44, 1.69] | <0.0001 |
| | Very low - Medium | 0.749 | 0.056 | 13.326 | 2.12 | [1.90, 2.36] | <0.0001 |
| | Very low - High | 0.948 | 0.065 | 14.596 | 2.58 | [2.28, 2.91] | <0.0001 |
| | Very low - Very high | 1.185 | 0.076 | 15.590 | 3.27 | [2.81, 3.80] | <0.0001 |
| | Low - Medium | 0.305 | 0.029 | 10.707 | 1.36 | [1.28, 1.45] | <0.0001 |
| | Low - High | 0.504 | 0.048 | 10.540 | 1.66 | [1.51, 1.82] | <0.0001 |
| | Low - Very high | 0.741 | 0.057 | 13.117 | 2.10 | [1.89, 2.33] | <0.0001 |
| | Medium - High | 0.200 | 0.032 | 6.282 | 1.22 | [1.14, 1.30] | <0.0001 |
| | Medium - Very high | 0.437 | 0.040 | 10.920 | 1.55 | [1.44, 1.68] | <0.0001 |
| | High - Very high | 0.237 | 0.028 | 8.407 | 1.27 | [1.20, 1.34] | <0.0001 |

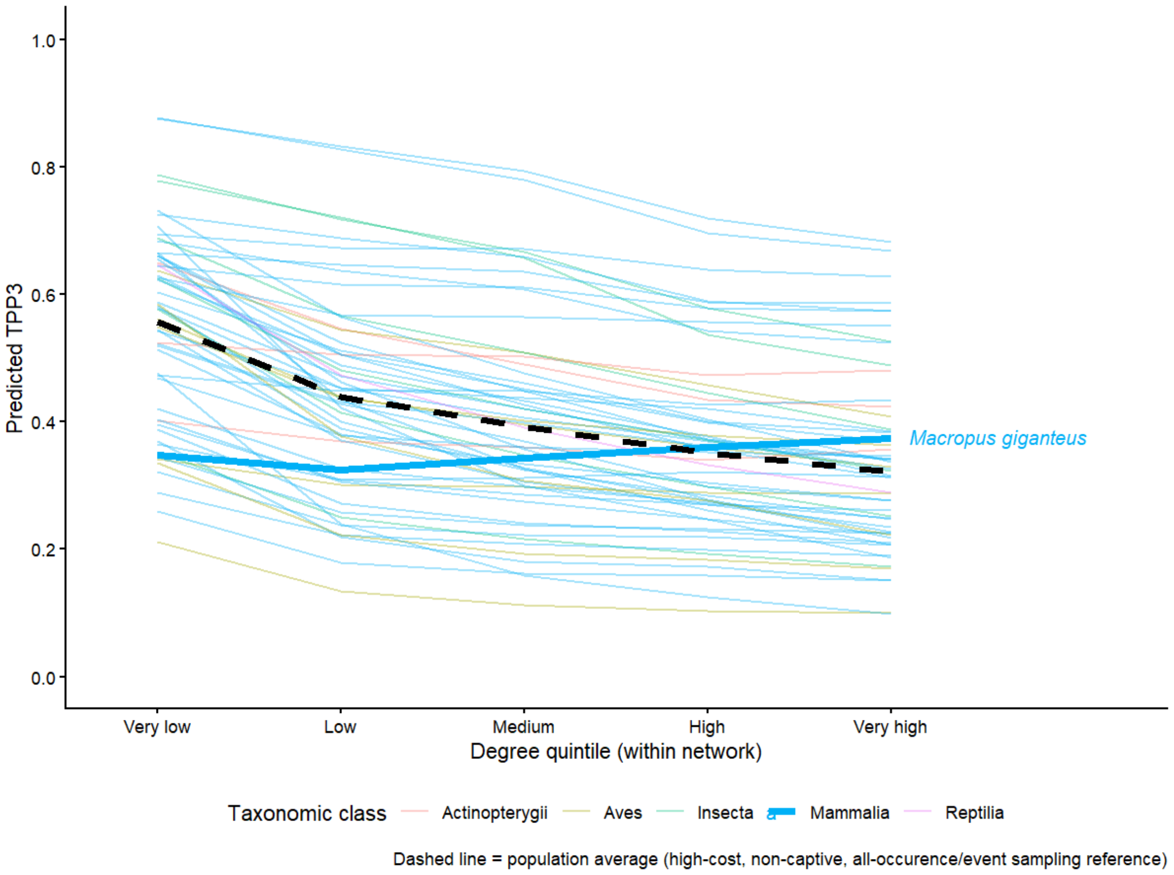



***Figure S11.*** *Species-level trajectories in top 3 partner proportion (TPP3) across degree quintiles, from the beta GLMM (Model 4). Each line represents one species, showing the predicted proportion of social investment directed towards an individual's top three partners (TPP3) from the lowest (Q1, very low) to the highest (Q5, very high) within-network degree quintile. Lines are coloured by taxonomic class. The dashed black line shows the population average trajectory. The bold line indicates Macropus giganteus, the only species showing an increasing TPP3 with degree, counter to the population-level trend. Predictions are conditional on high-cost behaviours, non-captive populations, and all-occurrence/event sampling (reference categories), and are derived by combining*

*population-level fixed effects with species-level random effects from the model. Full predicted TPP3 values for all species at each quintile are provided in Table S29.*

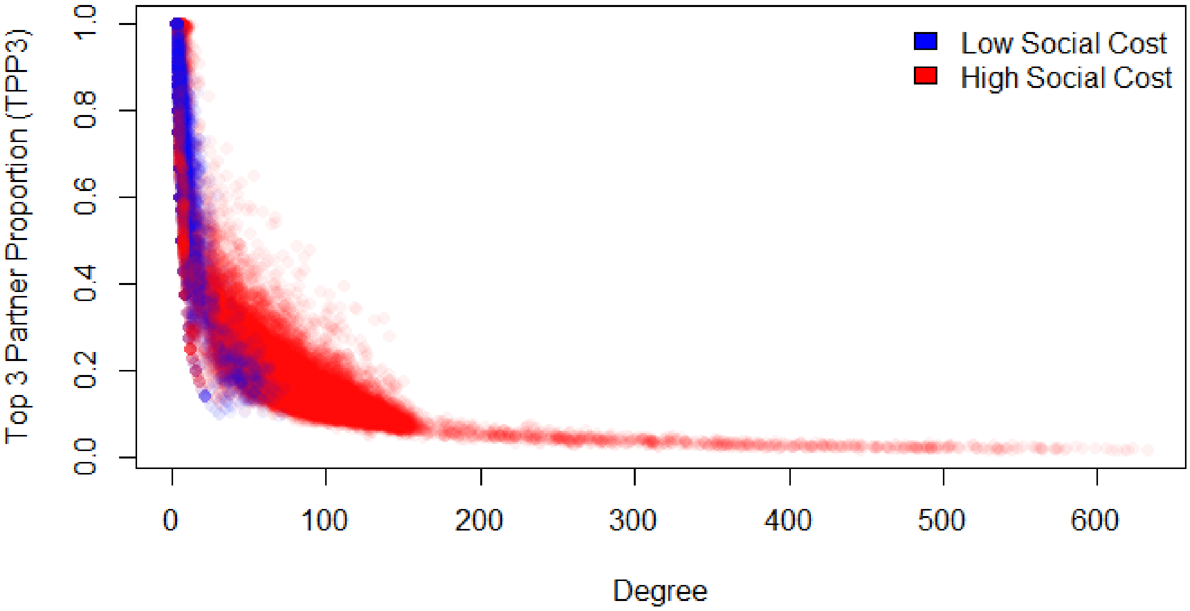


***Figure S12.*** *Relationship between Degree and Top 3 Partner Proportion (TPP3) for all individuals in the final dataset (n = 32,927 individuals, 661 networks, 63 species). Datapoints are coloured by behavioural cost: low-cost behaviours in blue (n = 29,026 individuals), high-cost behaviours in red (n = 4,649 individuals). The strongly non-linear relationship between degree and TPP3 largely reflects a mathematical constraint whereby TPP3 is bounded below by* $3/k$ *(where* $k$ *is degree), such that individuals with fewer partners are mathematically constrained to have higher TPP3 values regardless of social preferences. Given this non-linear pattern and shape of the degree-TPP3 distribution, we categorised within-network centred degree into five quintiles (Q1-Q5; Q1 represented individuals in the lowest 20% of degree values within their network and Q5 represented those in the highest 20%) to allow comparisons among individuals occupying similar relative positions within their network. Using quintiles also ensured balanced sample sizes and coverage across categories, improving statistical power to detect differences across all degree values*

### S.13 Model 5 - TPP3 (SD)

Response variable: Top 3 partner proportion (TPP3)

Family: Beta regression (logit link)

Sample size: N = 32,130 individuals from 627 networks

Full model specification:

TPP3 ~ Degree (SD) × Behavioural cost category +

Degree network mean +

Data record technique (grouped) +

Degree (SD) × Population type +

(1 | Network ID) +

(Degree (SD) | Species)

***Table S33.*** *Sample size for Model 5. Numbers represent the number of individuals within each category. Standard deviations categories were calculated within each network by standardising an individuals degree relative to the network mean and standard deviation. Very low: < -2 SD; Low: -2 to -1 SD; Medium: -1 to +1 SD; High: +1 to +2 SD; Very high: > +2 SD.*

| | Very low<br>(< -2 SD) | Low<br>(-2 to -1 SD) | Medium<br>(-1 to +1 SD) | High<br>(+1 to +2 SD) | Very high<br>(> +2 SD) |
|---|---|---|---|---|---|
| **Individuals (n)** | 1404 | 3014 | 23723 | 3822 | 167 |

***Table S34.*** *Variance Inflation Factors (VIFs) for fixed effects predictors in Model 5. VIFs assess multicollinearity among predictor variables. All adjusted VIFs are below our threshold of 5.00, except degree centred SD × behavioural cost category which is inflated to 5.76 but this is common in interaction terms.*

| Term | VIF | VIF 95% CI | adj. VIF | Tolerance | Tolerance 95% CI |
|---|---|---|---|---|---|
| Behavioural cost category | 3.08 | [3.02, 3.14] | 1.76 | 0.32 | [0.32, 0.33] |
| Degree network mean | 1.10 | [1.09, 1.11] | 1.05 | 0.91 | [0.90, 0.92] |
| Data record technique grouped | 3.82 | [3.75, 3.89] | 1.95 | 0.26 | [0.26, 0.27] |
| Population type | 3.75 | [3.68, 3.82] | 1.94 | 0.27 | [0.26, 0.27] |
| Degree centred SD | 27.92 | [27.33, 28.53] | 1.52 | 0.04 | [0.04, 0.04] |
| Degree centred SD × Behavioural cost category | 33.15 | [32.44, 33.87] | 5.76 | 0.03 | [0.03, 0.03] |
| Degree centred SD × Population type | 16.67 | [16.32, 17.03] | 4.08 | 0.06 | [0.06, 0.06] |

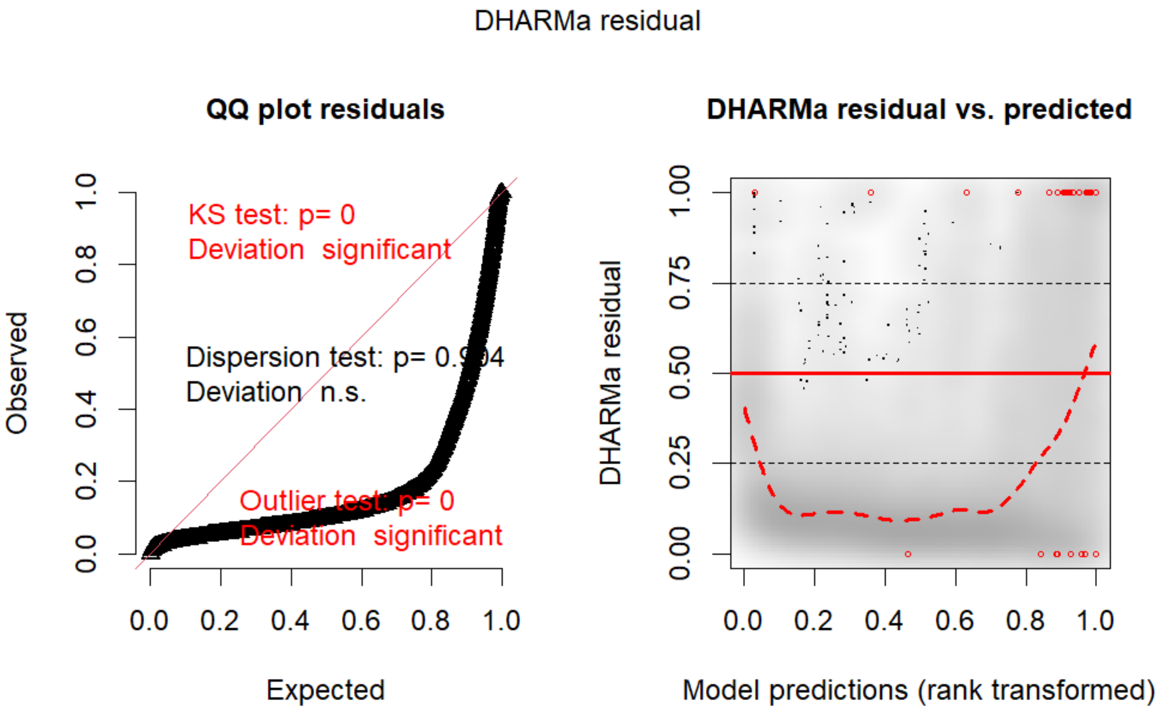



***Figure S13**. DHARMa plots for Model 5. Model diagnostics indicated a significant deviation from residual uniformity (KS Test, $p < 0.001$), suggesting imperfect model fit. However, there was no evidence of overdispersion ($p = 0.904$) or zero-inflation ($p = 1$), and the*

*observed frequency of outliers was lower than expected. These results suggest that, despite some deviation from distributional assumptions, the model provides a reasonable approximation of the data.*

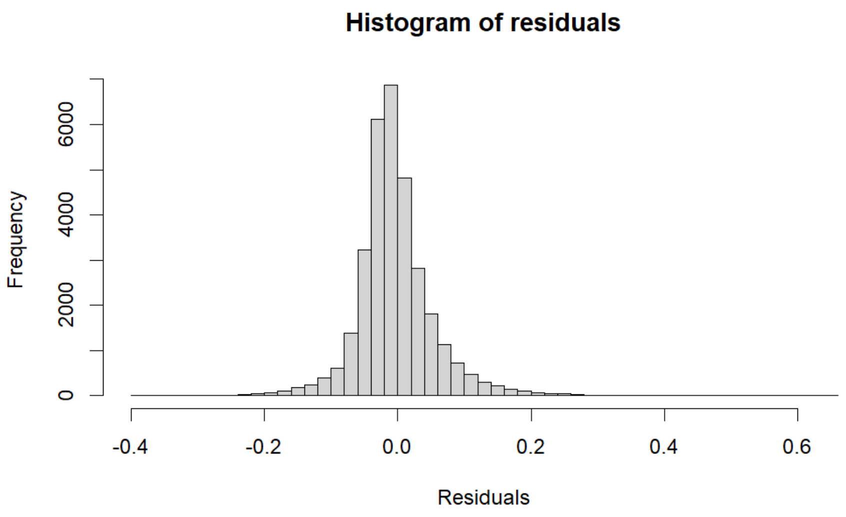


***Figure S14.** Histogram of residuals for Model 5.*

***Table S35.** Fixed effects from the Beta GLMM (Model 5) based on 32,130 individuals from 627 networks across 55 species. Degree was centred within each network, then standardised (mean = 0, SD = 1), and divided into 5 standard deviation categories (Very low: < -2 SD; Low: -2 to -1 SD; Medium: -1 to +1 SD; High: +1 to +2 SD; Very high: > +2 SD). Degree network mean represents the network-level average degree. Data record technique was included as a categorical predictor with 9 levels (see Section S7 for groupings). Logit estimates ($\beta$), standard errors (SE), z-values, odds ratios (OR), 95% Confidence Intervals (CI), and P-values are shown. Significant effects ($P < 0.05$) are indicated in bold. Odds ratios (OR) represent the multiplicative change in odds of high TPP3 for a one-unit increase in the predictor; OR >1 indicates increased concentration (more selective investment in top three partners). 95% confidence intervals (CI) were calculated using Wald approximations and then exponentiated onto the odds ratio scale. Reference categories: Behavioural cost = High, Population type = Non-captive (wild/free-ranging/semi-ranging), Data record technique = All occurrence/event sampling. The data collection technique ‘unspecified’ was excluded due to lack of informative categorisation and low sample size ($n = 8$ networks).*

| Fixed effects | Estimate | SE | z | OR | 95% CI (OR) | *P*-value |
|---|---|---|---|---|---|---|
| **(Intercept)** | 0.939 | 0.303 | 3.097 | 2.557 | [1.412, 4.630] | **0.002** |
| Degree centred scaled | | | | | | |
| Very low | — | — | — | — | — | — |
| **Low** | -0.551 | 0.165 | -3.339 | 0.577 | [0.417, 0.797] | **<0.001** |
| **Medium** | -1.391 | 0.182 | -7.649 | 0.249 | [0.174, 0.356] | **<0.001** |
| **High** | -1.863 | 0.187 | -9.947 | 0.155 | [0.108, 0.224] | **<0.001** |
| **Very high** | -2.248 | 0.202 | -11.103 | 0.106 | [0.071, 0.157] | **<0.001** |
| Behavioural cost category | | | | | | |
| Low cost | — | — | — | — | — | — |
| High cost | 0.138 | 0.166 | 0.831 | 1.148 | [0.829, 1.588] | 0.406 |
| **Degree network mean** | -0.014 | 0.001 | -16.492 | 0.986 | [0.984, 0.987] | **<0.001** |
| Data record technique grouped | | | | | | |

| Fixed effects | Estimate | SE | z | OR | 95% CI (OR) | *P*-value |
|---|---|---|---|---|---|---|
| **CMR** | 1.399 | 0.488 | 2.869 | 4.051 | [1.558, 10.533] | **0.004** |
| **Focal sampling** | 1.156 | 0.259 | 4.463 | 3.177 | [1.912, 5.278] | **<0.001** |
| **Logger** | 2.051 | 0.415 | 4.944 | 7.779 | [3.450, 17.543] | **<0.001** |
| Observation | 0.541 | 0.291 | 1.859 | 1.718 | [0.971, 3.040] | 0.063 |
| Photographic survey | 0.984 | 0.836 | 1.177 | 2.674 | [0.520, 13.765] | 0.239 |
| **Scan/Instantaneous sampling** | 0.847 | 0.217 | 3.907 | 2.332 | [1.525, 3.565] | **<0.001** |
| **Video** | 1.225 | 0.333 | 3.678 | 3.404 | [1.772, 6.540] | **<0.001** |
| Population type | | | | | | |
| Non-captive (wild/free/semi-ranging) | — | — | — | — | — | — |
| Captive | -0.057 | 0.240 | -0.237 | 0.945 | [0.591, 1.511] | 0.813 |
| Degree centred SD × behavioural cost category | | | | | | |
| **Low × High cost** | 0.347 | 0.149 | 2.329 | 1.414 | [1.056, 1.894] | **0.020** |
| **Medium × High cost** | 0.345 | 0.156 | 2.204 | 1.412 | [1.039, 1.918] | **0.028** |
| High × High cost | 0.312 | 0.161 | 1.941 | 1.366 | [0.997, 1.872] | 0.052 |
| **Very high × High cost** | 0.467 | 0.172 | 2.711 | 1.594 | [1.138, 2.234] | **0.007** |
| Degree centred SD × Population type | | | | | | |
| Low × Captive | -0.041 | 0.155 | -0.263 | 0.960 | [0.709, 1.300] | 0.792 |
| Medium × Captive | 0.071 | 0.183 | 0.391 | 1.074 | [0.751, 1.537] | 0.696 |
| High × Captive | 0.032 | 0.184 | 0.175 | 1.033 | [0.720, 1.480] | 0.861 |
| Very high × Captive | 0.072 | 0.207 | 0.350 | 1.075 | [0.717, 1.612] | 0.726 |

***Table S36.*** *Random effects for the Beta model (Model 5). The model accounts for the non-independence of the data through a random intercept for Network ID (nesting individuals within specific study groups) and a random slope for degree nested within species. This random slope allows the relationship between degree and CV to vary across different taxa. Variance ($\sigma^2$) and Standard Deviation (SD) are reported for each component, alongside the correlation between the random intercept and the random slope for species.*

| Group | Variance | SD | Corr | | |
|---|---|---|---|---|---|
| Network ID (Intercept) | 0.1330 | 0.3647 | | | |
| Species (Intercept; Very low) | 0.7815 | 0.8840 | | | |
| Species (Low) | 0.1493 | 0.3864 | -0.13 | | |
| Species (Medium) | 0.3840 | 0.6196 | -0.49 | 0.80 | |
| Species (High) | 0.4347 | 0.6593 | -0.62 | 0.55 | 0.91 |

| | | | | | | |
|---|---|---|---|---|---|---|
| Species (Very high) | 0.4735 | 0.6881 | -0.76 | 0.56 | 0.92 | 0.92 |

***Table S37.*** *Post-hoc pairwise comparisons of standard deviation degree categories within each behavioural cost category for top 3 partner proportion (TPP3), based on estimated marginal means from a beta model. Contrasts show differences between standard deviation categories. Logit estimates ($\beta$), standard errors (SE), z-values, odds ratios (OR), 95% Confidence Intervals (CI), and P-values are shown. Odds ratios (OR) represent the multiplicative change in the odds of higher TPP3 between two degree quintiles, with values >1 indicating higher partner preference in the first quintile relative to the second. 95% confidence intervals (CI) were calculated using Wald approximations and then exponentiated onto the odds ratio scale. All comparisons are presented separately for low- and high-cost interactions. Results are averaged over the observed levels of data collection technique and population type, and random effects are accounted for in the model.*

| Behavioural Cost Category | Contrast | Estimate | SE | z | OR | 95% CI (OR) | *P*-value |
|---|---|---|---|---|---|---|---|
| **Low cost** | Very low - Low | 0.571 | 0.1450 | 3.929 | 1.77 | [1.33, 2.35] | 0.0008 |
| | Very low - Medium | 1.355 | 0.1620 | 8.375 | 3.88 | [2.82, 5.33] | <0.0001 |
| | Very low - High | 1.847 | 0.1680 | 11.011 | 6.34 | [4.56, 8.81] | <0.0001 |
| | Very low - Very high | 2.212 | 0.1820 | 12.159 | 9.13 | [6.39, 13.03] | <0.0001 |
| | Low - Medium | 0.784 | 0.0732 | 10.705 | 2.19 | [1.90, 2.52] | <0.0001 |
| | Low - High | 1.276 | 0.1020 | 12.570 | 3.58 | [2.93, 4.37] | <0.0001 |
| | Low - Very high | 1.641 | 0.1180 | 13.928 | 5.16 | [4.10, 6.49] | <0.0001 |
| | Medium - High | 0.492 | 0.0585 | 8.418 | 1.64 | [1.47, 1.84] | <0.0001 |
| | Medium - Very high | 0.857 | 0.0769 | 11.149 | 2.36 | [2.03, 2.74] | <0.0001 |
| | High - Very high | 0.365 | 0.0875 | 4.177 | 1.44 | [1.22, 1.71] | 0.0003 |
| **High cost** | Very low - Low | 0.224 | 0.1180 | 1.907 | 1.25 | [0.99, 1.57] | 0.3135 |
| | Very low - Medium | 1.010 | 0.1360 | 7.421 | 2.75 | [2.10, 3.60] | <0.0001 |
| | Very low - High | 1.535 | 0.1400 | 10.926 | 4.64 | [3.53, 6.09] | <0.0001 |
| | Very low - Very high | 1.746 | 0.1480 | 11.760 | 5.73 | [4.29, 7.65] | <0.0001 |
| | Low - Medium | 0.786 | 0.0669 | 11.738 | 2.19 | [1.92, 2.49] | <0.0001 |
| | Low - High | 1.311 | 0.0914 | 14.334 | 3.71 | [3.10, 4.44] | <0.0001 |
| | Low - Very high | 1.521 | 0.1060 | 14.409 | 4.58 | [3.72, 5.63] | <0.0001 |
| | Medium - High | 0.525 | 0.0494 | 10.620 | 1.69 | [1.53, 1.86] | <0.0001 |
| | Medium - Very high | 0.736 | 0.0622 | 11.834 | 2.09 | [1.85, 2.35] | <0.0001 |
| | High - Very high | 0.211 | 0.0697 | 3.026 | 1.24 | [1.08, 1.42] | 0.0209 |

***Table S38.*** *Complete post-hoc pairwise comparisons for data collection technique from Model 5. Estimated marginal means were calculated for all nine levels of data collection technique using the emmeans package with Tukey adjustment for multiple comparisons. Estimates represent differences in predicted log-odds of top 3 partner proportion (TPP3) between data recording methods, holding all other predictors at their mean values. OR = odds ratio. Positive estimates indicate the first method is associated with higher predicted TPP3 than the second method. 95% confidence intervals (CI) were calculated using Wald approximations on the log-scale and exponentiated onto the odds ratio scale. Comparisons involving ‘Unspecified’ were excluded due to lack of informative categorisation* *and low sample size (n = 8 networks). Results are marginalised over the observed distribution of other covariates and averaged across random effects.*

| Contrast | Estimate | SE | z | OR | 95% CI (OR) | *P*-value |
|---|---|---|---|---|---|---|
| All-occurrence/event sampling - CMR | -1.3989 | 0.488 | -2.869 | 0.25 | [0.10, 0.65] | 0.0963 |
| **All-occurrence/event sampling - Focal sampling** | -1.1559 | 0.259 | -4.463 | 0.31 | [0.19, 0.52] | **0.0003** |
| **All-occurrence/event sampling - Logger** | -2.0515 | 0.415 | -4.944 | 0.13 | [0.06, 0.29] | **<0.0001** |
| All-occurrence/event sampling - Observation | -0.5413 | 0.291 | -1.859 | 0.58 | [0.33, 1.02] | 0.6419 |
| All-occurrence/event sampling – Photographic survey | -0.9837 | 0.836 | -1.177 | 0.37 | [0.07, 1.91] | 0.9615 |
| **All-occurrence/event sampling - Scan/Instantaneous sampling** | -0.8466 | 0.217 | -3.907 | 0.43 | [0.28, 0.65] | **0.0030** |
| **All-occurrence/event sampling - Video** | -1.2251 | 0.333 | -3.678 | 0.29 | [0.15, 0.56] | **0.0073** |
| CMR - Focal sampling | 0.2430 | 0.446 | 0.544 | 1.28 | [0.53, 3.06] | 0.9998 |
| CMR - Logger | -0.6526 | 0.523 | -1.248 | 0.52 | [0.19, 1.45] | 0.9458 |
| CMR - Observation | 0.8576 | 0.482 | 1.780 | 2.36 | [0.92, 6.08] | 0.6955 |
| CMR – Photographic survey | 0.4152 | 0.906 | 0.458 | 1.51 | [0.26, 8.90] | 0.9999 |
| CMR - (Scan/Instantaneous sampling) | 0.5523 | 0.450 | 1.226 | 1.74 | [0.72, 4.19] | 0.9510 |
| CMR - Video | 0.1738 | 0.491 | 0.354 | 1.19 | [0.45, 3.10] | 1.0000 |
| Focal sampling - Logger | -0.8956 | 0.379 | -2.363 | 0.41 | [0.19, 0.87] | 0.3047 |
| Focal sampling - Observation | 0.6146 | 0.247 | 2.484 | 1.85 | [1.14, 2.99] | 0.2394 |
| Focal sampling – Photographic survey | 0.1722 | 0.818 | 0.211 | 1.19 | [0.24, 5.88] | 1.0000 |
| Focal sampling - (Scan/Instantaneous sampling) | 0.3093 | 0.176 | 1.759 | 1.36 | [0.96, 1.92] | 0.7097 |
| Focal sampling - Video | -0.0692 | 0.304 | -0.228 | 0.93 | [0.51, 1.68] | 1.0000 |
| **Logger - Observation** | 1.5102 | 0.421 | 3.587 | 4.53 | [1.99, 10.32] | **0.0101** |
| Logger – Photographic survey | 1.0678 | 0.874 | 1.222 | 2.91 | [0.53, 15.94] | 0.9518 |
| Logger - (Scan/Instantaneous sampling) | 1.2049 | 0.391 | 3.082 | 3.34 | [1.55, 7.21] | 0.0530 |
| Logger - Video | 0.8264 | 0.440 | 1.876 | 2.28 | [0.96, 5.43] | 0.6301 |
| Observation – Photographic survey | -0.4424 | 0.839 | -0.528 | 0.64 | [0.12, 3.30] | 0.9999 |
| Observation - (Scan/Instantaneous sampling) | -0.3053 | 0.237 | -1.290 | 0.74 | [0.46, 1.18] | 0.9345 |
| Observation - Video | -0.6838 | 0.333 | -2.055 | 0.50 | [0.26, 0.96] | 0.5048 |
| Photographic survey - (Scan/Instantaneous sampling) | 0.1371 | 0.816 | 0.168 | 1.15 | [0.23, 5.71] | 1.0000 |

| | | | | | | |
|---|---|---|---|---|---|---|
| Photographic survey - Video | -0.2414 | 0.854 | -0.283 | 0.79 | [0.15, 4.23] | 1.0000 |
| (Scan/Instantaneous sampling) - Video | -0.3785 | 0.283 | -1.340 | 0.68 | [0.39, 1.19] | 0.9195 |

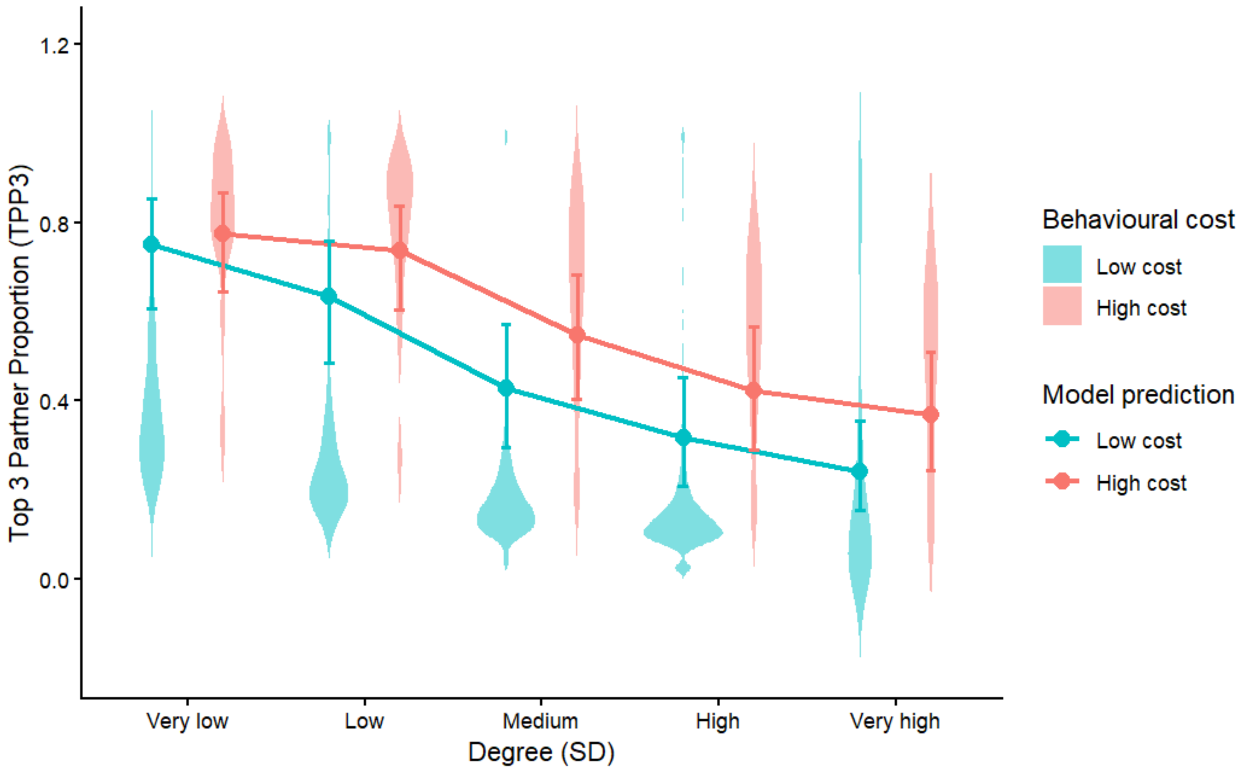



***Figure S15.*** *Relationship between degree and top 3 partner proportion (TPP3) across behavioural cost categories, based on the beta GLMM (Model 4). Violin plots show the distribution of TPP3 across each degree standard deviation category separated by low-cost (blue) and high-cost (red) behaviours. Points and lines indicate model-predicted means from a beta regression, with error bars indicating 95% confidence intervals. Predictions are marginalised over the observed distribution of covariates (including data collection technique, population type and network-level degree) and averaged across random effects of species and networks.*

### S.14 Robustness analysis: Camponotus fellah excluded

To assess whether the high number (244) of *Camponotus fellah* networks were unduly influencing our results, we reran Models 1, 3 and 4 excluding all *C. fellah* individuals.

The core findings of all three models were robust to this exclusion. For the strength model (Model 1; $n = 8,369$), the strong positive relationship between degree and strength was essentially unchanged ($\beta = 0.638$, $t = 20.67$, $p < 0.001$), and the interaction between degree and social cost category remained non-significant ($\beta = -0.018$, $t = -0.511$, $p = 0.609$.

For the CV model (Model 3) the positive effect of degree on CV was retained ($\beta = 0.045$, $t = 2.47$, $p = 0.016$), and the negative effect of non-captive population type on baseline CV was preserved ($\beta = -0.155$, $t = -2.60$, $p = 0.010$). However, the interaction between degree and social cost category was attenuated to marginal non-significance upon exclusion of *C. fellah* ($\beta = -0.030$, $t = -1.78$, $p = 0.076$, compared to $\beta = -0.050$, $p < 0.001$ in the main analysis), suggesting that *C. fellah* networks contribute to the difference in degree–CV slopes between cost categories. Nonetheless, the direction of the effect was preserved, with the low-cost slope remaining shallower than the high-cost slope.

For the TPP3 quintile model (Model 4; $n = 6,855$), the significant decline in investment concentration across degree quintiles was fully preserved (all quintiles 2–5: $p < 0.001$), as was the significant main effect of high social cost on TPP3 ($\beta = 0.370$, $z = 2.93$, $p = 0.003$). The significant interaction at the highest degree quintile was slightly attenuated but remained significant (quintile 5 × high cost: $\beta = -0.186$, $z = -2.37$, $p = 0.018$ vs $p$

= 0.002 in the main model). Overall, these results indicate that the principal findings reported here are robust to the exclusion of *C. fellah*.

### S.15 Average effect of data collection technique

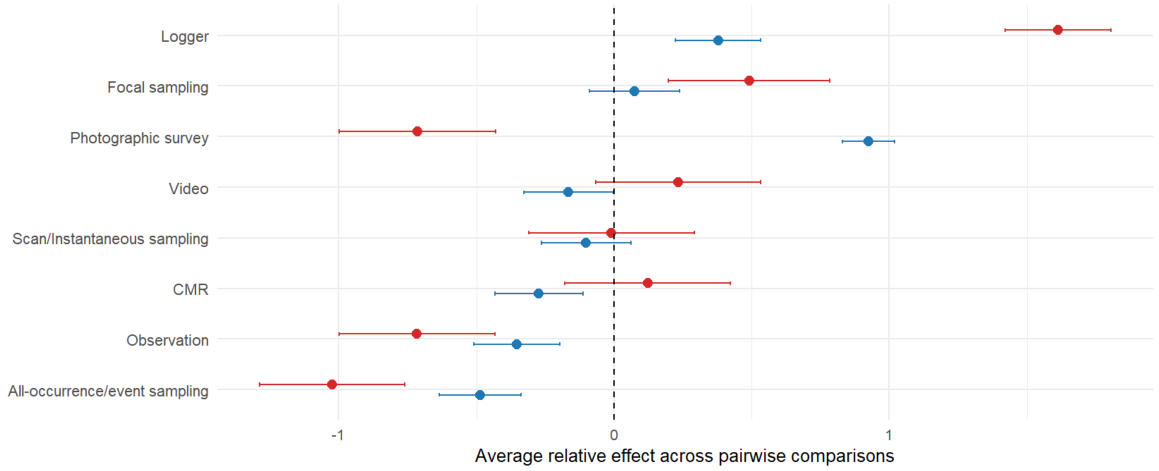


***Figure S16.*** *Average relative effect of data collection technique on relationship quality measures across pairwise comparisons, from Model 3 (CV; blue) and Model 4 (TPP3; red). Points represent the average estimated effect of each recording technique relative to all other techniques across pairwise post-hoc comparisons (Tukey's HSD), with error bars indicating 95% confidence intervals. Positive values indicate that a technique produces higher average CV or TPP3 relative to other methods; negative values indicate lower estimates. The dashed vertical line at zero indicates no average difference relative to other recording techniques. Results are averaged over the observed distribution of other model covariates. Note that the direction and magnitude of effects differ between models, reflecting the fact that CV and TPP3 capture different dimensions of social quality and may respond differently to variation in sampling method. However, loggers consistently showed the highest average effect estimates and all-occurrence/event sampling the lowest across both models.*

### S.16 Reference list


Anderson, B. S., Butts, C., & Carley, K. (1999). The interaction of size and density with graph-level indices. In Social Networks (Vol. 21). www.elsevier.comrlocatersocnet

Arak, A. (1988). Behavioral Ecology and Sociobiology Female mate selection in the natterjack toad: active choice or passive attraction? In Behav Ecol Sociobiol (Vol. 22).

Atton, N., Galef, B. J., Hoppitt, W., Webster, M. M., & Laland, K. N. (2014). Familiarity affects social network structure and discovery of prey patch locations in foraging stickleback shoals. Proceedings of the Royal Society B: Biological Sciences, 281(1789), 20140579. https://doi.org/10.1098/rspb.2014.0579

Balasubramaniam, K., Beisner, B., Guan, J., Vandeleest, J., Fushing, H., Atwill, E., & McCowan, B. (2018). Social network community structure and the contact-mediated sharing of commensal E. coli among captive rhesus macaques (Macaca mulatta). PeerJ, 2018(1). https://doi.org/10.7717/peerj.4271

Carter, G. G., & Wilkinson, G. S. (2013). Food sharing in vampire bats: Reciprocal help predicts donations more than relatedness or harassment. Proceedings of the Royal Society B: Biological Sciences, 280(1753). https://doi.org/10.1098/rspb.2012.2573

Christensen, C., Bracken, A. M., O'Riain, M. J., Heistermann, M., King, A. J., & Fürtbauer, I. (2024). More allogrooming is followed by higher physiological stress in wild female baboons. Biology Letters, 20(8). https://doi.org/10.1098/rsbl.2024.0163

Collier, M., Albery, G. F., McDonald, G. C., & Bansal, S. (2022). Pathogen transmission modes determine contact network structure, altering other pathogen characteristics. Proceedings of the Royal Society B: Biological Sciences, 289(1989). https://doi.org/10.1098/rspb.2022.1389

De Moor, D., & Brent, L. J. N. (2025). Quality, quantity, and the adaptive function of social relationships. In Trends in Ecology and Evolution (Vol. 40, Number 12, pp. 1199–1211). Elsevier Ltd. https://doi.org/10.1016/j.tree.2025.09.004

de Silva, S., Schmid, V., & Wittemyer, G. (2017). Fission–fusion processes weaken dominance networks of female Asian elephants in a productive habitat. *Behavioral Ecology, 28*(1), 243–252. https://doi.org/10.1093/beheco/arw153

Dragić, N., Keynan, O., & Ilany, A. (2021). Multilayer social networks reveal the social complexity of a cooperatively breeding bird. IScience, 24(11). https://doi.org/10.1016/j.isci.2021.103336

Dunbar, R. I. M. (1991). Functional significance of grooming in primates. https://doi.org/https://doi.org/10.1159/000156574

Dunbar, R. I. M. (1992). Neocortex size as a constraint on group size in primates. Journal of Human Evolution, 22(6), 469–493. https://doi.org/10.1016/0047-2484(92)90081-J

Farine, D. R., & Whitehead, H. (2015). Constructing, conducting and interpreting animal social network analysis. Journal of Animal Ecology, 84(5), 1144–1163. https://doi.org/10.1111/1365-2656.12418

Faust, K. (2006). Comparing Social Networks: Size, Density, and Local Structure. In Metodološki zvezki (Vol. 3, Number 2).

Fedurek, P., McFarland, R., Majolo, B., & Lehmann, J. (2022). Social responses to the natural loss of individuals in Barbary macaques. Mammalian Biology, 102(4), 1249–1266. https://doi.org/10.1007/s42991-022-00283-x

Fisher, D. N., Rodríguez-Muñoz, R., & Tregenza, T. (2016). Comparing pre-and postcopulatory mate competition using social network analysis in wild crickets. Behavioral Ecology, 27(3), 912–919. https://doi.org/10.1093/beheco/arv236

Formica, V. A., Wood, C. W., Cook, P., & Brodie, E. D. III. (2016). Consistency of animal social networks after disturbance. *Behavioral Ecology, 28*(1), 85–93. https://doi.org/10.1093/beheco/arw128

Franz, M., Altmann, J., & Alberts, S. C. (2015). Knockouts of high-ranking males have limited impact on baboon social networks HHS Public Access. In Curr Zool (Vol. 61, Number 1).

Freeberg, T. M., Dunbar, R. I. M., & Ord, T. J. (2012). Social complexity as a proximate and ultimate factor in communicative complexity. In Philosophical Transactions of the Royal Society B: Biological Sciences (Vol. 367, Number 1597, pp. 1785–1801). Royal Society. https://doi.org/10.1098/rstb.2011.0213

Fürtbauer, I., Shergold, C., Christensen, C., Bracken, A. M., Heistermann, M., Papadopoulou, M., O'Riain, M. J., & King, A. J. (2024). Linking energy availability, movement and sociality in a wild primate (Papio ursinus). Philosophical Transactions of the Royal Society B: Biological Sciences, 379(1916). https://doi.org/10.1098/rstb.2022.0466

Gazda, S., Iyer, S., Killingback, T., Connor, R., & Brault, S. (2015). The importance of delineating networks by activity type in bottlenose dolphins (Tursiops truncatus) in Cedar Key, Florida. Royal Society Open Science, 2(3). https://doi.org/10.1098/rsos.140263

Geissinger, E. A., Khoo, C. L. L., Richmond, I. C., Faulkner, S. J. M., & Schneider, D. C. (2022). A case for beta regression in the natural sciences. Ecosphere, 13(2), e3940. https://doi.org/10.1002/ecs2.3940

Grant, T. R. (1973). Dominance and association among members of a captive and a free-ranging group of grey kangaroos (*Macropus giganteus*). *Animal Behaviour, 21*(3), 449–456. https://doi.org/10.1016/S0003-3472(73)80063-4

Griffin, R. H., & Nunn, C. L. (2012). Community structure and the spread of infectious disease in primate social networks. Evolutionary Ecology, 26(4), 779–800. https://doi.org/10.1007/s10682-011-9526-2

Harris, T. R., & Chapman, C. A. (2007). Variation in diet and ranging of black and white colobus monkeys in Kibale National Park, Uganda. Primates, 48(3), 208–221. https://doi.org/10.1007/s10329-006-0036-8

Keynan, O., Ridley, A. R., & Lotem, A. (2015). Social foraging strategies and acquisition of novel foraging skills in cooperatively breeding Arabian babblers. Behavioral Ecology, 26(1), 207–214. https://doi.org/10.1093/beheco/aru181

Kurvers, R. H. J. M., Adamczyk, V. M. A. P., Kraus, R. H. S., Hoffman, J. I., van Wieren, S. E., van der Jeugd, H. P., Amos, W., Prins, H. H. T., & Jonker, R. M. (2013). Contrasting context dependence of familiarity and kinship in animal social networks. Animal Behaviour, 86(5), 993–1001. https://doi.org/10.1016/j.anbehav.2013.09.001

LeBoeuf, A. C. (2017). Trophallaxis. Current Biology, 27(24), R1299–R1300. https://doi.org/10.1016/j.cub.2017.10.047

Levin, I. I., Zonana, D. M., Fosdick, B. K., Song, S. J., Knight, R., & Safran, R. J. (2016). Stress response, gut microbial diversity and sexual signals correlate with social interactions. Biology Letters, 12(6). https://doi.org/10.1098/rsbl.2016.0352

Lott, D. F. (1979). Dominance Relations and Breeding Rate in Mature Male American Bison. Zeitschrift Für Tierpsychologie, 49(4), 418–432. https://doi.org/10.1111/j.1439-0310.1979.tb00302.x

Maguire, S. M., DeAngelis, R., Dijkstra, P. D., Jordan, A., & Hofmann, H. A. (2021). Social network dynamics predict hormone levels and behavior in a highly social cichlid fish. Hormones and Behavior, 132. https://doi.org/10.1016/j.yhbeh.2021.104994

McDonald, G. C., Spurgin, L. G., Fairfield, E. A., Richardson, D. S., & Pizzari, T. (2017). Pre- and postcopulatory sexual selection favor aggressive, young males in polyandrous groups of red junglefowl. Evolution, 71(6), 1653–1669. https://doi.org/10.1111/evo.13242

Mersch, D. P., Crespi, A., & Keller, L. (2013). Tracking Individuals Shows Spatial Fidelity Is a Key Regulator of Ant Social Organization. Science, 340(6136), 1090–1093. https://doi.org/10.1126/science.1234316

Pereira, A. S., Rebelo, I. D., Casanova, C., Lee, P. C., & Louca, V. (2020). The multidimensionality of female mandrill sociality-A dynamic multiplex network approach. PLoS ONE, 15(4). https://doi.org/10.1371/journal.pone.0230942

Pröhl, H., & Hodl, W. (1999). Parental investment, potential reproductive rates, and mating system in the strawberry dart-poison frog, Dendrobates pumilio. Behavioral Ecology and Sociobiology, 46, 215–220. https://doi.org/10.1007/s002650050612

Puga-Gonzalez, I., Ostner, J., Schülke, O., Sosa, S., Thierry, B., & Sueur, C. (2018). Mechanisms of reciprocity and diversity in social networks: A modeling and comparative approach. Behavioral Ecology, 29(3), 745–760. https://doi.org/10.1093/beheco/ary034

Quevillon, L. E., Hanks, E. M., Bansal, S., & Hughes, D. P. (2015). Social, spatial, and temporal organization in a complex insect society. Scientific Reports, 5. https://doi.org/10.1038/srep13393

Rimbach, R., Bisanzio, D., Galvis, N., Link, A., Di Fiore, A., & Gillespie, T. R. (2015). Brown spider monkeys (Ateles hybridus): a model for differentiating the role of social networks and physical contact on parasite transmission dynamics. Philosophical Transactions of the Royal Society B: Biological Sciences, 370(1669), 20140110. https://doi.org/10.1098/rstb.2014.0110

Rocha, L. E. C., Ryckebusch, J., Schoors, K., & Smith, M. (2021). The scaling of social interactions across animal species. Scientific Reports, 11(1). https://doi.org/10.1038/s41598-021-92025-1

Rood, J. P. (1990). Group size, survival, reproduction, and routes to breeding in dwarf mongooses. Animal Behaviour, 39(3), 566–572. https://doi.org/10.1016/S0003-3472(05)80423-3

Sah, P., Méndez, J. D., & Bansal, S. (2019). A multi-species repository of social networks. Scientific Data, 6(1). https://doi.org/10.1038/s41597-019-0056-z

Sapolsky, R. M. (2005). The Influence of Social Hierarchy on Primate Health. Science, 308(5722), 648–652. https://doi.org/10.1126/science.1106477

Schakner, Z. A., Petelle, M. B., Tennis, M. J., Van der Leeuw, B. K., Stansell, R. T., & Blumstein, D. T. (2017). Social associations between California sea lions influence the use of a novel foraging ground. Royal Society Open Science, 4(5), 160820. https://doi.org/10.1098/rsos.160820

Schein, M. W., & Fohrman, M. H. (1955). Social dominance relationships in a herd of dairy cattle.

Schino, G. (2007). Grooming and agonistic support: A meta-analysis of primate reciprocal altruism. Behavioral Ecology, 18(1), 115–120. https://doi.org/10.1093/beheco/arl045

Shizuka, D., Chaine, A. S., Anderson, J., Johnson, O., Laursen, I. M., & Lyon, B. E. (2014). Across-year social stability shapes network structure in wintering migrant sparrows. Ecology Letters, 17(8), 998–1007. https://doi.org/10.1111/ele.12304

Takahata, Y. (1991). Diachronic Changes in the Dominance Relations of Adult Female Japanese Monkeys of the Arashiyama B troop (pp. 123–139).

Veà, J. J., Pérez Pérez, A., Baldellou, M., & Alea, V. (1999). Cost-Benefit Analysis of Allogrooming Behaviour in Cercocebus torquatus lunulatus. In Source: Behaviour (Vol. 136, Number 2).

Whitehead, H. (2008). Analyzing Animal Societies. University of Chicago Press. https://doi.org/10.7208/chicago/9780226895246.001.0001

Wickings, E. J., Bossi, T., & Dixson, A. F. (1993). Reproductive success in the mandrill, Mandrillus sphinx: correlations of male dominance and mating success with paternity, as determined by DNA fingerprinting. Journal of Zoology, 231(4), 563–574. https://doi.org/10.1111/j.1469-7998.1993.tb01938.x
